# A structurally defined, sugar-independent IDR-binding site directs O-GlcNAcase specificity and stress regulation

**DOI:** 10.64898/2026.12.27.776996

**Authors:** Jinshan Xie, Chia-Wei Hu, Ziyong Z. Hong, Ao Wang, Yichong Lao, Ilona Christy Unarta, Feixuan Wu, Haiyan Lu, Lingjun Li, Xuhui Huang, Jiaoyang Jiang

## Abstract

O-GlcNAcase (OGA), the sole enzyme responsible for removing O-linked β-*N*-acetylglucosamine (O-GlcNAc) modifications from thousands of proteins, operates in the absence of a consensus recognition motif. Although OGA is essential for normal physiology and implicated in numerous diseases, the mechanisms that confer its functional specificity—particularly those governing selective protein interactions beyond its catalytic domain—remain poorly understood. Whether OGA can be selectively targeted without perturbing global O-GlcNAcylation also remains unresolved. Here, we identify a previously unrecognized, O-GlcNAc-independent interface that enables OGA to engage intrinsically disordered regions (IDRs) and regulate key nuclear functions. Our crystal structure of OGA bound to an IDR-derived peptide reveals a clamp-shaped binding mode within a conformationally adaptable site distal to the O-GlcNAc-binding pocket. This site mediates context-sensitive, IDR-guided recognition, supporting selective protein interactions and deglycosylation both *in vitro* and in cells. Furthermore, we identify the transcription elongation factor TCEA1 (TFIIS) as a major cellular target of OGA and demonstrate that this IDR-binding site governs the assembly of nuclear TCEA1-containing complexes, thereby modulating R-loop-associated genome stability and stress-responsive transcription. Together, these findings define an IDR-mediated mechanism of OGA specificity and stress regulation, and establish a framework for the development of function-selective OGA modulation strategies in biomedicine.

## Introduction

O-linked β-*N*-acetylglucosaminylation (O-GlcNAcylation) is a dynamic intracellular glycosylation that regulates diverse protein functions in response to cellular stress, nutrient availability, and environmental cues^1,2^. In human cells, O-GlcNAcylation and its removal (deglycosylation) on serine and threonine residues are catalyzed by O-GlcNAc transferase (OGT) and O-GlcNAcase (OGA), respectively^1^. Dysregulation of these O-GlcNAc cycling enzymes is closely associated with the development and progression of many diseases, including cancer, neurodegeneration, and cardiovascular disorders^3,4^. Accordingly, small-molecule inhibitors targeting the active sites of OGT and OGA have served as important tools to probe O-GlcNAc biology, and several OGA inhibitors have advanced into clinical trials for Alzheimer’s disease^5–8^. However, active-site inhibition broadly perturbs O-GlcNAcylation across the proteome, often leading to undesirable off-target effects^9^. These limitations highlight the need for context-dependent and selective modulation of O-GlcNAcylation, which in turn requires a deeper understanding of how OGT and OGA achieve functional specificity through protein-protein interactions (PPIs).

Human OGA is a multidomain enzyme consisting of an N-terminal catalytic domain, a central stalk domain, and a C-terminal pseudo–histone acetyltransferase (pHAT) domain (**Fig. 1a**)^10,11^. Upon dimerization, OGA’s catalytic and stalk domains form distinct binding clefts that may mediate PPIs^12,13^. Although several OGA-associated protein complexes have been functionally characterized^11,14–16^, high-resolution structural information is largely limited to O-GlcNAcylated peptide substrates bound within the OGA catalytic domain^12,13^. Consequently, the mechanisms governing OGA partner selection and engagement remain poorly defined. Intrinsically disordered regions (IDRs)—conformationally flexible sequences interspersed between structured domains— have been proposed as key mediators of OGA-protein interactions^17^. Structurally adaptable IDRs with protein-binding capability (pbIDRs) enable transient yet specific PPIs that are essential for dynamic cellular processes such as signaling and stress responses^18–20^, and they have emerged as promising targets for drug development^21,22^. pbIDRs typically engage binding partners through specialized elements, including short linear motifs (SLiMs), low-complexity regions (LCRs), and molecular recognition features (MoRFs), which often undergo disorder-to-order transitions upon binding^20,23^. Elucidating the structural and mechanistic basis of OGA interactions with pbIDRs is therefore critical for developing PPI-targeted modulators that enable function-specific interrogation of OGA.

**Figure 1.**
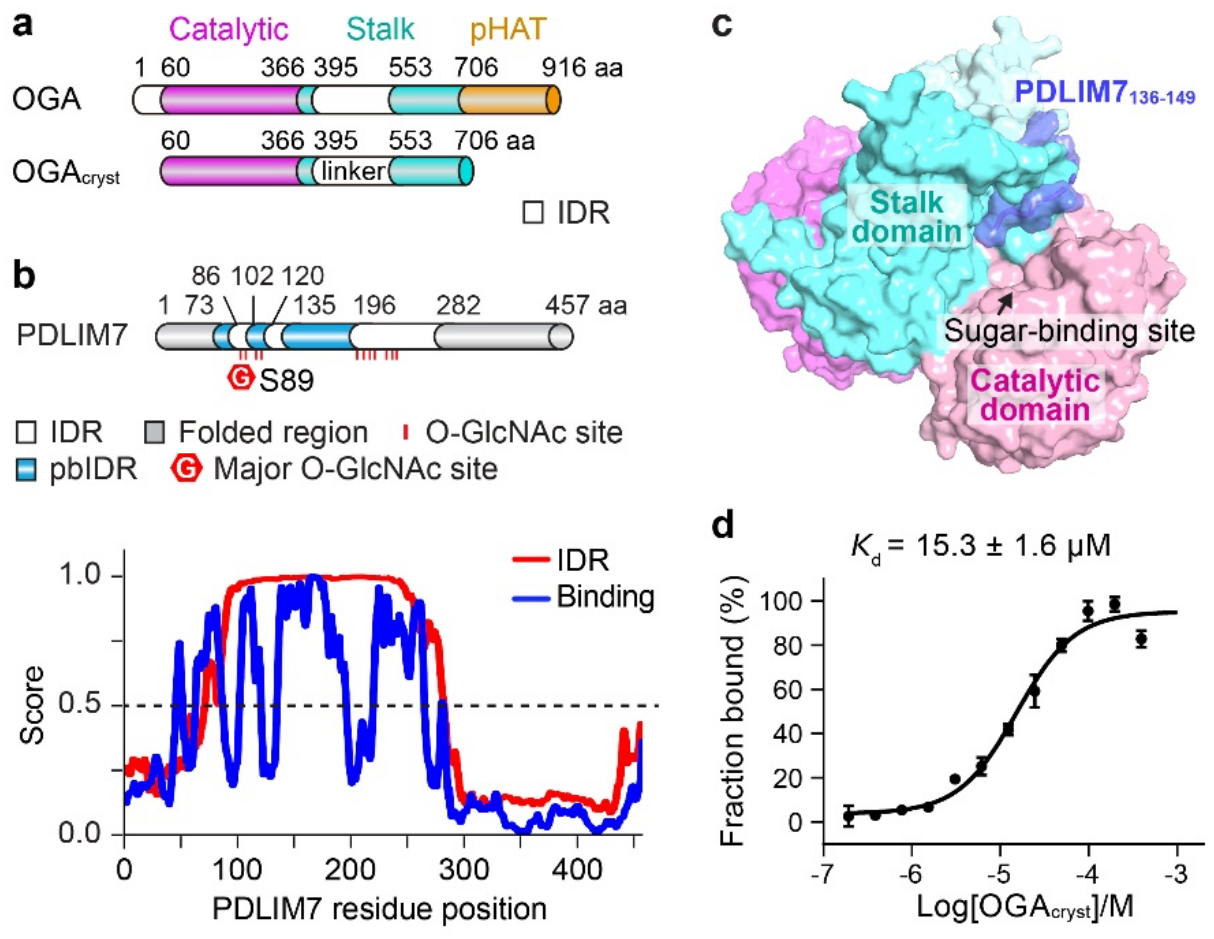
The crystal structure of OGA_cryst_ in complex with PDLIM7_136-149_ reveals an IDR-binding site in the OGA stalk domain. **a**, Schematic representation of the domain organization of human OGA and the OGA_cryst_ construct used for protein crystallization. Distinct domains are color-coded as indicated. pHAT, pseudo–histone acetyltransferase domain; IDR, intrinsically disordered region. **b**, Schematic illustration of the distribution of protein-binding intrinsically disordered regions (pbIDRs) in PDLIM7. Regions with both IDR and protein-binding scores ≥ 0.5 (predicted by AIUPred, ref. 40) are defined as pbIDRs. O-GlcNAc modification sites were obtained from the O-GlcNAc database^77^. **c**, Crystal structure of OGA_cryst_ in complex with PDLIM7_136-149_. **d**, Binding affinity between PDLIM7_136-149_ and OGA_cryst_ measured by microscale thermophoresis (MST). The equilibrium dissociation constant (*K*_d_) is shown as mean ± s.e.m. from three independent experiments.

Transcription elongation factor TCEA1 (also known as TFIIS) is essential for human cell growth and survival^24^, and plays an important role in resolving transcriptional stress by rescuing RNA polymerase II (RNAPII) from backtracking^25–28^. Upon association with RNAPII, TCEA1 stimulates intrinsic RNA cleavage activity of RNAPII, releasing backtracked RNA and restoring transcriptional elongation^29–31^. This process prevents the accumulation of DNA-RNA hybrids (R-loops), a major source of genomic instability^26–28,32,33^. Although less abundant in the nucleus than in the cytosol, OGA has been implicated in several nuclear processes, including multinucleation^34^, DNA damage repair^15^, chromatin binding^35,36^, and transcriptional elongation^35^. However, the molecular basis linking OGA to TCEA1, and more broadly, how OGA PPI architectures confer functional specificity in the nucleus, remain largely unknown.

In this study, leveraging the pathologically relevant OGA-binding protein PDLIM7, whose deglycosylation modulates cancer cell malignancy^37^, we combined X-ray crystallography, molecular dynamics (MD) simulations, quantitative proteomics, biochemical assays, and cell-based analyses to define a previously unrecognized, O-GlcNAc-independent OGA-pbIDR interface, termed the IDR-binding site. This site exhibits hydrophobic selectivity and conformational adaptability toward the PDLIM7 pbIDR and regulates interactions with specific pbIDR-containing proteins both *in vitro* and in cells. Moreover, we identify TCEA1 as a major functional target of this interface. The OGA IDR-binding site governs TCEA1 association with RNAPII and modulates TCEA1-dependent functions in maintaining genome stability and coordinating stress-induced transcription. Collectively, these findings reveal an IDR-guided mechanism that enables selective protein engagement and PPI-specific nuclear functions of OGA, establishing a conceptual framework for context-dependent modulation of OGA activity.

## Results

### Crystal structure of OGA bound to a PDLIM7 pbIDR peptide reveals a ligand-responsive, conformationally adaptive IDR-binding site

IDRs mediate low-affinity yet highly selective protein interactions, enabling rapid cellular responses to environmental cues^18–20^. However, how enzymes such as OGA, a central regulator of nutrient and stress sensing, selectively recognize IDR-containing partners remains poorly understood. To systematically investigate OGA-IDR interactions, we initially employed proteomic peptide phage display (ProP-PD)^38,39^, a platform comprising overlapping peptides derived from IDRs across the human proteome. Using both full-length OGA and a catalytically active crystallization construct (OGA_cryst_)^12,37^ (**Fig. 1a**), we sought to identify consensus OGA-binding sequences or SLiMs. Surprisingly, neither construct yielded high-confidence enriched binders, suggesting that OGA recognition of IDRs may not rely on readily identifiable linear sequence motifs. We therefore shifted to a target-focused strategy centered on PDLIM7 (**Fig. 1b**), a validated OGA substrate whose deglycosylation is dysregulated by a cancer-associated OGA mutation, thereby promoting disease progression^37^. Notably, PDLIM7 contains predicted pbIDRs extending ∼100 residues^40^ from its major O-GlcNAcylation site^37^ (**Fig. 1b**). Within this region, we identified a candidate MoRF (residues 135-142)^41^, raising the possibility of a disorder-to-order transition upon OGA binding.

To determine whether OGA directly engages this predicted pbIDR, we synthesized four unmodified PDLIM7 peptides derived from this region and assessed their interactions with purified full-length OGA and OGA_cryst_ using thermal shift assays^42^ (**Supplementary Fig. 1a and 1b**). Two peptides, PDLIM7_107-120_ (#1) and PDLIM7_136-149_ (#2; with M149 replaced by norleucine (Nle) to prevent oxidation), increased the melting temperatures (T_m_) of both OGA constructs, consistent with stabilizing interactions suitable for structural studies. We subsequently performed co-crystallization and peptide-soaking experiments and determined a 2.36 Å crystal structure of OGA_cryst_ in complex with PDLIM7_136-149_ (LRPLVPDASKQRL-Nle), whereas no complex structure was obtained with PDLIM7_107-120_ (**Fig. 1c** and **Supplementary Table 1**). As a control, we also determined a 2.42 Å peptide-unbound OGA_cryst_ structure that closely resembles the previously reported apo structure^12^ (**Supplementary Fig. 2a** and **Supplementary Table 1**). Unexpectedly, the MoRF-containing PDLIM7_136-149_ peptide binds to a previously uncharacterized site within the OGA stalk domain (**Fig. 1c**), distal from the catalytic pocket, with clear peptide-associated electron density observed in one monomer of the OGA dimer. The equivalent peptide-binding region in the other monomer is occluded by a crystallographic symmetry mate (**Supplementary Fig. 3**). Notably, this additional density is present only in the PDLIM7_136-149_-bound structure and is absent from both the peptide-unbound and previously reported apo structures (**Supplementary Fig. 2b** and **2c**). Because the peptide-bound structure and the previously reported apo OGA_cryst_ structure (PDB 5TKE) exhibit highly similar crystal-packing interactions (**Supplementary Fig. 3**), the additional density is unlikely to arise from crystal contacts or disordered OGA residues. Most peptide residues could be assigned based on their structural features, although L136, A143-K145, and several side chains (arginines, V140, and Q146) remained poorly resolved. To further assess the reliability of peptide modeling, we evaluated local model-to-density agreement using per-residue real-space correlation coefficients (RSCCs)^43^. After excluding terminal and break-flanking residues (R137, D142, and Q146), 13 of 14 residue measurements across the two modeled peptide copies showed good agreement with the electron density (RSCC ≥ 0.80; **Supplementary Table 2**). Microscale thermophoresis (MST)^44^ independently confirmed direct binding between PDLIM7_136-149_ and OGA_cryst_, yielding a dissociation constant (*K*_d_) of 15.3 µM (**Fig. 1d**). Furthermore, PDLIM7_136-149_ peptide disrupted the co-immunoprecipitation (co-IP) of full-length PDLIM7 protein with OGA in cell lysates (**Supplementary Fig. 1c**), supporting the functional importance of this interface. We therefore designate this previously uncharacterized region as an OGA IDR-binding site that may contribute to selective recognition of IDR-containing protein partners.

**Figure 2.**
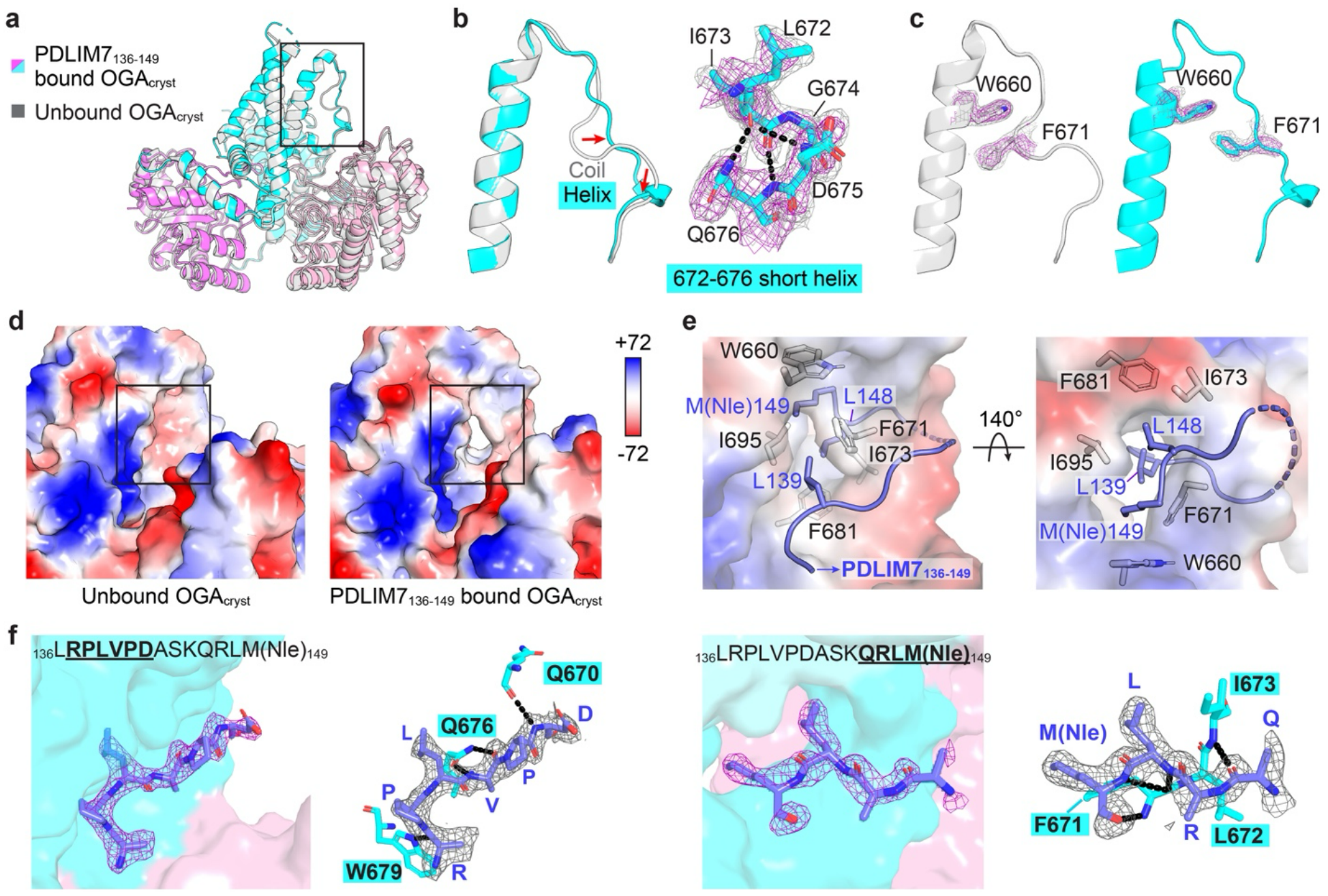
OGA IDR-binding site undergoes local conformational changes upon PDLIM7_136-149_ binding. **a,** Superposition of PDLIM7_136-149_-bound and peptide-unbound OGA_cryst_ structures. PDLIM7_136-149_ is omitted for clarity. The rectangle highlights the IDR-binding site. **b,** Left, enlarged view of the IDR-binding site in the superimposed structures shown in panel **a**. OGA_cryst_ is color-coded as in Fig. 1a. Right, intramolecular hydrogen bonds (black dashed lines) within the newly formed short helix comprising OGA residues 672-676 (sticks). The 2mFo–DFc electron density map (light gray mesh) is contoured at 1.0σ, and the simulated-annealing omit mFo–DFc map (purple mesh) is contoured at 3.0σ. The displayed residues were omitted from the model before simulated annealing to generate the omit map. **c,** Conformations of the flexible loop at the OGA IDR-binding site in peptide-unbound (gray cartoon, left) and PDLIM7_136-149_-bound (cyan cartoon, right) OGA_cryst_ structures. **d,** PDLIM7_136-149_ binding induces opening of the hydrophobic tunnel in the OGA_cryst_ stalk domain. Electrostatic surface potentials were calculated using PyMOL, with red and blue indicating negatively and positively charged regions, respectively. **e,** PDLIM7_136-149_ wraps around the OGA_cryst_ stalk domain and inserts into its hydrophobic tunnel. The side chains of hydrophobic PDLIM7 residues (slate) and their interacting OGA residues (gray) are shown as sticks. **f,** Backbone-mediated interactions between the N-terminal (two left panels) and C-terminal (two right panels) regions of PDLIM7_136-149_ (chain F) and OGA residues. OGA domains are color-coded as in Fig. 1a, and PDLIM7_136-149_ is shown as slate sticks. Hydrogen bonds are indicated by black dashed lines. The 2mFo–DFc electron density map (light gray mesh) is contoured at 1.0σ, and the simulated-annealing omit mFo–DFc map (purple mesh) is contoured at 3.0σ. The displayed residues were omitted from the model before simulated annealing to generate the omit map. The corresponding electron density for PDLIM7_136-149_ in the second OGA_cryst_ dimer (chain E) is shown in **Supplementary Fig. 5**.

IDR recognition is frequently accompanied by conformational remodeling of the binding partner. Superposition of the PDLIM7_136–149_-bound and peptide-unbound OGA_cryst_ structures revealed pronounced local rearrangements within the stalk domain, involving helix α16 and an adjacent flexible loop (residues 667–676), with a local Cα RMSD of 3.2 Å (**Fig. 2a-c**). The conformations of the resolved loops in both structures were well supported by electron density (mean RSCC ≥ 0.80; **Supplementary Tables 3 and 4**). In contrast, the corresponding loops in the other monomers were disordered and could not be modeled because of occlusion by crystallographic symmetry mates (**Supplementary Fig. 3**). Notably, OGA residues 672-676 adopt a short, hydrogen-bond-stabilized helical turn in the peptide-bound structure, whereas this segment adopts a coil conformation in both the peptide-unbound and previously reported apo structures (**Fig. 2b** and **Supplementary Fig. 4**). This conformational rearrangement is accompanied by an ∼4 Å displacement of F671 and substantial side-chain reorientation (**Fig. 2c** and **Supplementary Fig. 4**), collectively exposing a cryptic hydrophobic tunnel that is absent from the peptide-unbound structure (**Fig. 2d**). PDLIM7_136–149_ adopts a clamp-shaped conformation that wraps around this newly exposed tunnel, with the hydrophobic side chains of PDLIM7 residues L139, L148, and M(Nle)149 inserting into the cavity. These residues establish extensive hydrophobic contacts with OGA residues W660, F671, I673, F681, and I695 (**Fig. 2e**). Together, these anchoring interactions form a molecular clamp that stabilizes the peptide-OGA interface. In parallel, the peptide backbone establishes a network of hydrogen bonds and bidentate interactions involving OGA residues Q676 and W679, as well as the backbone atoms of Q670, F671, and I673 (**Fig. 2f** and **Supplementary Fig. 5**). These backbone-mediated contacts may enable OGA to accommodate diverse IDR sequences while maintaining selective recognition through complementary hydrophobic interactions. Collectively, these findings reveal a previously unrecognized, conformationally adaptive IDR-binding site within the OGA stalk domain. Peptide engagement is associated with local structural remodeling that exposes a cryptic hydrophobic tunnel, enabling a binding mode that integrates hydrophobic anchoring with backbone-mediated interactions. This architecture provides a structural basis for selective recognition of flexible IDR-containing partners and suggests a broader mechanism by which enzymes may exploit conformational plasticity to reconcile binding selectivity with sequence diversity, a fundamental challenge in protein-IDR recognition.

### The OGA IDR-binding site mediates selective, sugar-independent recognition of protein substrates *in vitro*

To determine whether the OGA IDR-binding site contributes to substrate selectivity, we evaluated how mutations in this site affect the deglycosylation activity of full-length OGA toward distinct O-GlcNAcylated protein substrates *in vitro*. Three substrates—PDLIM7 (ref. 37), CAMK4 (ref. 45), and sTAB1 (a truncated, more stable TAB1 construct encompassing its globular domain and major O-GlcNAcylation site, ref. 46)—were selected based on their biomedical relevance, robust recombinant protein expression and purification, and distinct pbIDR features. In PDLIM7 and sTAB1, the major O-GlcNAcylation sites reside within or adjacent to the pbIDR, whereas the primary modification site in CAMK4 is embedded within a folded domain (**Fig. 1b** and **Supplementary Fig. 6a**). To ensure reliable assessment of protein deglycosylation, we included thiamet-G (an OGA active-site inhibitor)^47^, and S652F, an OGA mutant reported to enhance PDLIM7 deglycosylation^37^, as reaction controls (**Fig. 3a**). Notably, single-point mutations W660A and F671A in the IDR-binding site markedly impaired deglycosylation of both PDLIM7 and sTAB1, whereas mutations I673A and Q676A selectively affected sTAB1 (**Fig. 3a** and **3b**). In contrast, deglycosylation of CAMK4 was largely insensitive to all tested OGA variants (**Fig. 3c**). These substrate-dependent effects suggest that the OGA IDR-binding site contributes to selective protein deglycosylation, with its functional importance varying according to the structural context of individual substrates.

**Figure 3.**
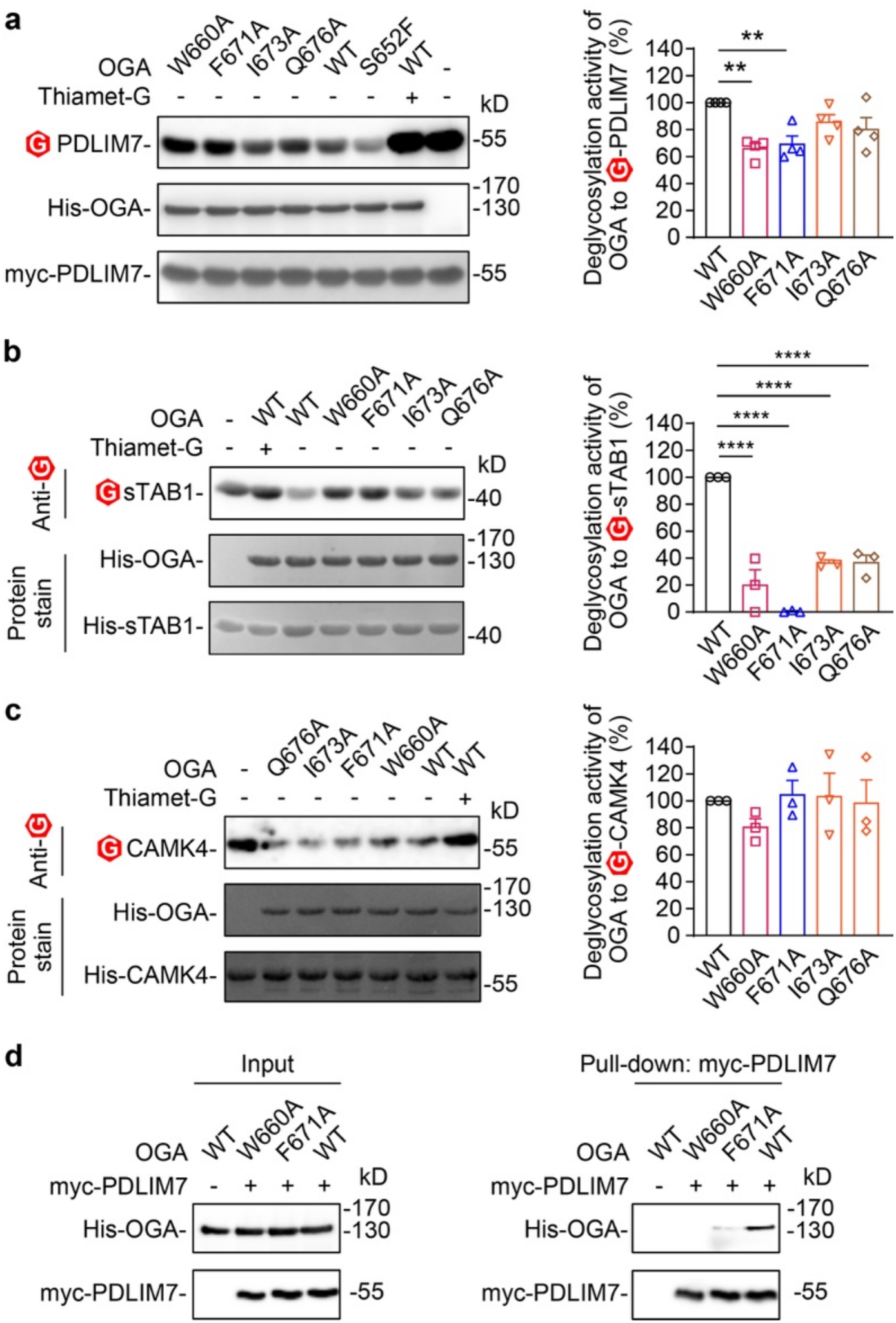
The IDR-binding site selectively regulates OGA deglycosylation activity and protein binding *in vitro*. **a**-**c**, Left, Western blot analysis of O-GlcNAcylation levels of myc-PDLIM7 (**a**), His-sTAB1 (**b**), and His-CAMK4 (**c**) following *in vitro* OGA deglycosylation assays. O-GlcNAc was detected using anti-O-GlcNAc antibody CTD110.6. Total OGA and substrate protein levels in (**b**) and (**c**) were assessed by protein staining. Right, quantification of deglycosylation activity of OGA WT and mutants toward each substrate. Data are presented as mean ± s.e.m. from three independent experiments. **d**, Western blot analysis of myc-PDLIM7-bound His-OGA WT or mutants in myc pull-down assays *in vitro*. The experiment was performed in duplicate with similar results. The red hexagon labeled “G” denotes O-GlcNAcylation. *p* < 0.01 (**), *p* < 0.001 (****); *P*-values were determined by one-way ANOVA followed by Tukey’s test.

We next investigated whether impaired protein deglycosylation resulted from alterations in OGA intrinsic catalytic activity, defective protein-substrate recognition, or both. Using a well-established chromogenic assay with the small-molecule pseudosubstrate pNP-GlcNAc^48,49^ (**Supplementary Fig. 6b**), we evaluated the catalytic properties of wild-type (WT) OGA and its IDR-binding-site mutants. Size-exclusion chromatography (SEC) showed comparable elution profiles for purified full-length WT OGA and the mutants, consistent with preserved overall structural integrity and dimerization (**Supplementary Fig. 6c**). Most mutants, including W660A, exhibited apparent sugar-binding affinities (as reflected by *K*_m_) comparable to WT OGA, with modest reductions in catalytic efficiency (*k*_cat_/*K*_m_). In contrast, F671A displayed an approximately twofold increase in *K*_m_ and a 54% reduction in *k*_cat_/*K*_m_, indicating that this substitution also compromises intrinsic catalytic activity. To determine whether substrate recognition through the OGA IDR-binding site depends on substrate O-GlcNAcylation, we performed *in vitro* pull-down assays using non-O-GlcNAcylated myc-PDLIM7. Despite the absence of O-GlcNAc modification, His-tagged WT OGA bound robustly to PDLIM7, whereas W660A and F671A exhibited markedly reduced binding (**Fig. 3d**). These findings suggest that impaired PDLIM7 deglycosylation by W660A and F671A may arise from defects in both intrinsic catalytic activity and protein-substrate recognition, with their relative contributions potentially differing between mutants. Although further investigation is needed to disentangle these contributions, our results establish that the OGA IDR-binding site facilitates protein-substrate recognition independently of substrate O-GlcNAcylation. Together, these findings identify the OGA IDR-binding site as an important determinant of substrate-selective deglycosylation and highlight how interactions beyond the catalytic pocket provide an additional layer of specificity in OGA-mediated protein recognition.

### Molecular dynamics simulations support a multilayered regulatory mechanism mediated by the OGA IDR-binding site

To elucidate the molecular basis of protein engagement at the OGA IDR-binding site, we performed molecular dynamics (MD) simulations of OGA_cryst_ W660A and F671A mutants in complex with PDLIM7_136-149_. Binding affinities of the modeled complexes were estimated using the molecular mechanics Poisson–Boltzmann surface area (MM/PBSA) method^50^. Compared with WT OGA_cryst_, both mutants exhibited less negative binding free energies (**Fig. 4a**), indicating reduced affinities for PDLIM7_136-149_. Consistently, residue fluctuation analysis revealed increased conformational flexibility in the central and C-terminal regions of PDLIM7_136-149_ when bound to either OGA mutant (**Supplementary Fig. 6d**). Structural models of the mutant complexes (**Fig. 4b** and **4c**) further demonstrated disruption of key hydrophobic interactions, including loss of contacts between OGA W660A and PDLIM7 M(Nle)149, and between OGA F671A and PDLIM7 L139. To experimentally validate these predictions, we measured the binding of PDLIM7_136-149_ to purified OGA_cryst_ W660A and F671A mutants using MST (**Supplementary Fig. 6e**). Both mutants exhibited estimated *K*_d_ more than tenfold higher than that of WT OGA_cryst_ (**Fig. 1d**), consistent with substantially weakened peptide binding. These findings highlight the critical role of the IDR-binding site in stabilizing OGA-protein interactions.

**Figure 4.**
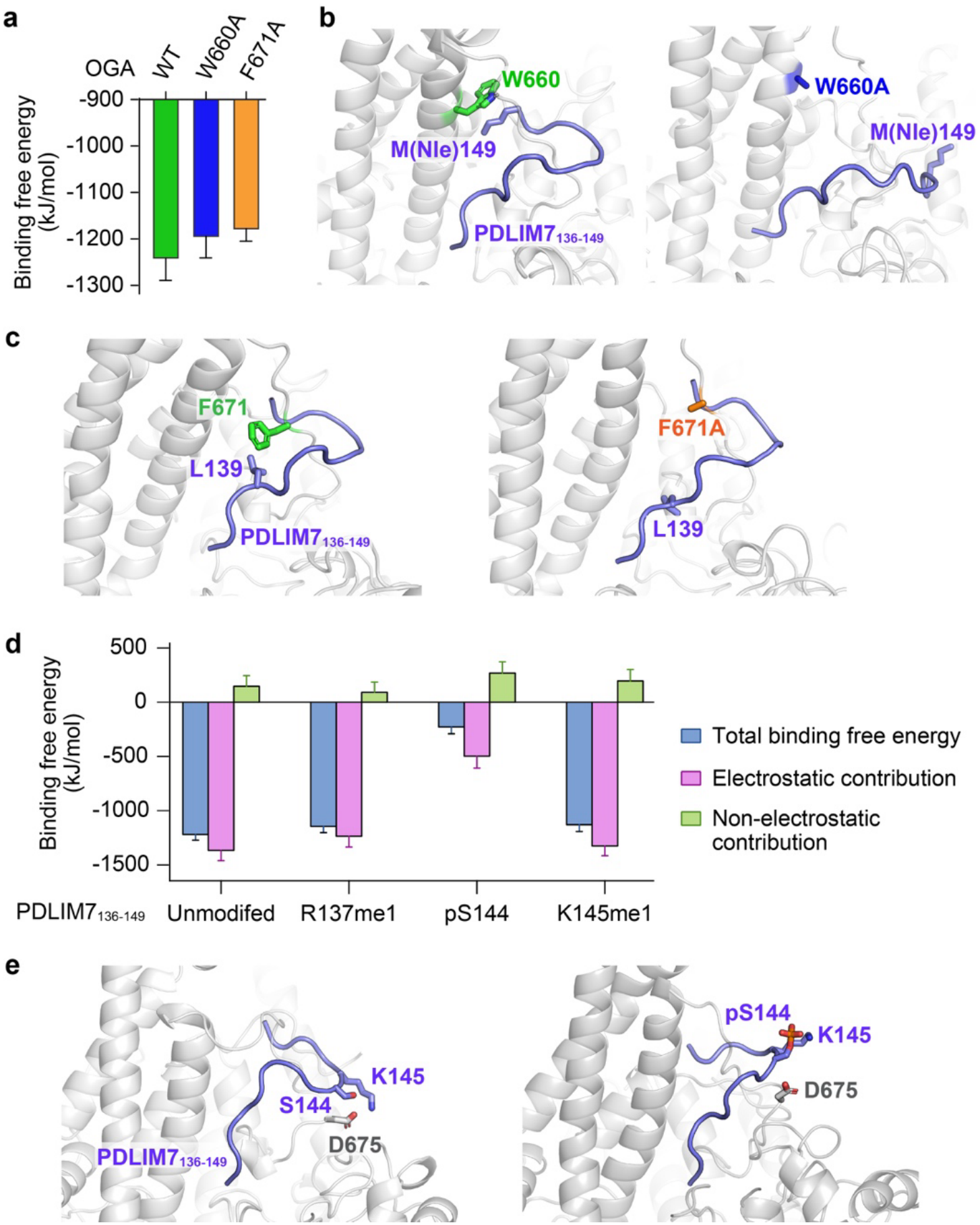
The IDR-binding site modulates OGA-PDLIM7 interactions through hydrophobic contacts and PTMs. **a,** Predicted binding free energies of PDLIM7_136–149_ in complex with WT OGA_cryst_ and IDR-binding site mutants. Binding free energies were calculated using the MM/PBSA method based on structures obtained from MD simulations. Data are presented as mean ± s.d. **b,c,** Representative structural models of PDLIM7_136–149_ in complex with WT OGA_cryst_ (left) and the IDR-binding site mutants W660A (**b**) and F671A (**c**) (right). **d,** Predicted binding free energies of WT OGA_cryst_ in complex with PTM-modified PDLIM7_136–149_. Binding free energies were calculated as in panel **a**, and decomposed into electrostatic and non-electrostatic contributions (van der Waals, polar solvation, and solvent-accessible surface area (SASA)). Data are presented as mean ± s.d. **e**, Representative structural models of WT OGA_cryst_ in complex with unmodified (left) and S144-phosphorylated (right) PDLIM7_136–149_.

Interestingly, several hydrophobic residues within the OGA IDR-binding site (e.g., W660, F671, F681, and I695) are evolutionarily conserved across eukaryotes but not in prokaryotes (**Supplementary Fig. 7a**), suggesting a potentially specialized role in eukaryotic PPIs. Given that pbIDRs frequently exploit post-translational modifications (PTMs) to diversify binding modes and regulatory outcomes, we next examined the effects of reported PTMs within PDLIM7_136-149_ (ref. 51)—including R137me1 (mono-methylation at R137), pS144 (phosphorylation at S144), and K145me1 (mono-methylation at K145)—on OGA_cryst_ binding. MD simulations revealed that pS144 substantially weakened the interaction between PDLIM7_136-149_ and OGA_cryst_, primarily due to reduced electrostatic complementarity, whereas R137me1 and K145me1 had minimal impact on the binding free energies obtained from MM/PBSA method (**Fig. 4d**). The disruptive effect of pS144 is likely attributable to the formation of an intramolecular salt bridge between pS144 and K145 within PDLIM7, which interferes with polar contacts and hydrogen bonding involving OGA D675 and PDLIM7 S144/K145 (**Fig. 4e**). To experimentally assess this prediction, we performed *in vitro* peptide competition assays using purified full-length OGA and non-O-GlcNAcylated PDLIM7 proteins. The unmodified PDLIM7_136-149_ peptide significantly competed with full-length PDLIM7 for OGA binding, whereas the corresponding S144-phosphorylated peptide (pPDLIM7_136-149_) showed no significant competition (**Supplementary Fig. 7b** and **7c**). These findings support the prediction that S144 phosphorylation weakens the interaction between PDLIM7 and the OGA IDR-binding site. Collectively, these results demonstrate that the OGA IDR-binding site integrates hydrophobic interactions with PTM-sensitive modulation to fine-tune protein engagement, supporting a multilayered regulatory mechanism governing dynamic OGA-protein interactions.

### The OGA IDR-binding site links OGA to genome integrity maintenance

To assess the global impact of the OGA IDR-binding site on cellular function, we employed doxycycline (dox)-inducible Flp-In T-REx 293 cell lines expressing a single copy of Flag-tagged OGA WT or IDR-binding-site mutants from the same genomic locus, combined with simultaneous knockdown of endogenous OGA (T-REx 293 OGA WT/W660A/F671A)^52^. This cell system enables comparable expression of WT and mutant Flag-OGA proteins in an identical genomic context (**Fig. 5a**), making it well suited for quantitative proteomics. We first evaluated changes in the O-GlcNAcome and whole-cell proteome following 24 h of dox-induced Flag-OGA expression (**Fig. 5b**). O-GlcNAcylated peptides were enriched from trypsin-digested lysates using commercially available multi-O-GlcNAc antibody-conjugated resins^53^. Due to enhanced global deglycosylation upon Flag-OGA induction and variability in enrichment efficiency using different methods, previously reported major O-GlcNAc sites on PDLIM7, TAB1, and CAMK4 were not detected. Nevertheless, a total of 310 O-GlcNAcylated peptides were identified across all samples. Among these, 43 O-GlcNAcylated proteins—harboring 61 high-confidence and 19 medium-confidence O-GlcNAc sites—were significantly altered in cells expressing OGA W660A or F671A (**Supplementary Fig. 8a**). Our whole-cell proteome analysis quantified 4,356 protein groups, of which 278 showed altered abundance in OGA mutant cells, predominantly downregulated (**Supplementary Fig. 8b**). Gene ontology (GO) enrichment analysis linked these dysregulated proteins to protein complex assembly/disassembly, RNA processing, and gene expression, implicating the OGA IDR-binding site in modulating PPIs and nuclear functions (**Fig. 5c**). Motivated by these findings, we next analyzed the proteome and OGA interactome in the nucleus (**Fig. 5d**). To preserve weak or transient interactions, including nucleic acid-mediated associations, formaldehyde crosslinking was performed prior to Flag-OGA affinity purification from nuclear extracts (**Fig. 5d**). This approach identified 43 OGA-associated proteins whose interactions were altered by IDR-binding-site mutations, with most showing reduced association in W660A-expressing cells (**Fig. 5e**). In parallel, nuclear proteomics revealed that 35 of 2,348 quantified protein groups were significantly dysregulated in OGA mutant cells (**Supplementary Fig. 8c**). Notably, neither OGA mutation affected OGT abundance or its association with OGA, indicating that the observed perturbations arise specifically from disruption of the OGA IDR-binding site (**Fig. 5e**, **Supplementary Fig. 8b** and **8c**).

**Figure 5.**
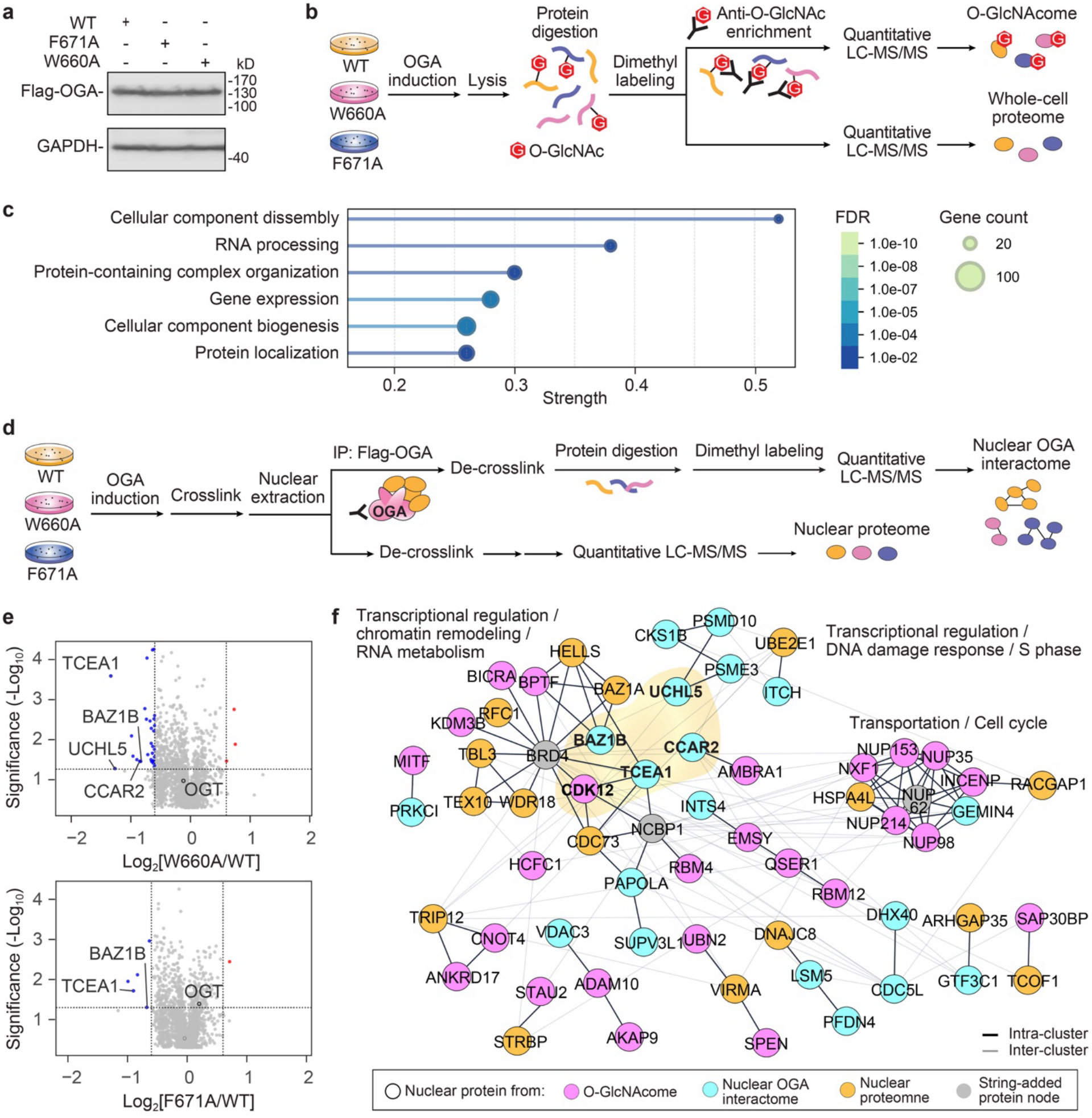
Quantitative proteomic analyses link the OGA IDR-binding site to the regulation of genome stability. **a,** Western blot analysis of doxycycline (dox)-induced expression of Flag-tagged wild-type (WT) OGA and IDR-binding site mutants in T-REx 293 cells following 24 h of dox treatment. **b,** Workflow for quantitative O-GlcNAcome and whole-cell proteome analyses. **c,** Gene Ontology (GO) analysis of proteins dysregulated by the OGA W660A and F671A mutations, as identified from the O-GlcNAcome and whole-cell proteome datasets. **d,** Workflow for nuclear OGA interactome and nuclear proteome analyses. **e,** Volcano plots showing changes in the nuclear interactome for OGA W660A and F671A, as determined using the workflow illustrated in **d**. Downregulated and upregulated proteins are shown in blue and red, respectively. The most significantly dysregulated proteins are labeled with their gene names. **f**, Major protein association network of nuclear proteins dysregulated by the OGA W660A and F671A mutants, integrating data from the O-GlcNAcome, nuclear OGA interactome, and nuclear proteome analyses. Three additional proteins (gray nodes) with strong associations to proteins in the identified network were incorporated using the STRING algorithm to improve network connectivity and clustering. The light-yellow background highlights the most strongly dysregulated OGA-associated proteins.

To define the nuclear functions linked to the OGA IDR-binding site, we constructed an integrated protein association network incorporating dysregulated nuclear proteins from the O-GlcNAcome, nuclear proteome, and OGA interactome. This analysis uncovered a prominent subnetwork enriched in transcriptional regulation, chromatin remodeling, and DNA damage response pathways (**Fig. 5f**). Strikingly, this functional module included several of the most dysregulated OGA-interacting proteins with established roles in genome stability, such as cell cycle and apoptosis regulator protein 2 (CCAR2)^54^, ubiquitin carboxyl-terminal hydrolase isozyme L5 (UCHL5)^55^, tyrosine protein kinase (BAZ1B)^56^, transcription elongation factor A protein 1 (TCEA1)^26–28^, and cyclin-dependent kinase 12 (CDK12)^57^ (**Fig. 5f**, highlighted in yellow background). All of these proteins are predicted to contain pbIDRs of varying lengths^40^, supporting their preferential engagement with the OGA IDR-binding site (CDK12 shown as an example in **Supplementary Fig**. **6a**). Consistent with the OGA interactome data, co-IP experiments in mammalian cells co-expressing Flag-OGA and individual tagged interaction partners (myc-CCAR2, UCHL5-HA, or V5-BAZ1B) confirmed disruption of OGA-protein complexes by IDR-binding-site mutations (**Fig. 6a-c**). In the absence of crosslinking, the W660A mutation, but not F671A, consistently and robustly impaired these interactions (**Fig. 6a-c**). A similar pattern was observed for TCEA1, the most dysregulated interactor identified in the OGA interactome, further establishing W660 as a critical determinant of selective OGA PPIs (**Fig. 6d**). We next examined the effect of W660A on CDK12, for which O-GlcNAcylation at S593 was significantly reduced in the O-GlcNAcome (**Fig. 6e**). Although O-GlcNAcylation can influence protein stability^58^, W660A did not affect CDK12 degradation in T-REx OGA cells treated with the proteasome inhibitor MG132 (**Supplementary Fig. 9a**). In contrast, co-IP of endogenous CDK12 from nuclear extracts revealed enhanced association with OGA W660A relative to WT (**Fig. 6f** and **6g**), suggesting a prolonged interaction between CDK12 and W660A that promotes sustained CDK12 deglycosylation. Collectively, these findings highlight the OGA IDR-binding site as a dynamic regulatory interface that may coordinate the recruitment and release of distinct nuclear interaction partners in a context-dependent manner, thereby influencing nuclear signaling networks and genome integrity.

**Figure 6.**
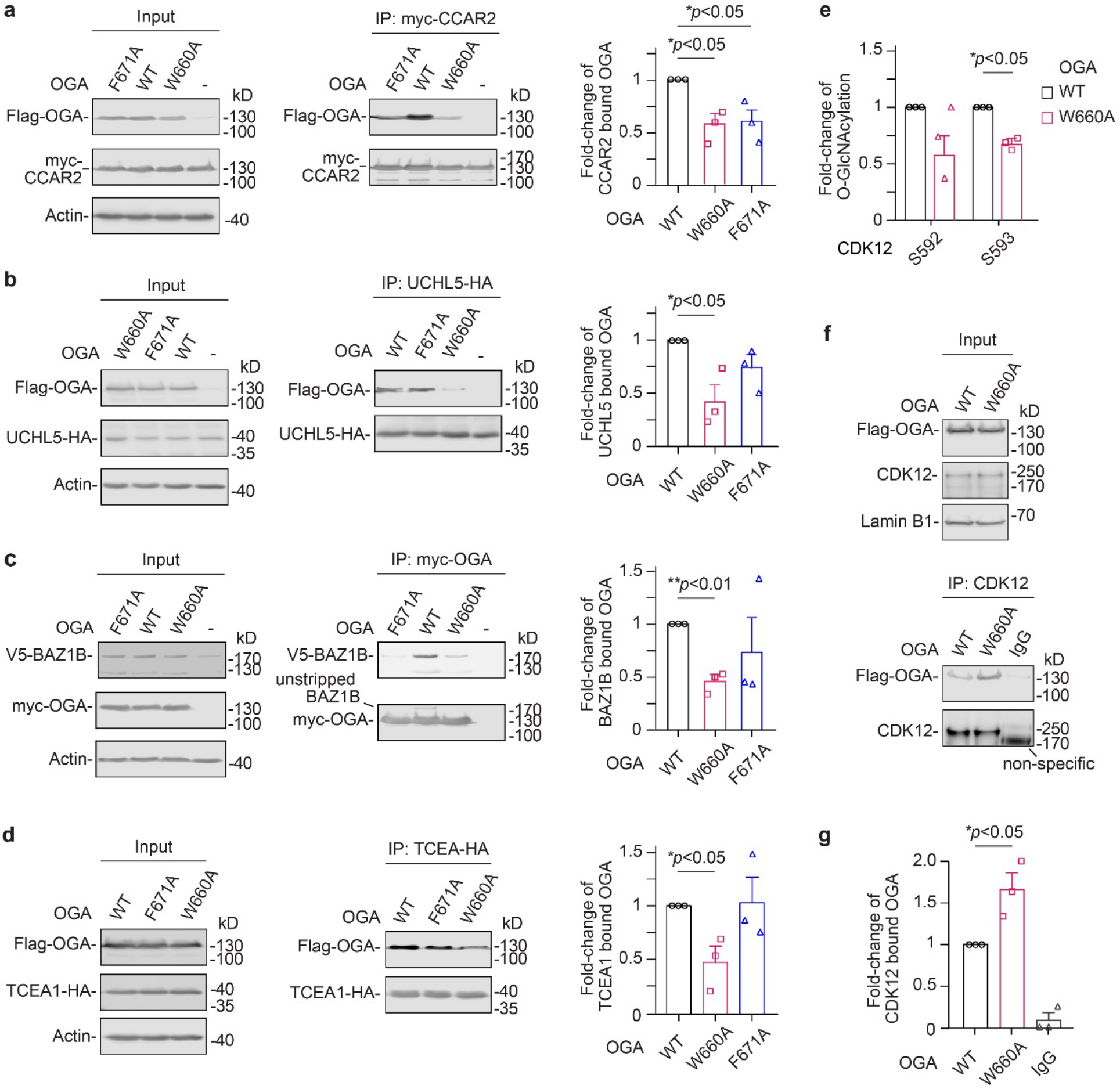
The IDR-binding site governs nuclear OGA complexes involved in genome stability maintenance. **a**-**c**, Western blot analysis of OGA WT/mutant complexes with epitope-tagged CCAR2 (**a**), UCHL5 (**b**), and BAZ1B (**c**), purified from HEK293T cells by immunoprecipitation (IP). Flag-tagged (**a**, **b**) or myc-tagged (**c**) OGA WT/mutants and their respective binding partners were transiently expressed for 48 h. Quantification of the partner-bound OGA in the immunoprecipitated complexes is shown on the right. Data are presented as mean ± s.e.m. from three independent experiments. **d**, Western blot analysis of the immunoprecipitated TCEA1 complex from T-REx 293 cells expressing WT or mutant OGA. TCEA1-HA was transiently expressed for 24 h, followed by 24 h induction of Flag-OGA WT/mutant expression. Quantification of TCEA1-bound OGA is shown on the right. Data are presented as mean ± s.e.m. from three independent experiments. **e**, Relative O-GlcNAcylation levels at major CDK12 modification sites identified in the O-GlcNAcome using the workflow in Fig. 5b. Data are presented as mean ± s.d. from three independent experiments. **f**, Western blot analysis of immunoprecipitated endogenous CDK12 complexes from nuclear extracts of T-REx 293 cells after 55 h of induced expression of Flag-OGA WT or W660A mutant. **g**, Quantification of CDK12-bound OGA from panel **f**. Data are presented as mean ± s.e.m. from three independent experiments. *p* < 0.05 (*), *p* < 0.01 (**). *P*-values were calculated by one-tailed paired Student’s *t*-test (**a**-**c**, **e**) or one-way ANOVA followed by Tukey’s test (**d**, **g**).

### The OGA IDR-binding site modulates the TCEA1-RNAPII complex and TCEA1-dependent functions in genome stability and stress responses

To elucidate the functional role of the OGA IDR-binding site, we focused on TCEA1, the most strongly affected protein in the OGA interactome and a highly connected node within the dysregulated network of top OGA-associated candidates (**Fig. 5f**, highlighted in yellow background). TCEA1 is an essential transcription elongation factor required for productive RNAPII transcription^25,29^, and its deficiency results in embryonic lethality^24^. Notably, the predicted pbIDRs of TCEA1 partially overlap with its central domain II, a PPI region critical for RNAPII binding and TCEA1 function^30,59^ (**Fig. 7a**). To determine whether the OGA IDR-binding site regulates the TCEA1-RNAPII interaction, we analyzed endogenous RNAPII complexes immunoprecipitated from nuclear extracts of T-REx 293 OGA WT and W660A cells co-expressing TCEA1-HA. Strikingly, the W660A mutation markedly reduced RNAPII association with both TCEA1 and OGA (**Fig. 7b-d**). Consistently, in NCI-H1299 lung cancer cells with high endogenous TCEA1 expression^60^, immunofluorescence analysis of dox-inducible cells expressing Flag-OGA WT or W660A, together with endogenous OGA knockdown (H1299 OGA WT/W660A) (**Fig. 7e**), revealed diminished nuclear co-localization of OGA and endogenous TCEA1 in W660A cells (**Supplementary Fig. 9b** and **9c**). Although Flag-OGA WT and W660A showed comparable nuclear localization, WT OGA cells exhibited increased nuclear TCEA1 distribution (**Supplementary Fig. 9d** and **9e**). Together, these results suggest that the OGA IDR-binding site serves as a cargo-guiding interface that promotes TCEA1 recruitment to RNAPII, thereby facilitating PPI-dependent nuclear functions (**Supplementary Fig. 9f**).

**Figure 7.**
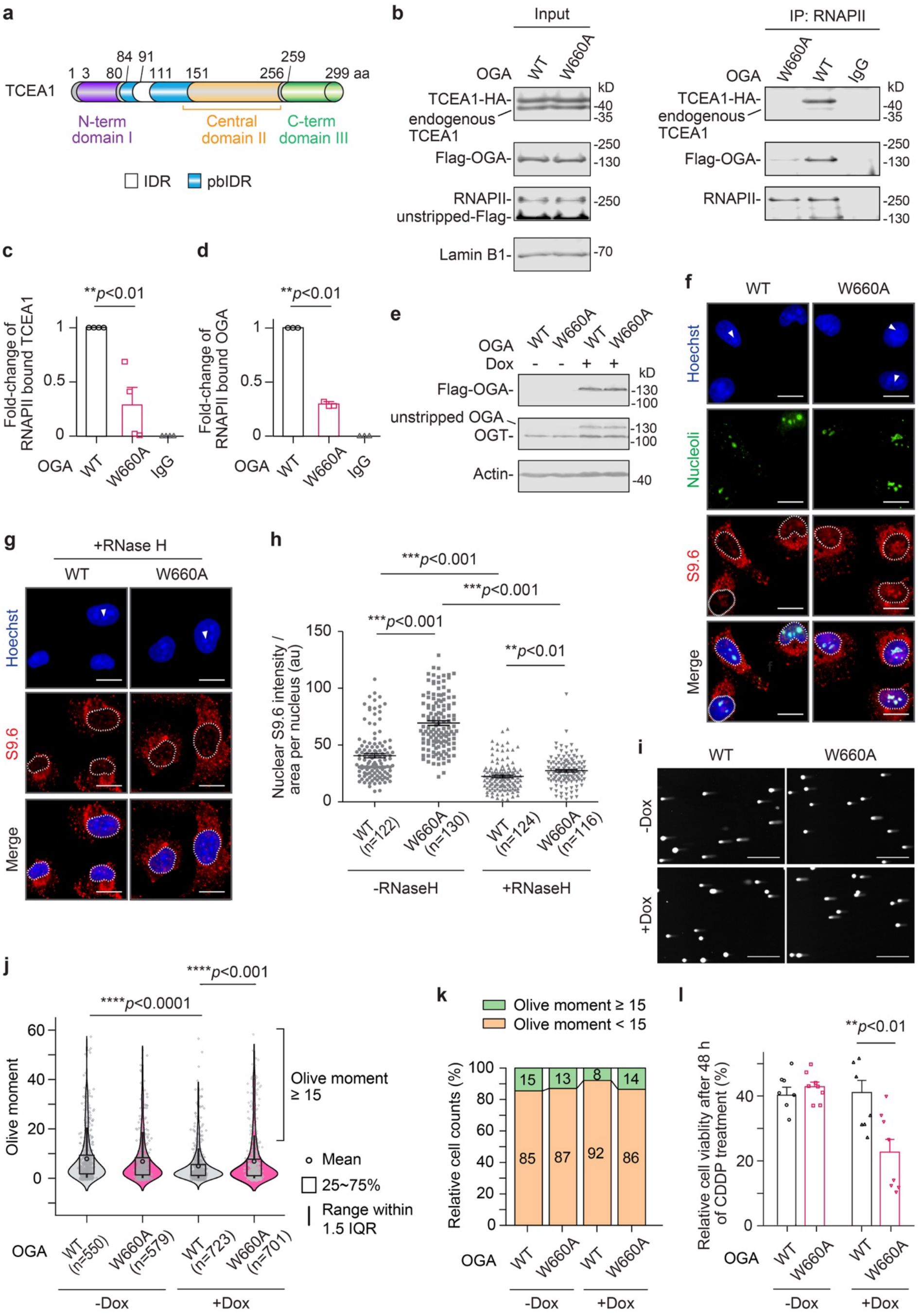
The association between TCEA1 and the OGA IDR-binding site modulates genome stability in cells. **a**, TCEA1 domain map with predicted pbIDRs (AIUPred, ref. 40). **b**, Western blot analysis of immunoprecipitated endogenous RNAPII complexes from nuclear extracts of T-REx 293 OGA WT/W660A cells. TCEA1-HA was transiently expressed for 24 h, followed by 26 h of induced expression of Flag-OGA WT or W660A. A different PAGE system was used here (see Methods), resulting in a slight shift in the apparent molecular weight of TCEA1 compared with Fig. 6d. **c**,**d**, Quantification of RNAPII-bound TCEA1 (**c**) and OGA (**d**) from panel **b**. Data are presented as mean ± s.e.m.; n = 4 (**c**) or n = 3 (**d**). **e**, Western blot analysis of H1299 cells expressing Flag-OGA WT or mutant after 48 h of doxycycline induction. Similar results were obtained from three independent experiments. **f**,**g**, Representative immunofluorescence images of H1299 OGA WT/W660A cells after 72 h of doxycycline-induced expression of Flag-OGA WT or W660A, stained for nucleoli (green), S9.6 (red), and nuclei (blue), with or without RNase H treatment. White arrows indicate representative nucleoli; dashed lines indicate nuclear regions used for quantification. Scale bars, 15 μm. **h**, Scatter plot showing quantified nuclear S9.6 signals from panel **f** and **g** (three experiments; mean ± s.e.m.). **i**, Representative comet assay images from H1299 OGA WT/W660A cells after 72 h of induced Flag-OGA WT or W660A expression. Scale bars, 50 μm. **j**, Quantification of DNA damage from panel **i** (two experiments). The Olive moment is defined as the product of tail DNA (%) and the distance between the intensity-weighted centroids of the comet head and tail. **k**, Percentage of cells with high (Olive moment ≥ 15) or low (Olive moment < 15) DNA damage based on panel **j**. **l**, Relative viability of H1299 OGA WT/W660A cells treated with 7.5 μM cisplatin (CDDP) for 48 h. Flag-OGA WT or W660A expression was induced for 60 h prior to treatment (mean ± s.e.m. from two experiments (n = 7-8)). *p* < 0.01 (**), *p* < 0.001 (***), *p* < 0.0001 (****). *P*-values were calculated using one-way ANOVA followed by Tukey’s test.

TCEA1 enhances RNAPII-mediated transcript cleavage, rescuing RNAPII pausing and backtracking to sustain efficient transcription elongation^29,30^. Loss of TCEA1 activity leads to aberrant accumulation of DNA-RNA hybrids (R-loops)^26–28^, which impede DNA transcription and replication, exacerbate transcriptional stress, and induce DNA damage that compromises genome integrity^32,33^ (**Supplementary Fig. 9g**). To test whether disruption of the OGA-regulated TCEA1-RNAPII complex affects genome stability, we measured R-loop levels in H1299 OGA WT and W660A cells using immunofluorescence staining with the S9.6 antibody^61^ (**Fig. 7f**). Robust R-loop detection was confirmed by S9.6 co-localization with nucleoli, which are enriched in R-loops^62^, and by RNase H pretreatment, which digested R-loops and eliminated the S9.6 signal^63^ (**Fig. 7f** and **7g**). Quantification of nuclear S9.6 intensity revealed significantly higher R-loop accumulation in OGA W660A cells relative to WT, despite similar OGA expression levels (**Fig. 7h** and **Supplementary Fig. 9h**). We next assessed DNA damage using alkaline comet assays, which sensitively detect single- and double-strand DNA breaks as comet tails^64^ (**Fig. 7i**). Consistent with elevated R-loop levels, OGA W660A cells exhibited substantially greater DNA damage than WT cells (**Fig. 7i** and **7j**), with a larger fraction of W660A cells displaying a higher degree of DNA lesions (Olive moment ≥ 15) (**Fig. 7k**). Because elevated R-loops sensitize cells to genotoxic stress^65,66^, we further evaluated cellular responses to cisplatin (CDDP), a DNA-crosslinking agent^67^. In cell viability assays, H1299 OGA W660A cells showed significantly increased sensitivity to CDDP compared with WT cells (**Fig. 7l**). Collectively, these findings demonstrate that the OGA IDR-binding site supports TCEA1-dependent maintenance of genome stability, likely by promoting assembly of the OGA-TCEA1-RNAPII complex.

Although TCEA1 is dispensable for basal RNAPII transcription, its regulation of RNAPII transcript cleavage is critical for rapid transcriptional responses to stress^25^. To investigate the role of OGA-TCEA1 interactions in stress-induced transcription, we measured heat shock (HS)-responsive gene expression, including *hsp70*, *hsp90*, and *hsp105*, in T-REx 293 OGA WT and W660A cells using quantitative real-time PCR (qPCR). Compared with WT, HS-treated OGA W660A cells showed markedly reduced transcription of *hsp70* and *hsp90*, along with a modest but significant decrease in *hsp105* expression (**Fig. 8a**). Consistently, prolonged HS treatment increased HSP90 protein levels in WT but not W660A cells, whereas TCEA1 protein levels remained unchanged across all HS-treated conditions (**Fig. 8b** and **8c**). Similarly, treatment with dimethyloxalylglycine (DMOG)^68^, a hypoxia-mimicking agent, enhanced expression of the hypoxia-responsive protein VEGF^69^ in OGA WT cells compared with W660A cells (**Supplementary Fig. 10a**). Under both stress conditions, immunofluorescence analyses revealed reduced nuclear co-localization of endogenous TCEA1 with Flag-OGA in H1299 OGA W660A cells (**Fig. 8d** and **8e**, **Supplementary Fig. 10b-e**), accompanied by decreased nuclear TCEA1 distribution (**Fig. 8f**, **Supplementary Fig. 10f**). Additionally, W660A reduced nuclear OGA occupancy under HS, whereas effects under hypoxia were less pronounced, likely reflecting the weaker stress stimulus induced by DMOG (**Supplementary Fig. 10g** and **10h**). Taken together, these findings support a model in which the OGA IDR-binding site promotes OGA association with TCEA1, thereby regulating the TCEA1-RNAPII axis and enabling TCEA1-dependent control of genome stability and stress-responsive transcription. More broadly, this mechanism illustrates how OGA selectively engages PPIs through its IDR-binding site to execute critical nuclear functions (**Fig. 8g**).

**Figure 8.**
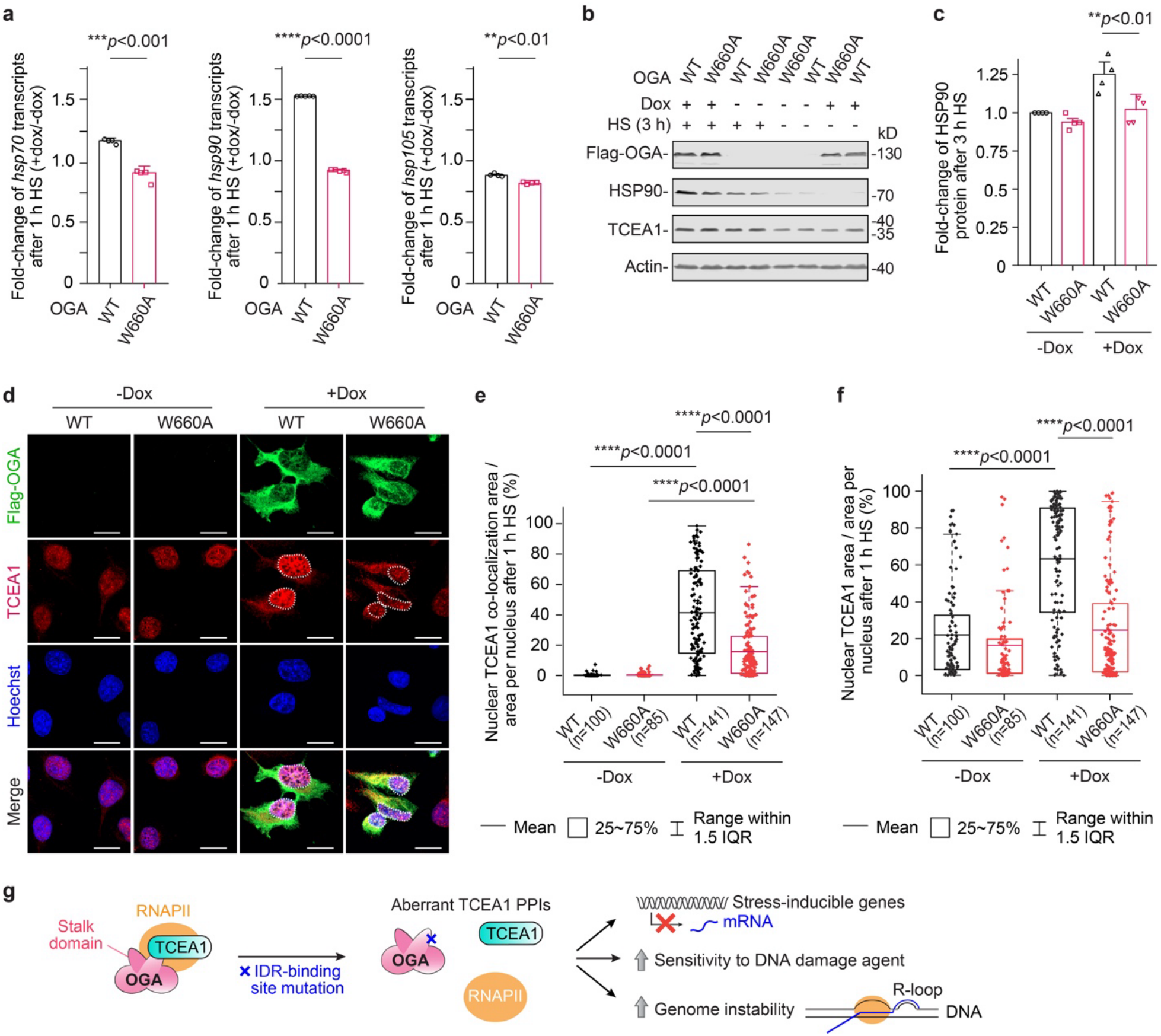
The OGA IDR-binding site modulates the cellular stress response via TCEA1-dependent transcription and formation of the OGA-TCEA1 complex upon heat shock (HS). **a**, mRNA levels of *hsp70*, *hsp90*, and *hsp105* were quantified by qPCR in T-REx 293 OGA WT or W660A cells following 1 h of HS. Flag-tagged OGA WT or W660A expression was induced with doxycycline (dox) for 50 h prior to HS. n = 4-5. Data are shown as mean ± s.d. **b**, Western blot analysis of T-REx 293 OGA WT or W660A cells after 3 h of HS, following 50 h of dox-induced expression of Flag-OGA WT or W660A. **c**, Quantification of HSP90 protein levels from panel b. n=4. Data are presented as mean ± s.e.m. **d**, Representative immunofluorescence images of HS-treated H1299 OGA WT or W660A cells stained for Flag-OGA (green), TCEA1 (red), and nuclei (blue). Flag-OGA expression was induced with dox for 50 h prior to 1 h of HS. Dashed lines indicate nuclear regions used for quantification. Two sets of additional representative images are shown in Supplementary Fig. 10b and 10c. Scale bars, 15 μm. **e,f**, Scatter plots showing nuclear TCEA1 co-localization with Flag-OGA WT or W660A (**e**) and nuclear TCEA1 distribution (**f**), quantified from panel d across three independent experiments. **g**, Proposed model showing how OGA modulates the TCEA1-RNAPII complex and TCEA1 function through its IDR-binding site, thereby influencing genome stability and cellular stress responses. *p* < 0.01 (**), *p* < 0.001 (***), *p* < 0.0001 (****). *P*-values were calculated using a two-tailed unpaired Student’s *t*-test (**a**) or one-way ANOVA followed by Tukey’s test (**c**, **e**, **f**).

## Discussion

OGA dysfunction has been implicated in impaired pluripotency^36^, abnormal embryonic development^34,70^, aging^16^, and a broad spectrum of diseases^3,4^. Yet a central paradox has persisted in the field: as the sole enzyme responsible for removing O-GlcNAc modifications from thousands of proteins—most of which lack a defined sequence motif surrounding the modification site—how does OGA achieve substrate selectivity and functional specificity? IDRs, characterized by conformational flexibility and dense PTMs, are increasingly recognized as major drivers of interaction network expansion and regulatory diversity^18–20^. By enabling transient, adaptable, and switch-like PPIs, IDRs provide a versatile molecular framework for context-dependent regulation. However, structural characterization of IDR-bound protein interfaces remains challenging, limiting mechanistic understanding and hindering the development of function-specific modulators.

In this study, we uncover a previously unrecognized mode of OGA protein recognition. We determined the crystal structure of OGA_cryst_ in complex with an unmodified peptide derived from the PDLIM7 pbIDR (PDLIM7_136-149_). This structure demonstrates that OGA engages protein partners via pbIDRs at a distal site within the stalk domain, independently of O-GlcNAc recognition. The complex reveals a distinctive clamp-shaped binding mode that couples conformational plasticity with context-sensitive recognition. Notably, the pronounced adaptability of this IDR-binding site allows OGA to remodel its surface to accommodate pbIDRs with diverse sequences and chemical properties, thereby reconciling broad binding capacity with selective functional outcomes. This mechanism provides a molecular explanation for how OGA discriminates among structurally diverse partners and is distinct from the SLiM recognition mechanism used by OGT through its non-catalytic intervening domain^71,72^. Thus, our findings reveal a unique mechanism by which OGA orchestrates dynamic PPIs in O-GlcNAc biology and establish a broader paradigm in which enzyme specificity can be encoded by adaptive recognition of disordered protein context rather than by primary sequence alone. Consistent with this model, MD simulations support a multilayered mode of pbIDR engagement that can be further tuned by PTMs. Functionally, disruption of the OGA IDR-binding site selectively impairs deglycosylation at O-GlcNAc sites located within or proximal to pbIDRs (e.g., PDLIM7, sTAB1, CDK12), while largely sparing sites embedded within folded domains such as CAMK4. Together, these findings demonstrate that OGA achieves specificity without relying on a consensus sequence. Instead, OGA employs an O-GlcNAc-independent, context-sensitive recognition mechanism governed by pbIDRs. This discovery resolves a longstanding question in the field—how a single enzyme can engage a broad proteome while selectively regulating specific partners—and establishes a mechanistic foundation for IDR-mediated enzyme specificity.

TCEA1 is one of the earliest identified transcription elongation factors essential for RNAPII function^73^, and its central domain II mediates RNAPII binding^30,59^. However, the molecular basis for selective TCEA1 recruitment to RNAPII over other nuclear proteins containing domain II-like sequences has remained unclear^74^. In parallel, OGA has been implicated in transcriptional regulation, but the underlying mechanisms are poorly defined^35^. Our proteomic and functional analyses identify elongation regulators, including CDK12 and TCEA1, as key interactors of the OGA IDR-binding site and demonstrate that assembly of the nuclear TCEA1-RNAPII complex depends on this interface. These findings reveal a previously unrecognized mechanism that promotes selective TCEA1 engagement and links OGA’s protein-recognition function to transcriptional control. The importance of this interface is further supported by variant-level analyses. All single-amino acid substitutions at OGA residue W660, a key component of the IDR-binding site, are predicted to be “likely pathogenic” by AlphaMissense (**Supplementary Fig. 11**), a deep-learning model trained on AlphaFold2-derived structural features and clinical variant data to predict missense variant pathogenicity across the human proteome^75^. Consistent with the predicted pathogenicity of W660 variants and the established importance of TCEA1-mediated PPIs, mutation of the OGA IDR-binding site disrupts the TCEA1-RNAPII axis, impairs TCEA1-dependent R-loop suppression, and increases cellular sensitivity to genotoxic stress. Moreover, this IDR-binding site regulates stress-inducible gene expression under heat shock and hypoxia-mimicking conditions through TCEA1, revealing a distinct, sugar-independent role for OGA in stress regulation. O-GlcNAc cycling enzymes are typically viewed as regulators of stress responses through global O-GlcNAc homeostasis and pro-survival signaling^76^. However, although TCEA1 is present in O-GlcNAc databases, no site-specific O-GlcNAcylation^77^ or direct interaction with OGT^78^ has been reported, suggesting that TCEA1 is minimally, if at all, O-GlcNAcylated. Thus, OGA regulates the TCEA1–RNAPII axis not through canonical deglycosylation, but via a non-catalytic, IDR-mediated recognition mechanism. This finding expands the functional repertoire of OGA beyond enzymatic removal of O-GlcNAc and reveals a distinct role for OGA as a cargo- or scaffold-like regulator of transcriptional stress responses.

In summary, we structurally and functionally characterize an IDR-binding site that enables selective, sugar-independent protein recognition by OGA. This site governs interactions with key nuclear partners such as TCEA1, linking OGA to transcriptional regulation, genome stability, and stress responses through the TCEA1-RNAPII axis. These findings substantially advance the mechanistic understanding of OGA-mediated PPIs and establish a foundation for developing PPI-targeted modulators that probe context-specific OGA functions without perturbing global O-GlcNAc homeostasis. More broadly, this work supports a conceptual shift in enzyme specificity: selective interactions can be dictated not only by primary sequence or substrate chemistry, but also by adaptive recognition of disordered protein contexts. By identifying an O-GlcNAc-independent recognition mechanism for OGA, this study reshapes current understanding of O-GlcNAc biology and opens a path toward targeting disease-relevant, context-specific OGA functions.

## Methods

### Materials

Commonly used chemicals and solvents were purchased from MilliporeSigma, Avantor, or Thermo Fisher. Other chemicals and antibodies are listed in **Supplementary Table 5**. All PDLIM7 peptides were synthesized in-house (**Supplementary Fig. 12**), except for the S144-phosphorylated peptide pPDLIM7_136-149_, which was purchased from Biomatik.

### Molecular cloning

Plasmids for expressing His-OGA_cryst_ (pESUMO-OGA_cryst_), His-OGA (pET24b-OGA), O-GlcNAcylated PDLIM7 (pETDuet-OGT-PDLIM7-myc), Flag-OGA (pcDNA5-FRT-TO-Flag_3_-OGA), and shRNA for endogenous human OGA knockdown (EZ-Tet-pLKO-Puro-shOGA) were generated from previous studies^13,37^. Plasmids for expressing O-GlcNAcylated sTAB1 (7-402 a.a, pETDuet-OGT-sTAB1), OGT (pMAL-c2x-OGT), and myc-OGA (pcDNA5-FRT-TO-myc-OGA) were generated as previously reported^37^. The plasmid pET-47b-CAMK4 for expressing CAMK4 was subcloned from pHAGE-C-HA-CAMK4, which was obtained from BioPlex^79^. Plasmids for mammalian cell expression of CCAR2 (pcDNA3-CCAR2, #35096) and BAZ1B (pcDNA6.2/N-EmGFP-DEST-BAZ1B, #65372) were obtained from Addgene. Plasmids pHAGE-C-Flag-HA-TCEA1 and pHAGE-C-Flag-HA-UCHL5 (a point-mutation at residue 732 was corrected by site-directed mutagenesis) for mammalian cell expression of TCEA1 and UCHL5 were kind gifts from Bioplex^79^. To generate plasmid pInducer20-Flag_3_-OGA for lentivirus production, Flag-OGA was subcloned into pInducer20 (Addgene, #44012) using Gateway LR Clonase II Enzyme mix (Life Technologies) following manufacturer’s instructions. All mutations in this study were generated by the QuikChange II XL Site-Directed Mutagenesis Kit (Agilent) according to manufacturer’s instructions. All constructs generated in this study were verified by DNA sequencing. All primers used for cloning in this study are listed in **Supplementary Table 6**.

### Protein expression and purification

Full-length human OGA, OGA_cryst_, and their mutant proteins were expressed and purified as previously reported^13,37^. Briefly, *E. coli* Rosetta(DE3) competent cells transformed with plasmid pET24b-OGA WT/mutant or pESUMO-OGA_cryst_ were cultured in LB medium supplemented with 50 μg/mL kanamycin and 34 μg/mL chloramphenicol at 37 °C, 250 rpm. After the optical density (OD_600_) reached 0.6, the protein expression was induced overnight by adding 0.3 mM isopropyl β-D-1-thiogalactopyranoside (IPTG) at 16 °C, 220 rpm. The cells were pelleted, resuspended in TBS buffer (20 mM Tris pH 8.0, 150 mM NaCl) supplemented with 1 mM phenylmethylsulfonyl fluoride (PMSF), and lysed by ultra-high-pressure cell homogenizer. The lysates were cleared by centrifugation at 22,500 g for 30 min and subjected to Ni-NTA affinity chromatography. The protein was eluted by TBS buffer containing 250 mM imidazole. The eluted protein was further purified by size-exclusion chromatography on an AKTA FPLC system with a Superdex 200 increase 10/300 column (Cytiva). For OGA_cryst_, SUMO protease was added to remove the N-terminal His_6_-SUMO tag before FPLC purification. The histidine at position 59 is retained at the cloning junction following SUMO protease cleavage. The protein purified in TBS buffer containing 0.5 mM tris(3-hydroxypropyl)phosphine (THP) was concentrated and stored at −80 °C until use. The purity of recombinant protein was evaluated by SDS-PGAE.

To generate O-GlcNAcylated PDLIM7 and sTAB1, pETDuet-OGT-PDLIM7-myc and pETDuet-OGT-sTAB1 were individually transformed into Rosetta2(DE3) competent cells. To generate O-GlcNAcylated CAMK4, Tuner(DE3) competent cells were co-transformed with pET47b-CAMK4 and pMAL-c2x-OGT. Proteins were then expressed and purified similarly as described above.

### Microscale thermophoresis (MST)

Serial dilution of OGA_cryst_ was prepared in TBS buffer supplemented with 0.05% Tween-20 in strip-tubes and then mixed with 100 nM of 6-FAM labeled PDLIM7_136-149_ at equal volume. After 30 minutes of pre-incubation, MST assay was performed on a Monolith NT.115 pico instrument (NanoTemper) equipped with standard capillaries to assess OGA_cryst_-PDLIM7_136-149_ binding. Dose-response curves were plotted from three independent analyses, and the equilibrium dissociation constant (*K*_d_) values were calculated using Prism 5 (GraphPad) software.

### Protein crystallization

The hanging drop vapor diffusion method was employed for the crystallization of OGA_cryst_. Purified OGA_cryst_ (3 mg/mL, 1 μL) was incubated with 2 mM PDLIM7 peptide and then mixed with an equal volume of mother liquor solution (0.032 M ammonium citrate tribasic pH 7, 0.02 M MES monohydrate, 0.128 M potassium thiocyanate, 0.016 M imidazole, 0.002 M zinc sulfate heptahydrate, 12.8% wt/vol polyethylene glycol 3,350, and 3.2% wt/vol polyethylene glycol monomethyl ether 2,000). The hanging drops were equilibrated with 200 μL of reservoir solution at 20 °C. Crystals took approximately 3-5 days to reach full size. To facilitate complex formation, crystals were soaked in the reservoir solution containing 10 mM PDLIM7 peptide overnight. Subsequently, crystals were cryo-protected in mother liquor supplemented with 12% vol/vol glycerol and flash frozen in liquid nitrogen for X-ray data collection.

### X-ray diffraction data collection, processing, and structure determination

The X-ray data were collected at the Life Sciences Collaborative Access Team (LS-CAT) beamline 21-ID-D at the Argonne National Laboratory. Data were processed using autoPROC that includes program XDS and AIMLESS for data indexing and scaling^80^. Molecular replacement was performed by Phaser^81^. Apo OGA_cryst_ structure (PDB 5TKE)^12^ was applied as the initial search model. Model building of the structure was conducted by COOT^82^ and refined by PHENIX^83^. The structural figures were prepared using PyMOL v2.5.4 (Schrödinger LLC).

### Western blot

Proteins were separated by SDS-PAGE and transferred onto a nitrocellulose membrane using the iBlot system (Life Technologies). The membrane was blocked in 0.8-1% bovine serum albumin and then hybridized with primary antibody overnight in blocking buffer at 4 °C. The blot was then washed in washing buffer (0.05% Tween-20/PBS) followed by 1 h of secondary antibody hybridization at room temperature (RT). The protein signals were developed using ECL substrate (Azure) and detected on C600 imaging system (Azure Biosystem) or Odyssey XF imager (LI-COR). Total loading of the recombinantly purified proteins was stained with RedAlert (MilliporeSigma). The intensity of detected protein band was quantified using ImageJ^84^ or Empiria v5.2 (LI-COR) and normalized to the corresponding total protein loading amount (for *in vitro* deglycosylation assay) or an internal control (e.g., actin, GAPDH, or lamin B1 for mammalian cell lysates). For relative quantification of protein complexes from immunoprecipitation or pull-down assays, the intensity of co-eluted proteins was normalized to the total intensity of affinity-purified proteins.

### *In vitro* PDLIM7 pull-down assay

Recombinantly purified His-OGA (200 nM) and myc-PDLIM7 (200 nM) proteins were mixed well in binding buffer (PBS containing 0.25% w/v bovine serum albumin) and incubated with anti-myc agarose resins (Life Technologies) at 4 °C overnight with gentle rotation. For peptide competition assays, PDLIM7_136-149_ or pPDLIM7_136-149_ peptide (300 μM each) was added to the sample during resin binding. Resins were then washed three times with tenfold resin volumes of binding buffer. The resin-bound proteins were eluted by boiling the samples with 2x SDS loading buffer for 5 minutes and subjected to SDS-PAGE for western blot analysis.

### *In vitro* OGA deglycosylation assay

In a 20 μL reaction, each recombinantly purified O-GlcNAcylated protein (3-5 μM) was incubated with 1 μM purified OGA (WT or mutant) in deglycosylation buffer (50 mM sodium phosphate pH 6.5, 100 mM NaCl, and 1 mM THP). Samples were incubated at 37 °C for 30-40 minutes with gentle rotation. Reactions containing 10 μM thiamet-G or lacking OGA served as controls. Reactions were quenched and denatured by boiling in SDS loading buffer for 5 min, followed by SDS-PAGE and western blot analysis.

### Force field parameters for Norleucine residue

To obtain the partial charges for Norleucine (NLE), geometry optimization and electrostatic potential calculation were performed using Gaussian 16 (ref. 85). Becke’s three-parameter, Lee–Yang–Parr method, and a basis set of 6-31 g* (no. B3LYP/6-31 G*) were used to perform geometry optimization. The electrostatic potential was calculated using the Hartree–Fock method with a basis set of 6-31 g* (no. HF/6-31 g*). The partial charges of NLE were then fitted using the RESP module in AmberTools21 (ref. 86) while keeping the partial charges of the backbone atoms the same as the leucine residue in AMBER 14sb^87^ force field. The non-bonded and bonded parameters of NLE were obtained from the GAFF force field^88^.

### MD simulations

The MD simulation was set up based on the crystal structure of OGA_cryst_-PDLIM7_136-149_ complex. Each structure was put in a simulation box with 1.5 nm distance between the solute and the edge of the box solvated with TIP3P water molecules. 0.15 M of NaCl were added to neutralize the system. AMBER 14sb and GROMOS 54a7 force field^89–91^ were applied for modeling the OGA_cryst_ F671A/W660A-PDLIM7_136-149_ complexes and WT OGA_cryst_-PDLIM7_136-149_ R137me1/pS144/K145me1 complexes, respectively. Because the Vienna-PTM^89,90^ web server provides complete force-field parameters and initial structural models for PTMs based on GROMOS force field, the systems for methylation and phosphorylation were constructed using Vienna-PTM. The coulombic and Lennard-Jones interactions were calculated using Particle Mesh Ewald (PME)^92^ algorithm with a short-range cut-off of 1 nm. The equilibration for each system was performed as the following: first, the energy of the system was minimized using the steepest descent algorithm. Next, NVT equilibration was performed for 2 ns with position restraints (with a force constant of 1,000 kJ mol^−1^ nm^−2^) on all heavy atoms of the protein and ligand at 300 K. V-rescale thermostat^93^ was then used with a coupling constant of 0.1 ps. Subsequently, the system was equilibrated under NPT conditions at 1 bar for 2 ns with a position restraint (a force constant of 1,000 kJ mol^−1^ nm^−2^) on all heavy atoms of the peptide. The Parrinello-Rahman barostat^94^ was used with a coupling constant of 2 ps followed by 4 sequential 2-ns NPT equilibration with decreasing values of the position restraint at 800, 600, 400, and 200 kJ mol^−1^ nm^−2^. Last, MD simulation was conducted without position restraints in NPT condition for 20 ns where the temperature of the first 10 ns was annealed from 0 to 300 K. Four independent simulations were then performed for 100 ns. The hydrogen atoms were constrained using LINCs^95^, and the Leap-frog integrator with a step size of 2 fs was used. All MD simulations were performed on GROMACS 2022.5 (ref. 96).

### Binding free energy calculations between OGA_cryst_ and PDLIM7_136-149_

The binding free energy ( *ΔG_bindin_*_g_ ) was calculated using MM/PBSA implementation in GROMACS (g_mmpbsa)^97^. The *ΔG_bindin_*_g_ was approximated by calculating the solvation free energy and solute potential energy in vacuum and solute entropy *ΔG_bindin_*_g_ = *ΔG_solvation_* + *ΔE_MM_* − *TΔS*. The *ΔG_solvation_* was calculated by solving the linear Poisson–Boltzmann equation and the solvent accessible surface area equation for the polar contribution (*ΔG_polar_*) and non-polar (*ΔG_non_*_–*polar*_) contribution, respectively. The box for *ΔG_polar_* calculation was created using the extreme coordinates of the complex in each dimension, then expanded by 1.5-fold at each direction (cfac = 1.5). The ionic strength of the system was 0.15 M NaCl with 0.95 Å and 1.81 Å radii for Na^+^ and Cl^−^. Vacuum, solute, and solvent dielectric constants were set as 1, 2, and 80, respectively. The *ΔG_non_*_–*polar*_ was calculated using the solvent accessible surface area method with probe radius = 1.4 Å, *γ*= 0.022678 kJ mol^−1^ Å^−2^, and offset = 3.84982 kJ mol^−1^ Å^−2^. The *ΔG_bindin_*_g_ was calculated for each MD frame using the last 50 ns of each MD trajectory.

### Cell culture

Flp-In T-REx-293 (T-REx 293) cell line was purchased from Life Technologies (#R78007). HEK293T and NCI-H1299 (H1299) cell lines were obtained from American Type Culture Collection (ATCC). Cells were grown following ATCC’s instructions. HEK293T, T-REx 293, and T-REx 293 derived stable cell lines were maintained in high-glucose Dulbecco’s Modified Eagle Medium (DMEM, Corning). H1299 and its derived stable cell lines were cultured in RPMI 1640 media (Corning). All media were supplemented with 10% fetal bovine serum (FBS, Cytiva) and 0.8% penicillin-streptomycin. All cells were incubated at 37 °C with 5% CO_2_ unless otherwise indicated.

### Transfection, lentivirus production, and generation of stable cell lines

For co-transfection of BAZ1B and myc-OGA, cells were seeded onto 6-well plates and cultured overnight to reach approximately 80% confluency, followed by transfection using TransIT-X2 (Mirus) according to the manufacturer’s instructions. For all other transfections, cells were seeded onto 6-well plates overnight to reach approximately 70% confluency and transfected using the calcium phosphate method as previously described^98^. For lentiviral particle generation, HEK293T cells were co-transfected with psPAX2 (Addgene #12260), pCMV-VSV-G (Addgene #8454), and the plasmid encoding the target cDNA or shRNA. Lentiviral supernatants were collected at 24 and 48 h post-transfection, pooled, filtered, and stored at −80 °C until use.

To generate T-REx 293 stable cell lines, T-REx 293 cells were co-transfected with plasmids encoding the target cDNA and pOG44 (Invitrogen #V600520) for 48 h. H1299 stable cell lines were generated by lentiviral transduction in the presence of 0.08 μg/mL hexadimethrine bromide for 24-48 h. Cells were subsequently replated onto 6-well or 10-cm plates at low density and screened for 3-4 weeks in antibiotic-containing medium. Stable cell lines with inducible knockdown of endogenous OGA were generated first, followed by establishment of second-generation cell lines expressing inducible Flag-OGA WT or mutant constructs.

### Cellular treatment and doxycycline (dox) induction

To induce Flag-OGA expression concurrently with knockdown of endogenous OGA, T-REx 293- and H1299-derived stable cell lines were treated with dox at concentrations of 40-55 ng/mL and 50-70 ng/mL, respectively, for the indicated durations. Dox-containing medium was refreshed every two days as needed. For MG132 treatment, cells were incubated with 35 μM MG132 in dox-containing medium for 3 h. For heat shock (HS) experiments, cells were incubated at 42 °C for the indicated time in the presence or absence of dox. For dimethyloxalylglycine (DMOG) treatment, cells were incubated with 2 mM DMOG in the presence or absence of dox for the indicated time.

### Sample preparation for O-GlcNAcome and whole-cell proteome

T-REx 293 OGA WT or mutant cells were seeded overnight to reach around 65% confluence in 15-cm plates. After 24 h induction of Flag-OGA expression, cells were washed by PBS and harvested by scrapping. Cell pellets were snap-frozen in liquid N_2_, stored at −80 °C, and used within two weeks. Pellets were lysed at 4 °C in lysis buffer (50 mM Tris pH 8, 0.5% sodium deoxycholate (SDC), 150 mM NaCl, 1% NP-40, 2.5 mM EDTA, 10 μM thiamet-G, and protease inhibitor cocktail). Cell lysates were cleared by centrifugation at 16,000 g for 15 min at 4 °C. Protein concentrations were measured by BCA protein assay (Life Technologies). Subsequently, 10 mg cell lysates were subjected to MeOH precipitation overnight at −80 °C and the protein pellets were re-solubilized in solubilization buffer (8 M urea and 100 mM triethylammonium bicarbonate (TEAB, MilliporeSigma)). Undissolved proteins were pelleted by centrifugation and re-solubilized in the solubilization buffer containing 0.12% ProteaseMAX (Promega). All dissolved protein solutions were combined, reduced by 10 mM dithiothreitol (DTT) for 30 min at RT, and alkylated with 55 mM iodoacetamide for 30 min at RT. Proteins were then diluted in 25 mM TEAB (final 1 M urea) followed by overnight digestion at RT with trypsin/Lys-C mix (70:1 = protein: protease, w/w, Promega). Digestion was quenched by 0.5% formic acid (FA) and the samples were desalted by SDB-XC StageTip as previously described^99^. Samples were then dried by vacuum centrifugation and stored at −80 °C until use.

For dimethyl labeling, the dried peptide samples were re-dissolved in 0.1 M TEAB to reach around 1 mg/mL final concentration. The dimethyl labeling reactions were performed as previously reported with minor modifications^100^. Briefly, every 100 μL of peptide sample was mixed with 6 μL of 4% formaldehyde-H_2_ (light, labeling WT OGA), 4% formaldehyde-D_2_ (medium, labeling OGA F671A), or 4% formaldehyde-^13^CD_2_O (heavy, labeling OGA W660A), along with sodium cyanoborohydride (light and medium) or sodium cyanoborodeuteride (heavy). Samples were then incubated at RT for 2 h with rotation and the labeling reactions were quenched by 1% ammonium hydroxide and 10% FA. The differentially isotope-labeled samples were combined, desalted by SDB-XC StageTip, and dried by vacuum centrifugation. Around 20 μg peptides from each sample were proceeded to peptide fractionation for whole-cell proteome analysis. The remaining peptides were subjected to O-GlcNAc peptide enrichment.

Enrichment of O-GlcNAc peptides was performed using PTMScan® O-GlcNAc [GlcNAc-S/T] motif kit (Cell Signaling) following the manufacturer’s instructions. Briefly, the peptides were dissolved in IAP buffer, and the insoluble fractions were removed by centrifugation at 10,000 g for 5 min at 4 °C. Cleared peptide solution was mixed with antibody-conjugated resins and incubated overnight at 4 °C with rotation. Resins were washed three times with IAP buffer and another three washes with water. The resin-bound peptides were eluted twice with 0.15% FA and another time with 0.15% FA in 50% ACN. The eluents were combined and dried by vacuum centrifugation. Peptide fractionation was conducted using SDB-RPS StageTip as previously described. Peptides were sequentially eluted into four or five fractions using the following buffers: 60 mM ammonium acetate/20% ACN/0.5% FA, 100 mM ammonium acetate/30% ACN/0.5% FA, 125 mM ammonium acetate/40% ACN/0.5% FA, 150 mM ammonium acetate/50% ACN/0.5% FA, and 5% ammonium hydroxide/80% ACN. All fractions were dried by vacuum centrifugation and stored at −80 °C until LC-MS/MS analyses.

### Sample preparation for nuclear proteome and OGA interactome

T-REx 293 OGA WT and mutant cells were seeded in 10-cm plates overnight to reach around 50% confluence. After 48 h of dox induction, cells were washed by PBS, harvested by scrapping, and resuspended in serum-free medium containing 1.6% formaldehyde (Electronic Microscopy Science) for 8 min at RT with rotation. The crosslinking reaction was quenched by 125 mM glycine with 5 min of rotation. Cells were then pelleted by centrifugation at 1,500 g for 3 min at 4 °C followed by PBS wash twice. The final pellets were snap-frozen in liquid N_2_ and stored at −80 °C until lysis.

Cell lysis was performed at 4 °C throughout the process with all lysis buffers containing protease inhibitor cocktail. The cell pellets were first lysed using 1.3 mL CE buffer (20 mM HEPES pH 8, 10 mM KCl, 1.5 mM MgCl_2_, and 0.02% SDC), and the lysates were layered onto a 500 μL cushion buffer (24% sucrose, 10 mM HEPES pH 8, and 150 mM NaCl) and centrifuged at 3,000 g for 10 min at 4 °C to isolate nuclear pellets. The nuclear pellets were subsequently lysed using a low-salt NE buffer (20 mM HEPES pH 7.5, 50 mM KCl, 1.5 mM MgCl_2_, 25% glycerol, 0.01% SDC, and 75 U/mL Benzonase (MilliporeSigma)) followed by centrifugation at 2,500 g for 10 min at 4 °C. The collected supernatants were labeled as “low-salt nuclear extracts”. The remaining pellets were lysed using a high-salt NE buffer (50 mM HEPES pH 7.5, 450 mM NaCl, 0.5 mM spermidine trihydrochloride, 20 mM KCl, 25% glycerol, 0.25% SDC, and 2 U/mL Ribolock inhibitor) with probe sonication (10 seconds on, 20 seconds off, 6 cycles, Sonic Dismembrator, Fisher Scientific). The lysates were then combined with low-salt nuclear extracts and centrifuged at 17,000 g for 10 min at 4 °C to remove cell debris. Protein concentration was determined by BCA protein assay. For nuclear proteome sample preparation, 50 μg of lysates from each cell line were de-crosslinked at 90 °C for 15 min, cooled to RT, and subjected to MeOH precipitation, digestion, desalting, and dimethyl labeling as mentioned above. Peptides were then fractionated into two fractions using SDB-RPS StageTip.

To prepare samples for nuclear OGA interactome analysis, affinity purification of Flag-OGA (WT or mutant) complexes was performed. 4.6 mg of cell lysate was diluted to 1 μg/μL in IP buffer (50 mM HEPES pH 7.4 and 200 mM NaCl) with a final detergent concentration below 0.02%. Lysates were incubated with anti-Flag affinity gel (M2, MilliporeSigma) and rotated overnight at 4 °C. After approximately 12 h of binding, the resins were washed once with 15 resin volumes of buffer I (50 mM HEPES pH 7.4 and 250 mM NaCl), followed by four washes with buffer II (50 mM HEPES pH 7.4 and 400 mM NaCl), and a final wash with 50 mM TEAB with thorough mixing. Samples were then de-crosslinked as above mentioned and subjected to on-bead digestion as previously reported, with minor modifications^101^. Briefly, resins were incubated at RT for 8 h in digestion buffer (50 mM Tris pH 7.4, 50 mM TEAB, 1.5 M urea, and 4 mM DTT) containing 50 ng/μL Lys-C/Trypsin, followed by two washes with digestion buffer. The remaining resins were further digested overnight in 25 mM TEAB containing 0.8 ng/μL Lys-C/trypsin. Digestion was quenched by addition of formic acid (FA) to a final concentration of 0.5%. Supernatants from both digestion steps and all washes were combined, desalted, and subjected to dimethyl labeling. Labeled peptides were fractionated into three fractions using SDB-RPS StageTIP, dried by vacuum centrifugation, and stored at −80 °C until LC-MS/MS analysis.

### NanoLC-MS/MS analysis

Peptides were resuspended in 0.1% FA and analyzed on mass spectrometers (Thermo Scientific Orbitrap Fusion Lumos Tribrid for the O-GlcNAcome, Orbitrap Exploris 480 for the whole-cell proteome, and Q Exactive HF for the nuclear proteome and OGA interactome) equipped with a Dionex Ultimate 3000 UPLC system (Thermo Scientific). Solutions of 0.1% FA and 80% ACN/0.1% FA were used as mobile phase A and B, respectively. Peptides were separated on a 75 μm × 15 cm homemade column packed with BEH C18 (1.7 μm, 150 Å, Waters) via a linear gradient of 3–30% B in 80 min (O-GlcNAcome), 3–37.5% B in 100 min (whole-cell proteome), or 4–30% B in 30 min (nuclear OGA interactome and proteome). For O-GlcNAcome analysis on the Fusion Lumos mass spectrometer, mass spectra from survey full scans were acquired in the Orbitrap (m/z 300–1800) at a resolution of 60,000 with a normalized automated gain control (AGC) target of 50% and a maximum injection time of 50 ms. Data-dependent HCD MS/MS scans were acquired for the 20 most intense precursor ions at a resolution of 30,000 and a normalized collision energy of 25. HCD-induced EThcD MS/MS scans were triggered by the detection of oxonium ions at *m/z* 204.087, 138.055, or 168.065 (mass tolerance at 15 ppm) with ETD reaction times of 50, 20, and 9 ms. The AGC target and collision energy were set at 20 and 25%, respectively, with a resolution of 60,000 and detection range of *m/z* 110-2,000. For MS analysis on the Exploris 480, mass spectra from survey full scans were acquired in the Orbitrap (*m/z* 350-1200) at a resolution of 60,000, with an AGC target of 300%. For data-dependent HCD MS/MS scans, a cycle time of 3 s, intensity threshold of 1e4, maximum injection time of 40 ms, collision energy of 30%, and resolution of 15,000 were used. For MS analysis on the Q Exactive HF, full MS scans were acquired in the Orbitrap (*m/z* 200–2,000) at a resolution of 70,000 with an AGC target of 1e6. The top 10 precursor ions were selected for data-dependent HCD MS/MS scans at a resolution of 17,500 with an AGC target of 1e5. The maximum injection time and normalized collision energy were set at 100 ms and 30%, respectively. Dynamic exclusion was applied for all MS analyses. MS data were collected from three biological and two technical replicates.

### Proteomic data analysis

MaxQuant (v. 1.6.1.0)^102^ was used for peak detection, peptide identification, and quantitation with default settings and the UniProt^103^ human database (the Flag-OGA sequence was substituted for the endogenous OGA sequence in the database search). Basic search criteria include trypsin specificity, dimethyl labeling, variable modifications of oxidation (Met), fixed modification of carbamidomethyl (Cys), peptide lengths of 7-30 residues, and the “match between runs” option enabled. For O-GlcNAcome and whole-cell proteome analyses, HexNAc modification of Ser/Thr residues was included as an additional variable modification. Peptides were identified at a 1% false discovery rate. Data imputation was performed by Perseus (v 2.1.3)^104^ for statistical analysis. O-GlcNAc peptides/sites and proteins with missing dimethyl-labeled ratios across all three biological replicates were excluded from data imputation. For stoichiometry calculations, the log_2_ ratio (mutant/WT) of each O-GlcNAc site was normalized to the corresponding log_2_ ratio of the proteins detected in the whole-cell proteome (log_2_ ratio = 0 for non-detected proteins). The O-GlcNAc sites with PTM localization probability^105^ of medium (0.5-0.75) or high (≥ 0.75) were used for bioinformatic analysis. Dysregulated proteins or O-GlcNAc sites were defined as those showing ≥ 1.5-fold changes in abundance between WT and mutant OGA cells (*p* < 0.05, one-tailed Student’s unpaired t-test). Volcano plots and Venn diagrams were generated using VolcaNoseR^106^ and Origin 8 (OriginLab), respectively. Protein list with nuclear localization was retrieved from Uniprot and QuickGO^107^. Protein interaction networks with functional annotation were analyzed using STRING^108^ with a medium confidence threshold (0.5). For better network clustering, three additional protein nodes that are strongly connected with our experimentally identified network were predicted and added using STRING algorithm^108^ and marked with gray color. Cytoscape (Cytoscape Consortium, v3.7.1)^109^ was used for visualization and network clustering. Protein nodes without associations were excluded from **Fig. 5f**.

### Cell lysis for western blot analysis

Cells were washed by PBS and harvested by scrapping. The cell pellets were stored at −80 °C until use. All lysis procedures were performed on ice or at 4 °C with lysis buffers containing protease inhibitor cocktail.

Whole-cell lysis was conducted in RIPA buffer (50 mM Tris pH 8.0, 150 mM NaCl, 0.2 mM EDTA, 0.1% SDS, 0.2% sodium deoxycholate, and 1% NP-40). For immunoprecipitation and following western blot analysis, cell pellets were lysed in IP buffer (50 mM HEPES pH 8.0, 300 mM NaCl, 0.2 mM EDTA, and 1% NP-40). To obtain nuclear extracts, cell pellets were first lysed in CE buffer (50 mM HEPES pH 8, 10 mM KCl, 1 mM MgCl_2_) and centrifuged at 3,000 g for 10 min at 4 °C. The remaining nuclear pellets were further lysed in NE-IP buffer (50 mM HEPES pH 7.4, 300 mM NaCl, 1% NP-40, 25% glycerol). Cell debris was removed by centrifugation at 15,500 g for 15-20 min at 4 °C. Protein concentration was measured by BCA protein assay.

Lysates were boiled in DTT-containing SDS sample buffer and resolved by SDS-PAGE on 8% or 10% Tris-glycine gels. For analysis of HS- or DMOG-treated cells, as well as proteins ≥ 180 kDa, samples were prepared in DTT-containing LDS sample buffer, heated at 80 °C, and separated by SDS-PAGE using 10% Bis-Tris or 7% Tris-acetate gels, respectively.

### Co-immunoprecipitation

Lysates were diluted to approximately 1 μg/μL in PBS containing a protease inhibitor cocktail. Approximately 5% of the lysate was reserved as an input control. Immunoprecipitation of Flag-, HA-, or myc-tagged protein complexes was performed using anti-Flag, anti-HA, or anti-myc agarose resins (Life Technologies), respectively, according to the manufacturer’s instructions. Briefly, lysates were incubated with agarose resins at 4 °C for 16-19 h with gentle rotation. The resins were then washed two to three times with wash buffer I (20 mM Tris-HCl, pH 7.5, 150 mM NaCl, 0.05% NP-40) and once with wash buffer II (20 mM Tris-HCl, pH 7.5, 150 mM NaCl), with thorough mixing. Resin-bound proteins were eluted twice by incubation with 2x SDS or LDS sample buffer at 35 °C for 15 min. The resins were subsequently heated at 80 °C for an additional 5 min, and the last batch of eluent was collected. Combined eluents were heated for 5 min in the presence of DTT, and resolved by SDS-PAGE for western blot analysis. For co-immunoprecipitation of endogenous RNAPII or CDK12 complexes, DynaGreen™ protein A/G magnetic beads (Life Technologies) were used according to the manufacturer’s instructions. Nuclear lysates were pre-cleared by incubation with protein A/G magnetic beads (MCE) for 45 min at 4 °C, followed by incubation with the indicated antibodies and beads for 16-19 h at 4 °C with rotation. Washing and elution were performed as described above.

### Cell viability assay

Cells were seeded in 96-well plates overnight to achieve around 20% confluence (100 μL/well) followed by 60 h of dox induction. Cells were then incubated with freshly prepared CDDP containing medium (+ dox) for another 48 h. Cell viability was measured with CCK-8 (APExBIO) on CLARIOstar Plus plate reader (BMG Labtech) following the manufacturer’s instructions. Relative cell viability of CDDP-treated cells was determined by normalizing measurements to the untreated control group. Data were quantified from two independent experiments.

### RNA extraction, cDNA synthesis, and real-time quantitative PCR (qPCR)

Cells were seeded in 6-well plates at approximately 30% confluence and subjected to dox induction for 50 h. Total RNA was isolated using TRIpure Isolation Reagent (MilliporeSigma), and cDNA synthesis was performed with the Maxima H minus first strand cDNA synthesis kit with DNase (Life Technologies), following the manufacturers’ instructions. cDNA samples were stored at −80 °C and used within two weeks. For qPCR analysis, 2 ng of cDNA was mixed with PowerTrack SYBR Green master mix (Life Technologies) according to the manufacturer’s instructions. qPCR was performed on a Roche LightCycler 480 II using the following cycling conditions: 95 °C for 1 min, followed by 40 cycles of amplification at 95 °C for 15 s, and 60 °C for 1 min. The transcripts were relatively quantified using the formula 2^-ΔΔCт^ (Cт, cycle threshold). Primers used in the qPCR analysis were listed in **Supplementary Table 6**.

### Immunofluorescence staining

Cells were seeded on poly-D-lysine (Sigma) coated coverslips and subjected to dox induction followed by HS or DMOG treatment. S9.6 staining was performed as previously described with minor modifications^61^. Briefly, cells were washed with PBS, fixed in cold MeOH at −20 °C for 7 min, rehydrated in PBS, and permeabilized with 0.2% Triton X-100 for 7 min. To reduce nonspecific binding while preserving RNA-DNA hybrids, samples were treated with RNase A similarly as previously reported^110,111^ (Thermo Scientific) at 0.1 mg/mL in high-salt buffer (10 mM Tris, pH 7.5, 400 mM NaCl) for 1 h at 37 °C. After washing with PBS, cells were incubated with or without RNase H (New England Biolabs) (100 U/mL) for 4 h at 37 °C in reaction buffer following manufacturer’s instructions. S9.6 antibody hybridization was then performed overnight at 4 °C, followed by incubation with goat anti-rabbit IgG Alexa Fluor 647 secondary antibody for 45 min at RT. For nucleolar or Flag staining, samples were blocked in 3% BSA/PBS and incubated with rabbit anti-nucleoli or anti-Flag antibodies, followed by goat anti-rabbit IgG Alexa Fluor 594 secondary antibody as described above. For Flag-OGA staining or co-staining of Flag-OGA and endogenous TCEA1, cells were washed with PBS and fixed in cold MeOH/ACN (1:1) at −20 °C for 1- or 3-min. Cells were then rehydrated in PBS, permeabilized with 0.5% Triton X-100/PBS, and blocked with 2.5% BSA/0.1% Triton X-100/PBS. Antibody incubation was performed sequentially using mouse anti-Flag, goat anti-mouse IgG Alexa Fluor 647, rabbit anti-TCEA1, and goat anti-rabbit IgG Alexa Fluor 594 antibodies. All coverslips were counterstained with Hoechst 33342 (BD Pharmingen), mounted, sealed, and stored at 4 °C until imaging. Images were acquired using an A1R+ confocal laser scanning microscope (Nikon) with Z-stacking and a 60x oil-immersion objective. Image processing and quantification of nuclear S9.6 intensity were performed using Fiji^112^. Area quantification of TCEA1, Flag-OGA, and their nuclear co-localization was conducted using the BIOP version of JACoP plugin^113^.

### Alkaline comet assay

Cells were seeded in 6-well plates at a density of 2 x 10^5^ cells per well and subjected to dox induction for 72 h. The comet assay was performed using CometAssay® kit (R&D Systems) following manufacturer’s instructions. Briefly, trypsinized cells (1 x 10^5^ cells/mL) were mixed with pre-warmed 0.1% low-melting agarose at a 1:10 ratio (cell suspension: agarose), and immediately spread onto CometSlides (R&D Systems). After gel solidification, slides were immersed in lysis buffer (R&D Systems) overnight at 4 °C, followed by incubation in alkaline unwinding solution (200 mM NaOH, 1 mM EDTA, pH >13) for 1 h at 4 °C. Cells were separated by electrophoresis at 21 V using alkaline electrophoresis solution (200 mM NaOH, 1 mM EDTA, pH >13). Following electrophoresis, slides were rinsed with water, fixed in 70% ethanol for 5 min, and stained with SYBR Green I (MCE). All alkaline buffers were freshly prepared before use. Comet images were acquired using a Lionheart FX automated microscope (BioTek) with a 10x objective. Image processing was performed using Fiji. Identification of comet heads and tails as well as quantification of the Olive moment were carried out using the OpenComet plugin^114^. Cells lacking a distinct comet head, indicative of potential apoptosis, were excluded from analysis.

### Statistical analysis

The graph preparation and statistical analysis (Student’s t-test or one-way ANOVA followed by Tukey’s test) were performed using Prism 5 (GraphPad) or Origin 8 (OriginLab). The statistical significance cutoff was set at *P*-value < 0.05.

## Data availability

The crystal structures of OGA_cryst_-PDLIM7_136-149_ complex and peptide-unbound OGA_cryst_ have been deposited to RCSB PDB 36HQ and 40BS, respectively. The raw MS/MS data and output tables of MaxQuant have been deposited to the ProteomeXChange Consortium (http://proteomecentral.proteomexchange.org) via the PRIDE partner repository^115^. The dataset identifiers are PXD074842 (O-GlcNAcome), PXD074789 (whole cell proteome), PXD076563 (nuclear OGA interactome), and PXD076599 (nuclear proteome).

## Acknowledgements

We gratefully acknowledge Dr. Ylva Ivarsson’s group for performing the ProP-PD analysis; Dr. Samuel Gellman’s group and Dr. Weiping Tang’s group for providing technical support with peptide synthesis; Dr. Arash Bashirullah’s group for assistance with qPCR analysis; and Dr. Michael Taylor and Dr. Jun Dai for their support with cell imaging. We thank the staff of the Life Sciences Collaborative Access Team (LS-CAT) for assistance with X-ray data collection. We also acknowledge access to instrumentation supported by the University of Wisconsin-Madison School of Pharmacy Medicinal Chemistry Center and the Lachman Institute for Pharmaceutical Development. This work was supported by the National Institutes of Health (NIH) grant R01 GM152998 (J.J.), the University of Wisconsin-Madison Vilas Faculty Mid-Career Investigator Award (J.J.), and the Anna Apinis Professorship (J.J.). L.L. acknowledges funding support from NIH R01 DK071801 and R01 AG052324. Some of the mass spectrometers were acquired using NIH shared instrument grants S10 OD028473 (L.L.) and S10 RR029531 (L.L.).

## Author Contributions

J.J. and C-W.H. conceived and designed the project. J.J. supervised all aspects of the research and manuscript preparation. J.X. purified most of the proteins, determined the X-ray crystal structures of both the protein-peptide complex and the peptide-unbound protein, and performed *in vitro* protein binding, OGA deglycosylation, and kinetic analyses. C-W.H. conducted proteomic, biochemical, and cell-based experiments, and performed bioinformatic analysis. Z.Z.H. synthesized and purified the PDLIM7 peptides and also purified several recombinant proteins.

A.W. generated stable T-REx 293 cell lines expressing OGA WT and mutant constructs, purified O-GlcNAcylated PDLIM7, and performed the immunoprecipitation assay in Supplementary Figure 1c. Under the supervision of X.H., Y.L. and I.C.U. performed molecular dynamics simulations and binding free energy calculations. Under the supervision of L.L., F.W. and H.L. ran LC-MS/MS samples prepared by C-W.H. (H.L. ran samples on the Lumos instrument; F.W. ran samples on other MS instruments). J.X., C-W.H., J.J., Y.L., and I.C.U. drafted the manuscript. C-W.H. and J.J. revised the manuscript with input from other authors.

