## Supplementary material for "A structurally defined, sugar-independent IDR-binding site directs O-GlcNAcase specificity and stress regulation": SI

*Correspondance: jiaoyang.jiang@wisc.edu


**This PDF file includes:**

Supplementary Methods

Supplementary Figures 1-12

Supplementary Tables 1-6

Supplementary References

### Supplementary Methods

#### Solid-phase peptide synthesis

Peptides were synthesized on a CEM microwave reactor using Rink amide MBHA resin (Millipore, 100-200 mesh, 0.61 mmol/g). Resins were swollen in DMF followed by deprotection with 20% piperidine in DMF and DMF wash five times. Coupling was performed in the coupling solution (Fmoc-AA-OH/HATU/DIPEA=4.4:4:8 or Fmoc-AA-OH:DIC:Oxyma=4:4:4) with the following reaction parameters: 70 °C for 8 min, 70-75 °C for 2.5 min, and 75 °C for 8 min. Resins were drained by filtration and washed with DMF at least four times. For biotinylated peptides used in the thermal shift assay, biotin coupling was performed after the final Fmoc deprotection with a ratio of biotin/HATU/DIPEA=2.2:2:4 (equivalents to synthesis scale). If needed, capping was performed in the capping solution (DMF:DIPEA:acetic anhydride=8:2:1) for 2 minutes at 75 °C. For peptide used in Microscale Thermophoresis (MST) assay, 6-FAM coupling was performed with a ratio of 6-FAM:HATU:DPIEA=2.2:2:4.4 using Fmoc-Lys(Alloc)-OH. The deprotection and coupling steps were continued until the peptide synthesis was complete. Alloc was removed after the peptide assembly using $Pd(PPh_3)_4$ (0.35 equivalent) and phenylsilane (20 equivalents) as the catalyst and scavenger, respectively.

The peptides were cleaved from the resins and deprotected using a cleavage cocktail (95% TFA, 2.5 % $H_2O$, 2.5% triisopropylsilane) for 2 h at room temperature (RT). The cleavage mixture was concentrated with nitrogen gas, and the crude peptides were precipitated with 8 volumes of ice-cold diethyl ether, dried with nitrogen gas, and redissolved in $H_2O$/ACN. Crude peptides were then purified on reverse-phase HPLC (RP-HPLC) and lyophilized to white powders. The purity (≥ 99%) and identity of each peptide was confirmed by analytical RP-HPLC and MALDI-TOF MS, respectively (**Supplementary Fig. 12**).

#### Thermal shift assay

The thermal shift assay was performed on a StepOnePlus Real-Time PCR System (Applied Biosystems) with melting curve program. In a 20 µL reaction, 2.5 µM $OGA_{cryst}$ or full-length OGA was mixed with 200 µM PDLIM7 peptide and 8 µM SYPRO Orange dye in TBS buffer (20 mM Tris pH 8.0, 150 mM NaCl). Fluorescence was measured using ROX channel. Data were acquired from 25 to 95 °C with a temperature inclement of 0.5 °C. This experiment was performed in triplicate. The first derivatives of the fluorescence curves were used to determine the melting temperature ($T_m$) values.

#### OGA kinetic assays

The steady-state kinetic parameters of OGA were determined as previously reported using *p*-nitrophenyl-*N*-acetyl-β-D-glucosaminide (pNP-GlcNAc) as the substrate[1,2]. Briefly, purified OGA was diluted in reaction buffer containing 50 mM sodium phosphate pH 6.5, 100 mM NaCl, and 0.1 mg/mL BSA. Reactions were carried out in a final volume of 25 µL, containing 20 nM purified OGA (WT or mutant) and pNP-GlcNAc at concentrations of 100, 500, 1200, 2500, 4000, or 6000 µM. Samples were incubated at 37 °C for 16 min and quenched by the addition of 35 µL of 0.5 M sodium carbonate. Subsequently, 50 µL of the quenched reaction mixture was transferred to a clear half-area 96-well plate, and absorbance at 405 nm was measured using a BioTek Synergy H1 Hybrid microplate reader (Agilent). The amount of released *p*-nitrophenol from OGA catalyzed GlcNAc hydrolysis was quantified using a standard curve generated with *p*-nitrophenol prepared in the same reaction buffer. All reactions were performed in triplicate. Data fitting and calculation of Michaelis-Menten kinetic parameters were performed using Prism 5.

### Supplementary Figures

**a**

| PDLIM7 peptide | Sequence |
| --- | --- |
| #1 $PDLIM7_{107-120}$ | $_{107}APSVSLNKTARPFG_{120}$ |
| #2 $PDLIM7_{136-149}$ | $_{136}LRPLVPDASKQRLM(Nle)_{149}$ |
| #3 $PDLIM7_{164-177}$ | $_{164}SRSFRILAHLTGTE_{177}$ |
| #4 $PDLIM7_{180-193}$ | $_{180}QDPDEEHLKKSSQV_{193}$ |

**b**

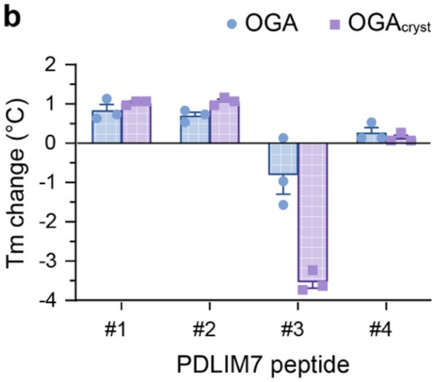


**c**

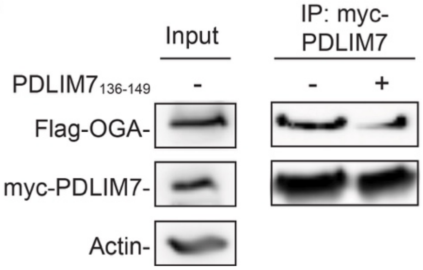


**Supplementary Figure 1**. **Analyses of PDLIM7 peptides binding to OGA *in vitro*. a,** List of synthesized PDLIM7 peptides derived from the predicted protein-binding intrinsically disordered region (pbIDR). **b**, Thermal shift assays of OGA and $OGA_{cryst}$ incubated with the PDLIM7 peptides shown in panel **a**. $T_m$, melting temperature. Data are presented as mean ± s.d. (n = 3). **c**, Western blot analysis of immunoprecipitated myc-PDLIM7 complexes from T-REx 293 cells co-expressing myc-PDLIM7 and Flag-OGA. The $PDLIM7_{136-149}$ peptide was added to cell lysates at 200 µM during immunoprecipitation.

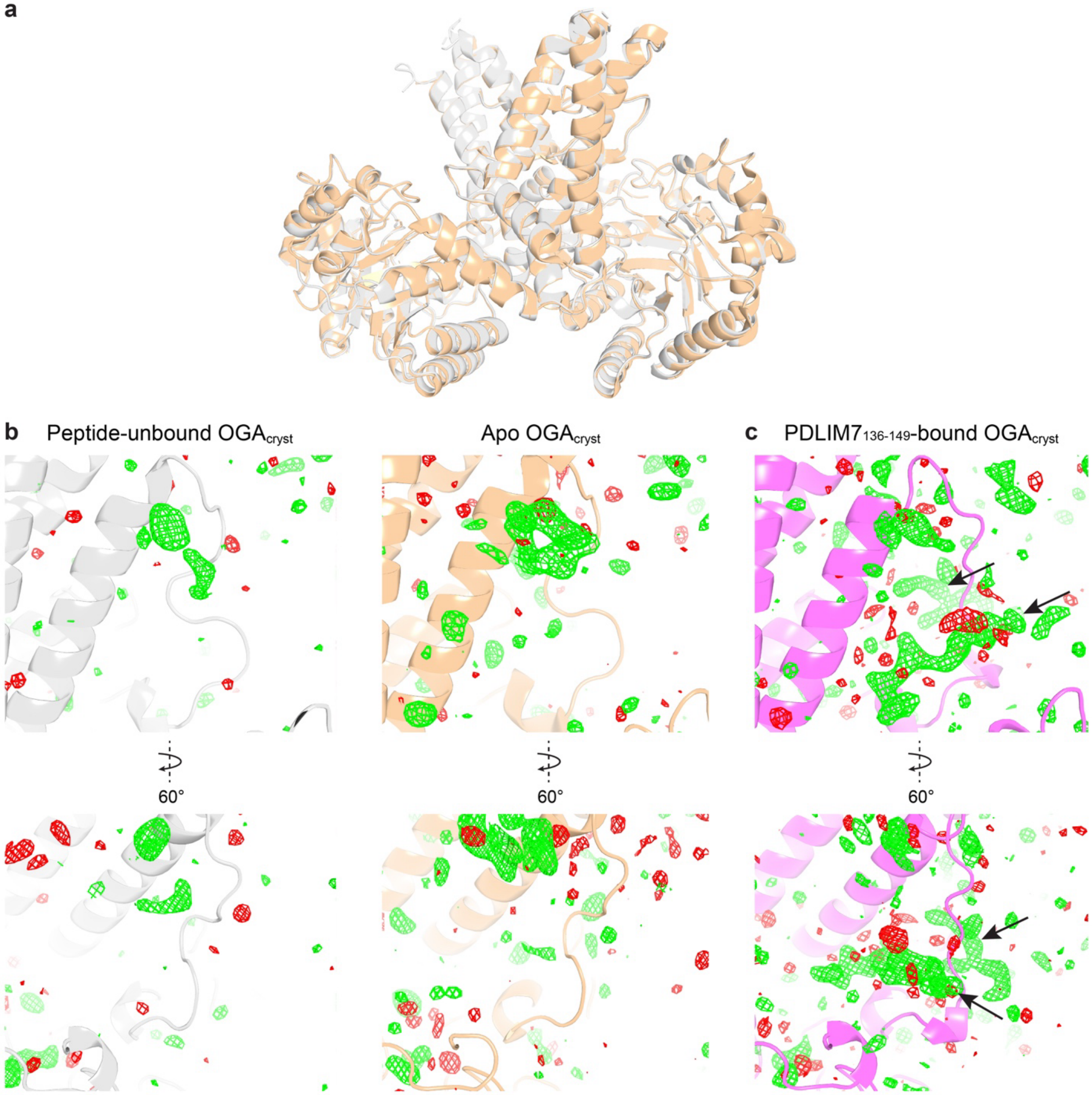


**Supplementary Figure 2. Peptide-associated electron density is detected only in the $PDLIM7_{136\text{-}149}$-bound $OGA_{cryst}$ structure.** **a,** Superposition of the peptide-unbound $OGA_{cryst}$ structure determined in this study (grey) and the previously reported apo $OGA_{cryst}$ structure (PDB: 5TKE; wheat), showing close structural agreement (Cα RMSD = 0.348 Å over all aligned residues). **b,** mFo–DFc difference electron density maps of the peptide-unbound $OGA_{cryst}$ (left) and apo $OGA_{cryst}$ (right) structures at the flexible loop region, showing no detectable peptide density. **c,** Simulated-annealing omit mFo–DFc difference electron density map of the $PDLIM7_{136–149}$-bound $OGA_{cryst}$ structure, revealing distinct peptide-associated electron density (black arrows). Difference maps are contoured at $+3.0\sigma$ (green mesh) and $-3.0\sigma$ (red mesh). The peptide-unbound, apo, and peptide-bound $OGA_{cryst}$ structures are shown as gray, wheat, and magenta cartoons, respectively. $PDLIM7_{136–149}$ residues were omitted from the structural model before simulated annealing to generate the omit map.

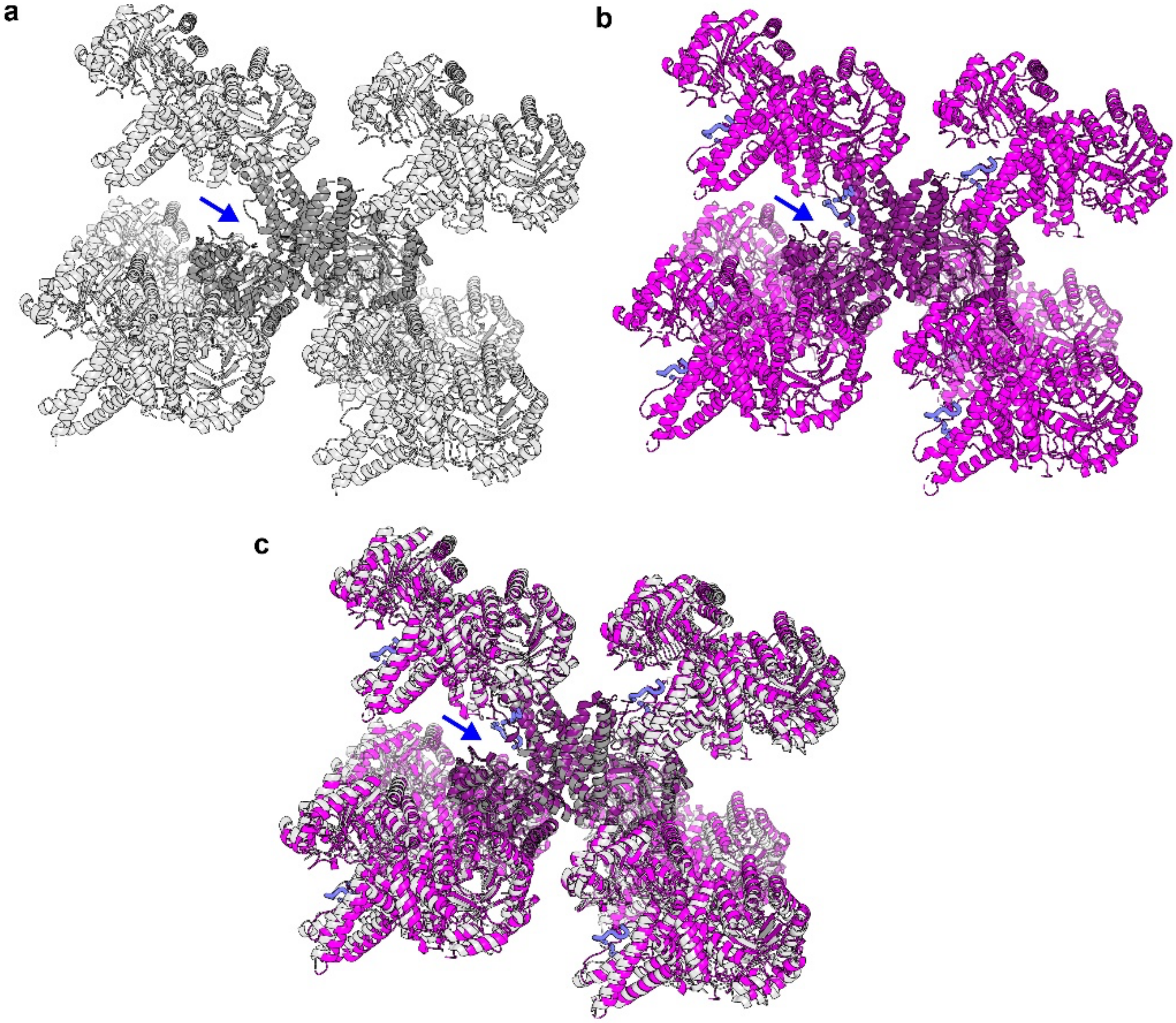


**Supplementary Figure 3. Crystal packing interactions in apo and PDLIM7$_{136\text{-}149}$-bound OGA$_{cryst}$ structures.** **a,b,** OGA$_{cryst}$ dimers in the apo (**a**, dark gray) and PDLIM7$_{136\text{-}149}$-bound (**b**, dark purple) crystal structures, with symmetry mates within 5 Å of the dimer shown in light gray and magenta, respectively. PDLIM7$_{136\text{-}149}$ is shown as a slate-colored cartoon. Arrows indicate the solvent-accessible cleft in one monomer, where the OGA loop is ordered. In the other monomer, the corresponding cleft is occluded by a symmetry mate, and the loop is disordered and not modeled. **c,** Superposition of the apo and PDLIM7$_{136\text{-}149}$-bound OGA$_{cryst}$ dimers and their respective symmetry mates.

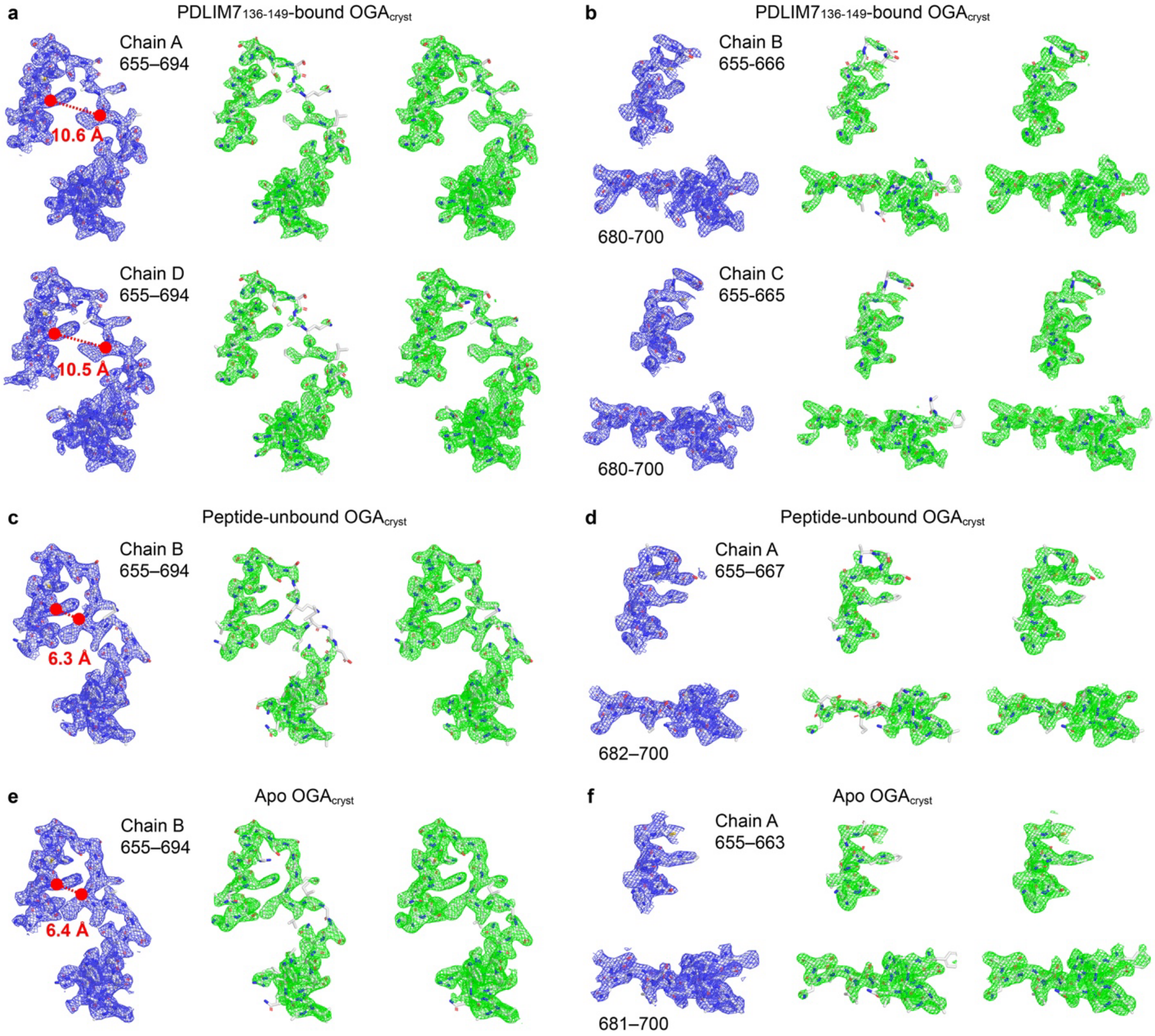


**Supplementary Figure 4. The electron density of the OGA loop region changes upon PDLIM7$_{136-149}$ binding.** **a,b,** Electron density maps of the PDLIM7$_{136-149}$-bound OGA$_{cryst}$ structure for chain A (**a**, top; residues 655–694), chain D (**a**, bottom; residues 655–694), chain B (**b**, top; residues 655–666 and 680–700), and chain C (**b**, bottom; residues 655–665 and 680–700). The corresponding sites in chains B and C are occluded by crystallographic symmetry mates. Consequently, residues 667–679 in chain B and 666–679 in chain C are disordered and not modeled. **c,d,** Electron density maps of the peptide-unbound OGA$_{cryst}$ structure for chain B (**c**; residues 655–694) and chain A (**d**; residues 655–667 and 682–700). Residues 668–681 in chain A are disordered and not modeled. **e,f,** Electron density maps of the previously reported apo OGA$_{cryst}$ structure (PDB: 5TKE) for chain B (**e**; residues 655–694) and chain A (**f**; residues 655–663 and 681–700). Residues 664–680 in chain A are disordered and not modeled. In all panels, red dashed lines indicate the Cα–Cα distance (red labeling) between residues F671 and W660, where both residues are resolved. From left to right, each set of panels shows the 2mFo–DFc electron density map (blue mesh) contoured at 1.0σ, the simulated-annealing omit mFo–DFc map (green mesh) contoured at 3.0σ, and the same omit map contoured at 2.0σ. The displayed residues were omitted from the structural models before simulated annealing to generate the omit maps.

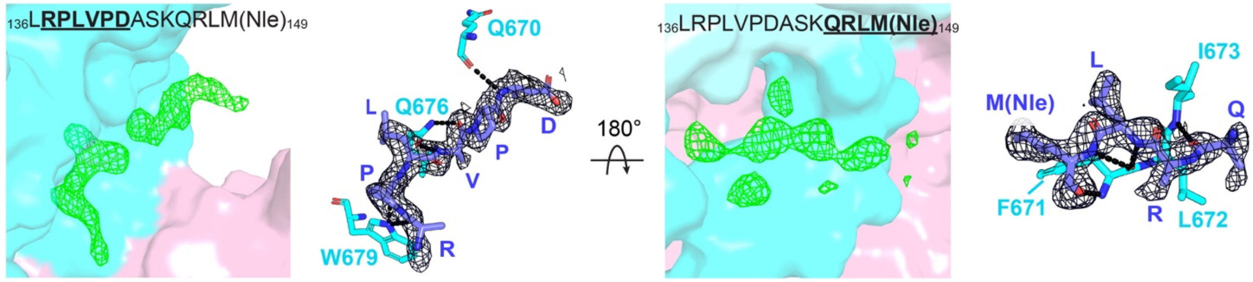


**Supplementary Figure 5. Electron density of $PDLIM7_{136-149}$ (chain E) in the $PDLIM7_{136-149}$-bound $OGA_{cryst}$ structure.** Backbone interactions between the N-terminal (two left panels) and C-terminal (two right panels) regions of $PDLIM7_{136-149}$ and OGA residues. OGA domains are color-coded as in **Fig. 1a**, and $PDLIM7_{136-149}$ is shown as slate sticks. Hydrogen bonds are depicted as black dashed lines. The 2mFo–DFc map (black mesh) is contoured at $1.0\sigma$, and the simulated-annealing omit mFo–DFc map (green mesh) is contoured at $3.0\sigma$. The displayed residues were omitted from the model before simulated annealing to generate the omit map.

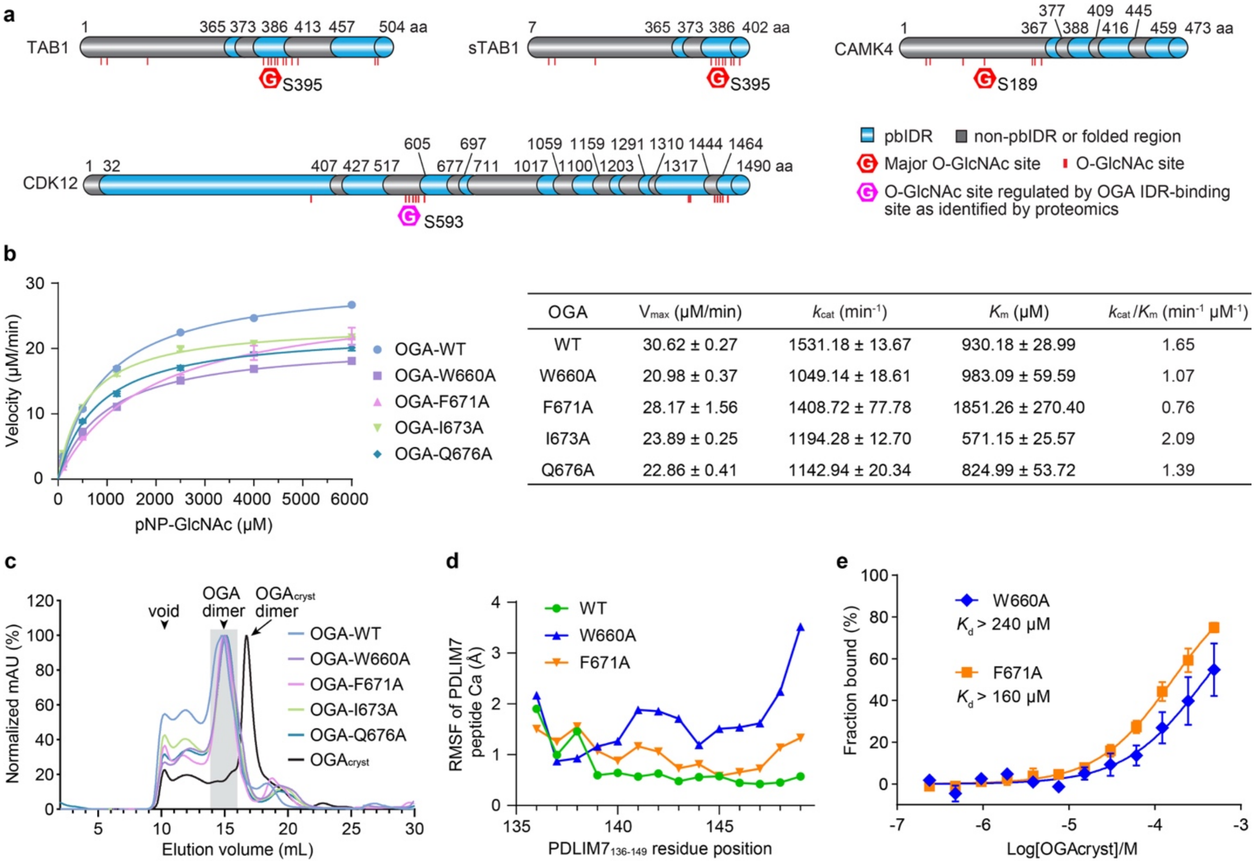


| OGA | $V_{max}$ (μM/min) | $k_{cat}$ ($min^{-1}$) | $K_m$ (μM) | $k_{cat}/K_m$ ($min^{-1}$ $μM^{-1}$) |
| --- | --- | --- | --- | --- |
| WT | 30.62 ± 0.27 | 1531.18 ± 13.67 | 930.18 ± 28.99 | 1.65 |
| W660A | 20.98 ± 0.37 | 1049.14 ± 18.61 | 983.09 ± 59.59 | 1.07 |
| F671A | 28.17 ± 1.56 | 1408.72 ± 77.78 | 1851.26 ± 270.40 | 0.76 |
| I673A | 23.89 ± 0.25 | 1194.28 ± 12.70 | 571.15 ± 25.57 | 2.09 |
| Q676A | 22.86 ± 0.41 | 1142.94 ± 20.34 | 824.99 ± 53.72 | 1.39 |

**Supplementary Figure 6. Mutations at the OGA IDR-binding site impair peptide binding while largely preserving OGA structure and intrinsic catalytic activity.** **a,** Schematic representation of the distribution of protein-binding intrinsically disordered regions (pbIDRs) in the OGA-interacting proteins TAB1/sTAB1, CAMK4, and CDK12. pbIDRs were predicted using AIUPred[3]. O-GlcNAcylation site information was obtained from the O-GlcNAc database[4]. **b,** Left, steady-state kinetic analysis of recombinantly purified wild-type (WT) OGA and IDR-binding site mutants using the small-molecule pseudosubstrate pNP-GlcNAc. Right, summary of the kinetic parameters determined from the assays. **c,** Size-exclusion chromatography (SEC) profiles of recombinant full-length His-tagged OGA WT and IDR-binding site mutants (dimer molecular weight about 206 kDa), alongside $OGA_{cryst}$ (dimer molecular weight, 116 kDa). **d,** Root mean square fluctuation (RMSF) analysis of the Cα atoms of $PDLIM7_{136–149}$ bound to WT $OGA_{cryst}$ or the IDR-binding site mutants W660A and F671A, illustrating differences in peptide backbone mobility. **e,** Binding affinities of $PDLIM7_{136–149}$ for $OGA_{cryst}$ mutants, measured by microscale thermophoresis (MST) in three independent experiments. The equilibrium dissociation constant ($K_d$) was estimated because the binding curves did not reach saturation.

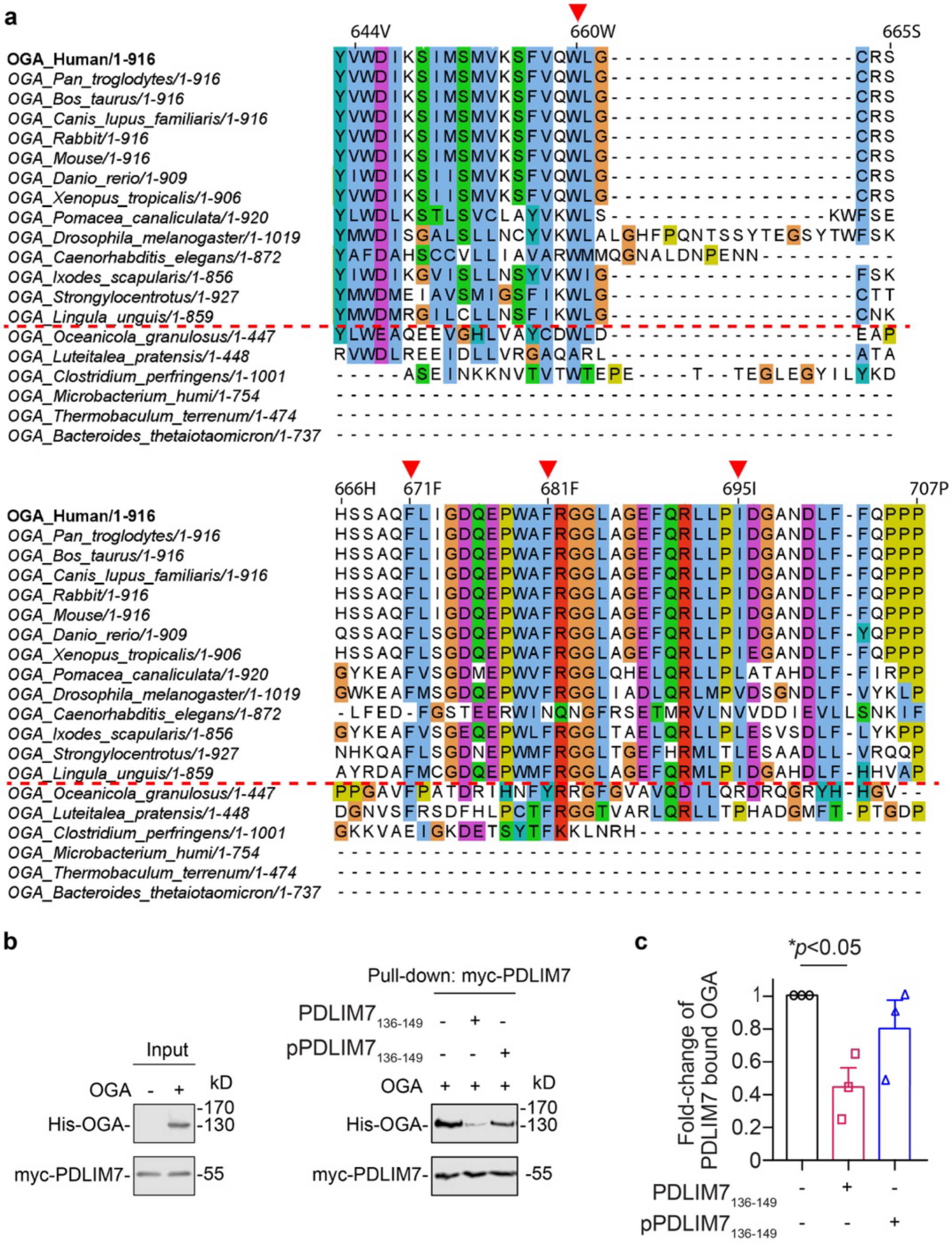


**Supplementary Figure 7. Evolutionarily conserved residues at the OGA IDR-binding site modulate protein substrate engagement through a post-translational modification (PTM)-sensitive mechanism.** **a,** Multiple sequence alignment (MSA) of OGA stalk domain homologs from eukaryotic and prokaryotic species. The alignment was generated using Clustal Omega[5] and visualized with Jalview[6]. Red arrows indicate conserved OGA residues that interact with $PDLIM7_{136-149}$ in the crystal structure of the $OGA_{cryst}$-$PDLIM7_{136-149}$ complex. **b,** Western blot analysis of His-tagged OGA recovered from *in vitro* myc-tagged PDLIM7 pull-down assays performed in the presence of competing peptides. $pPDLIM7_{136-149}$: S144-phosphorylated $PDLIM7_{136-149}$ peptide. **c,** Quantification of the western blot results from panel **b**. Data are presented as mean ± s.e.m. (n = 3 independent experiments, $p < 0.05$ (*)). *P*-values were determined by one-way ANOVA followed by Tukey’s test.

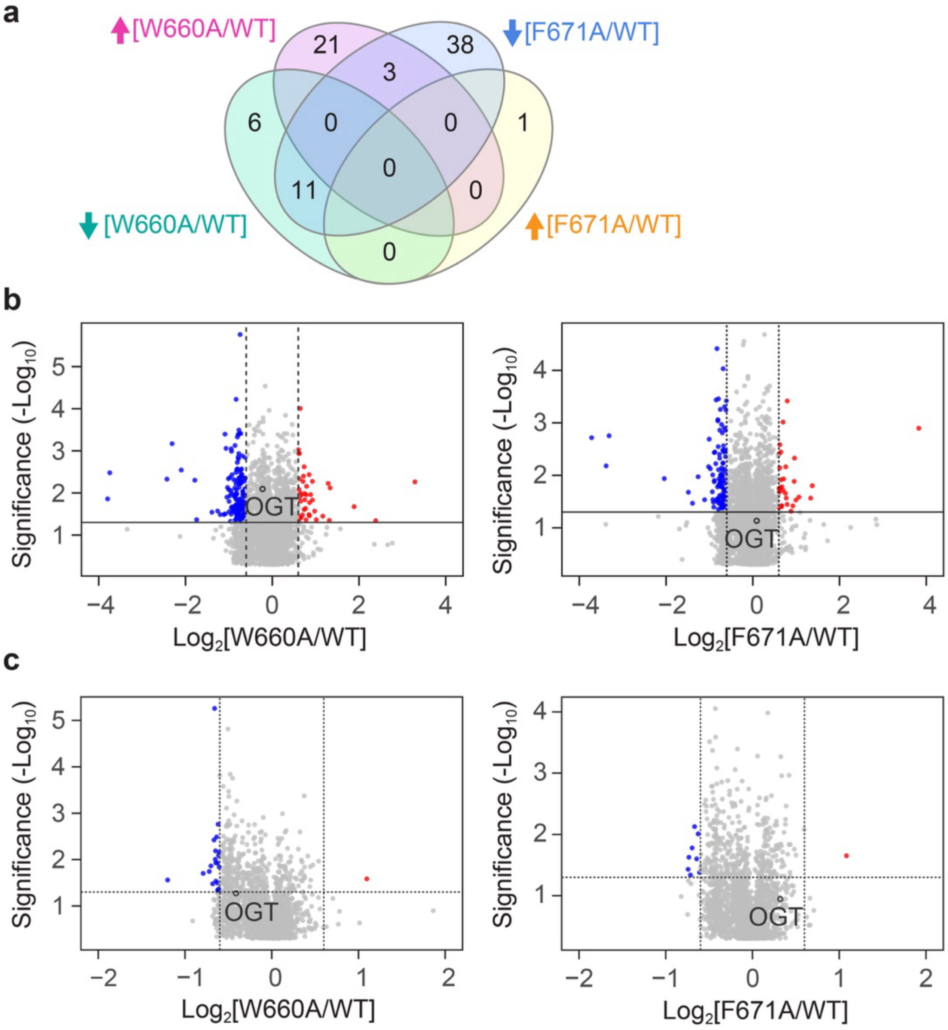


**Supplementary Figure 8. Proteomic analyses of the OGA IDR-binding site.** **a**, Numbers of IDR-binding site-regulated O-GlcNAc sites (high and medium confidence based on PTM localization probability) identified from the O-GlcNAcome and whole-cell proteome, as described in **Fig. 5b**. **b**,**c**, Volcano plots of the whole-cell proteome (**b**) and nuclear proteome (**c**) comparing OGA W660A and F671A mutants with WT OGA. Downregulated and upregulated proteins are shown in blue and red, respectively.

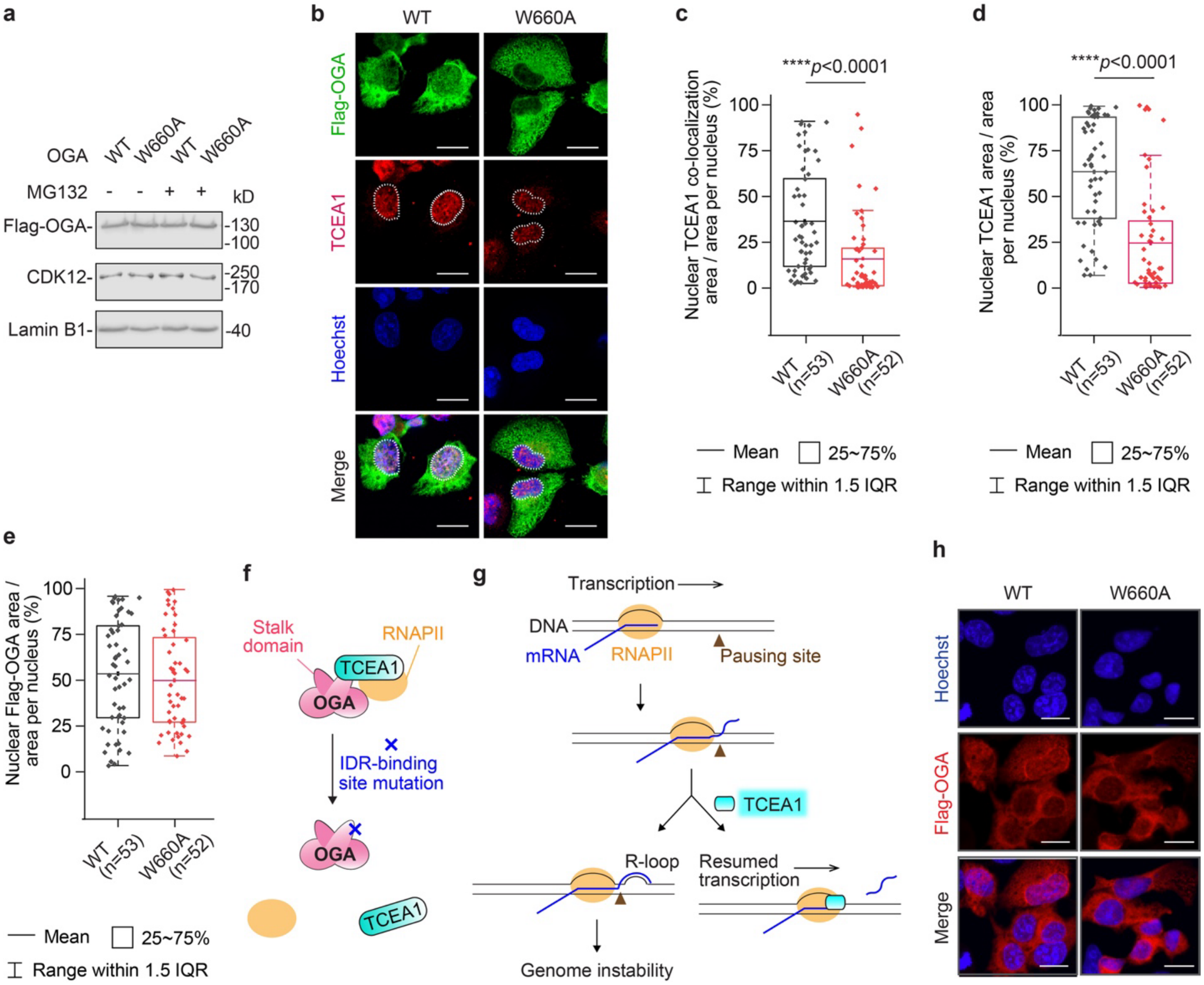


**Supplementary Figure 9. The OGA IDR-binding site directs TCEA1 localization and regulates RNAPII-associated R-loop accumulation.** **a**, Western blot analysis evaluating potential CDK12 protein degradation in T-REx 293 OGA WT/W660A cells, with or without 3 h treatment with the proteasome inhibitor MG132 (35 µM). Flag-OGA WT or W660A expression was induced with doxycycline (dox) for 36 h prior to MG132 treatment. **b**, Representative immunofluorescence images of H1299 OGA WT/W660A cells following 55 h of dox-induced expression of Flag-OGA WT or W660A. Cells were stained for Flag-OGA (green), TCEA1 (red), and nuclei (blue). Dashed lines indicate nuclear regions used for quantification. Scale bars, 15 µm. **c**, Scatter plot showing nuclear TCEA1 co-localization with Flag-OGA WT or W660A, quantified from panel **b**. **d,e**, Scatter plots showing nuclear distribution of TCEA1 (**d**) and Flag-OGA WT or W660A (**e**), quantified from panel **b**. **f**, Proposed model illustrating how the OGA IDR-binding site functions as a cargo carrier to direct TCEA1 to RNA polymerase II (RNAPII), and how this process is disrupted by mutation of the IDR-binding site. **g**, Schematic depicting how TCEA1 regulates R-loop accumulation by modulating RNA cleavage activity of RNAPII during transcription. **h**, Representative immunofluorescence images of H1299 OGA WT/W660A cells following 72 h of dox-induced expression of Flag-OGA WT or W660A, stained for Flag-OGA (red) and nuclei (blue). Scale bars, 15 µm. $p < 0.0001$ (****). *P*-values were calculated using one-way ANOVA followed by Tukey’s test.

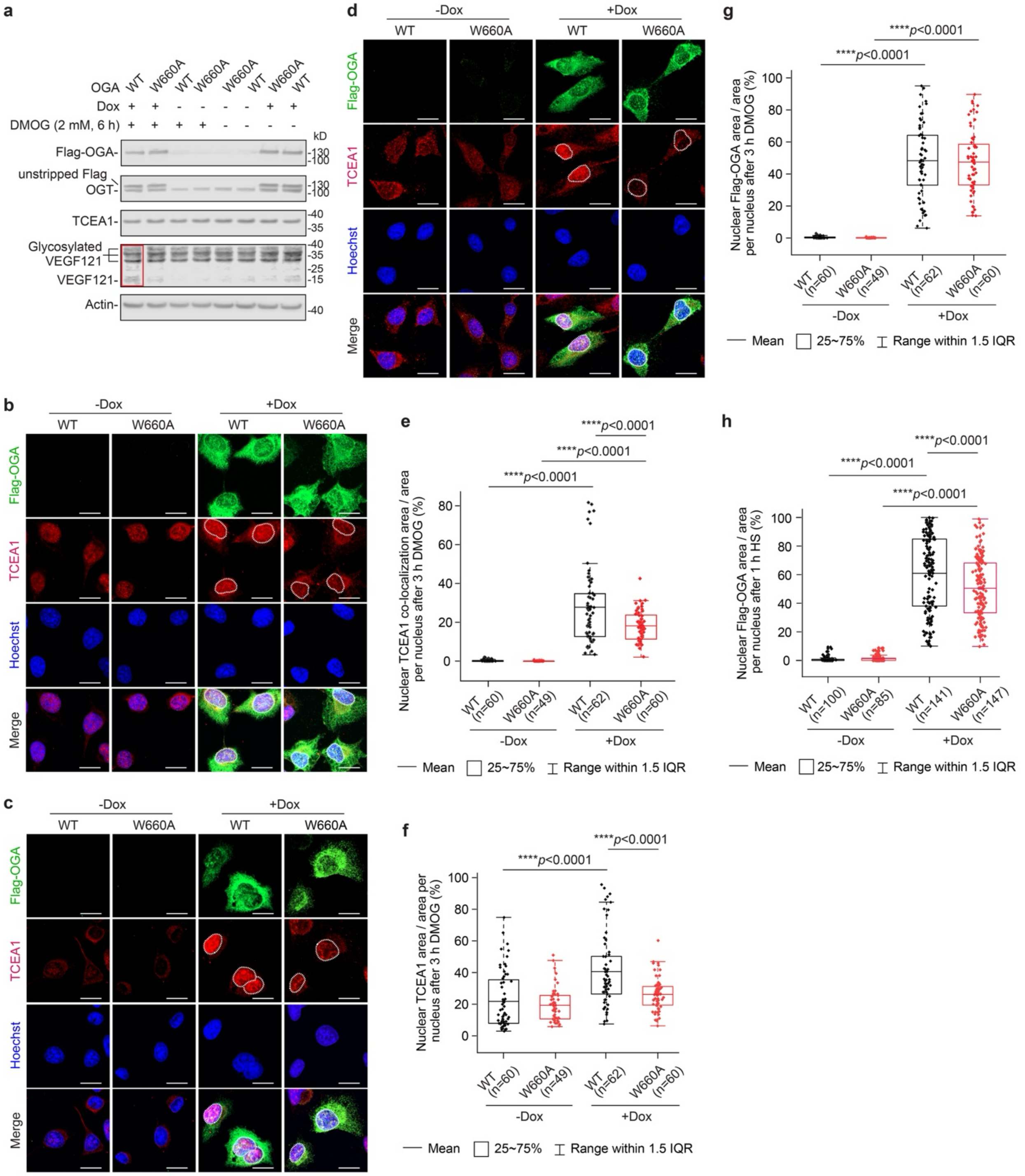



**Supplementary Figure 10. The OGA IDR-binding site modulates nuclear TCEA1 co-localization under stress conditions.** **a**, Western blot analysis of VEGF in T-REx OGA WT/W660A cells treated with or without dimethyloxalylglycine (DMOG). Expression of Flag-OGA WT or W660A was induced with dox for 46 h prior to DMOG treatment. The red box highlights representative VEGF protein bands (VEGF121 isoform) used for relative quantification. Similar results were obtained from two independent experiments. **b**,**c**, Additional sets of representative immunofluorescence images of heat shock (HS)-treated H1299 OGA WT/W660A cells stained for

Flag-OGA (green), TCEA1 (red), and nuclei (blue). Cells were induced with dox for 50 h prior to 1 h heat shock (+dox). Dashed lines indicate nuclear regions used for quantification. Scale bars, 15 µm. **d**, Representative immunofluorescence images of DMOG-treated H1299 OGA WT/W660A cells stained for Flag-OGA (green), TCEA1 (red), and nuclei (blue). Expression of Flag-OGA WT or W660A was induced with dox for 50 h followed by 3 h DMOG treatment at 2 mM (+dox). Dashed lines indicate nuclear regions used for quantification. Scale bars, 15 µm. **e**-**g**, Scatter plots showing nuclear TCEA1 co-localization with Flag-OGA WT or W660A (**e**), nuclear TCEA1 distribution (**f**), and nuclear Flag-OGA distribution (**g**), quantified from panel **d**. **h**, Scatter plot of nuclear Flag-OGA distribution quantified from **Fig. 8d**. Data were obtained from three independent experiments unless otherwise indicated. $p < 0.0001$ (****). *P*-values were calculated using one-way ANOVA followed by Tukey’s test.

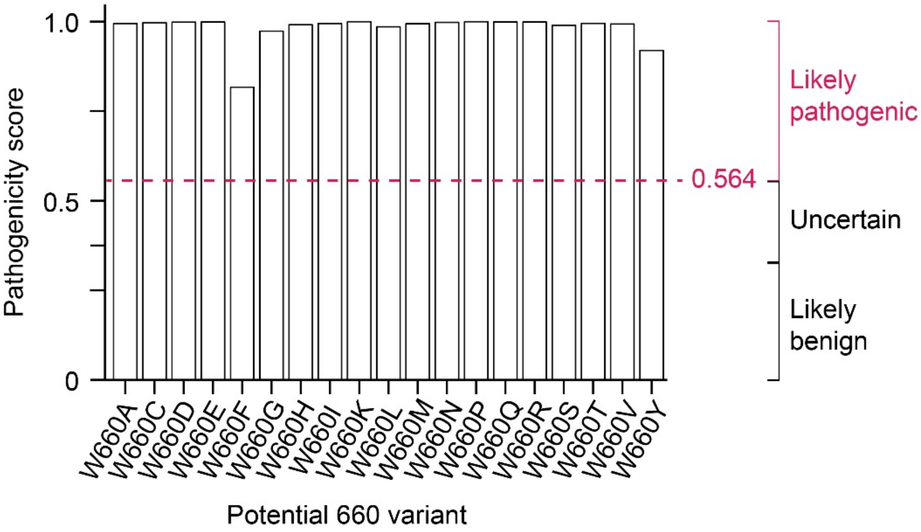


**Supplementary Figure 11. Predicted pathogenicity of missense mutations at the key OGA IDR-binding site residue W660 based on AlphaMissense[7].** Variants were classified into three categories according to pathogenicity scores: likely pathogenic (> 0.564), uncertain (0.34-0.564), and likely benign (< 0.34).

**a**

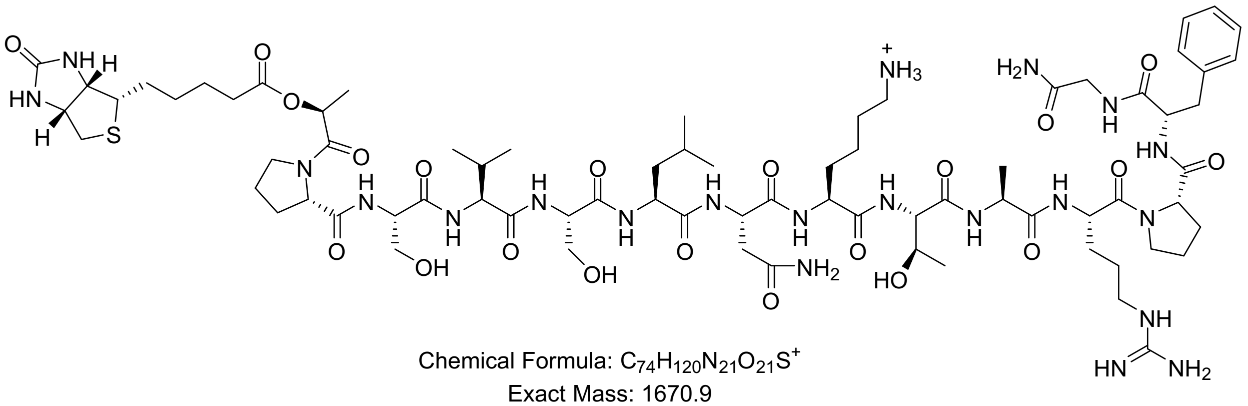


Chemical Formula: $C_{74}H_{120}N_{21}O_{21}S^{+}$
Exact Mass: 1670.9
Molecular Weight: 1672.0

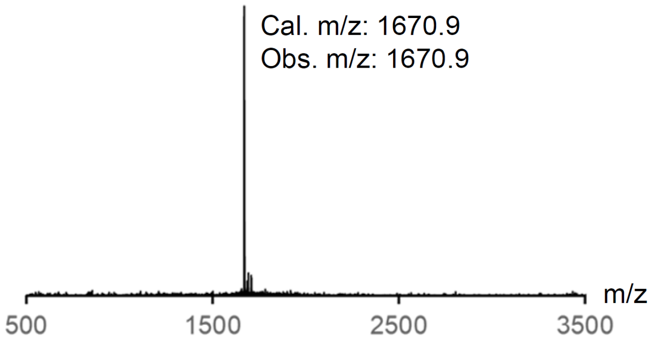


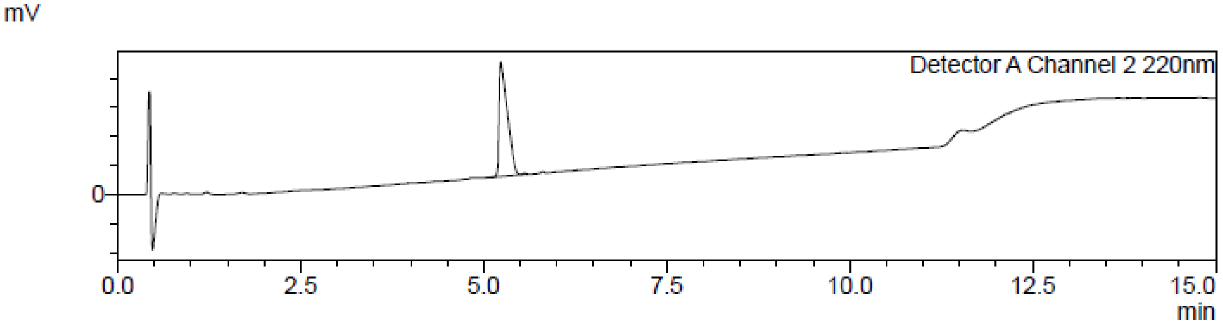

**b**

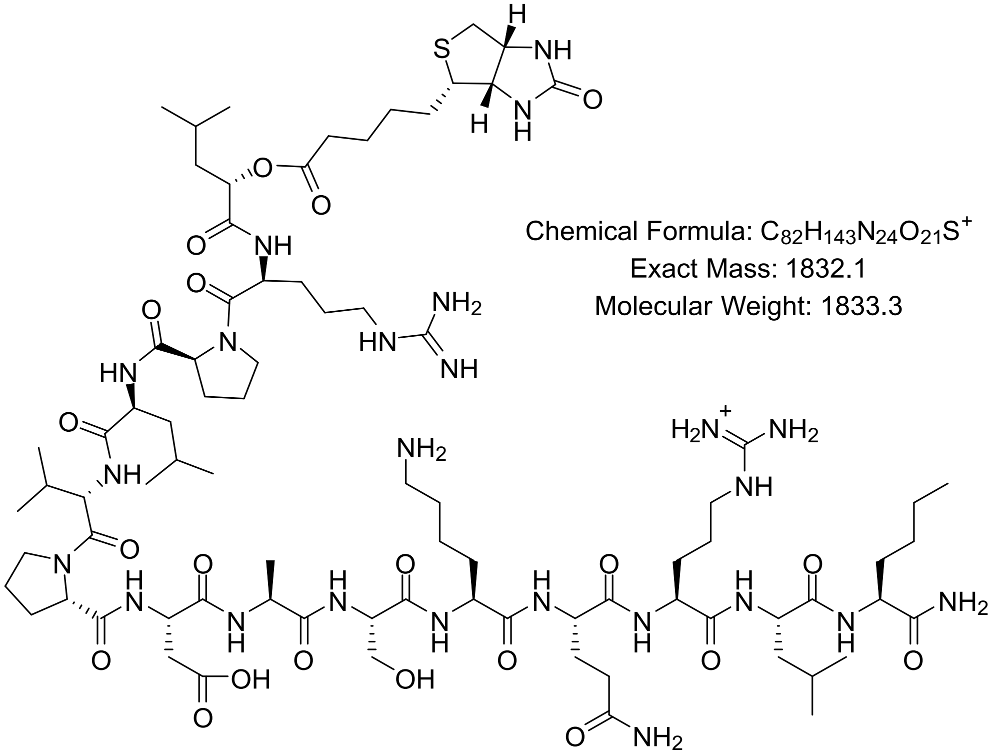


Chemical Formula: $C_{82}H_{143}N_{24}O_{21}S^+$
Exact Mass: 1832.1
Molecular Weight: 1833.3

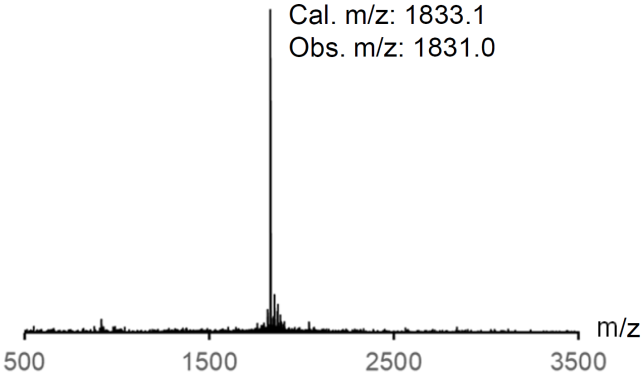


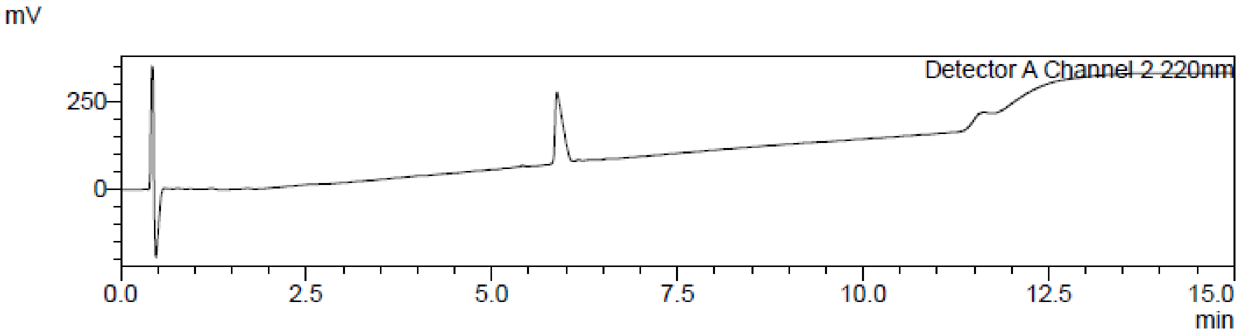

**c**

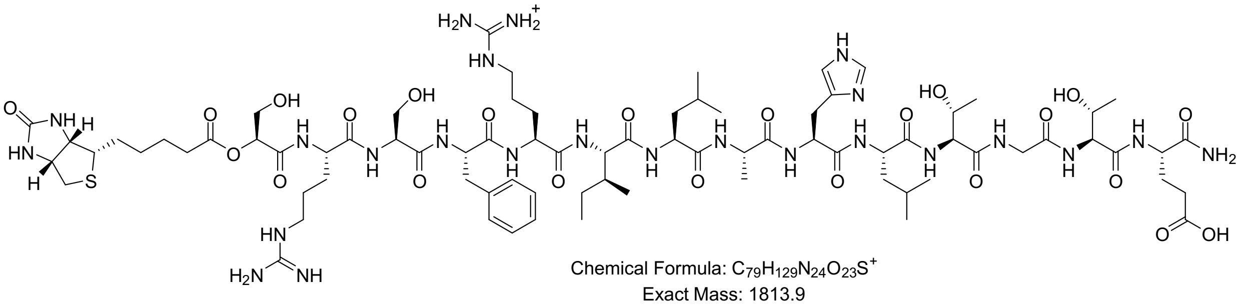


Chemical Formula: $C_{79}H_{129}N_{24}O_{23}S^+$
Exact Mass: 1813.9
Molecular Weight: 1815.1

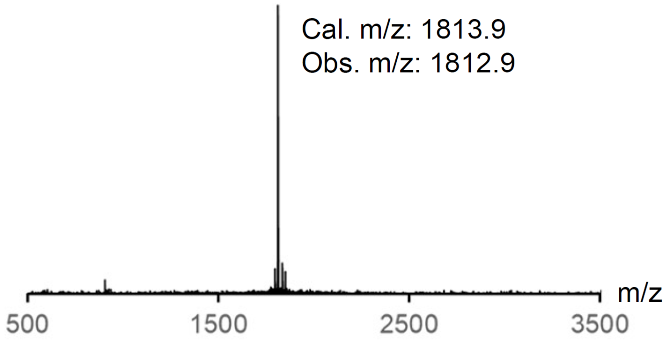


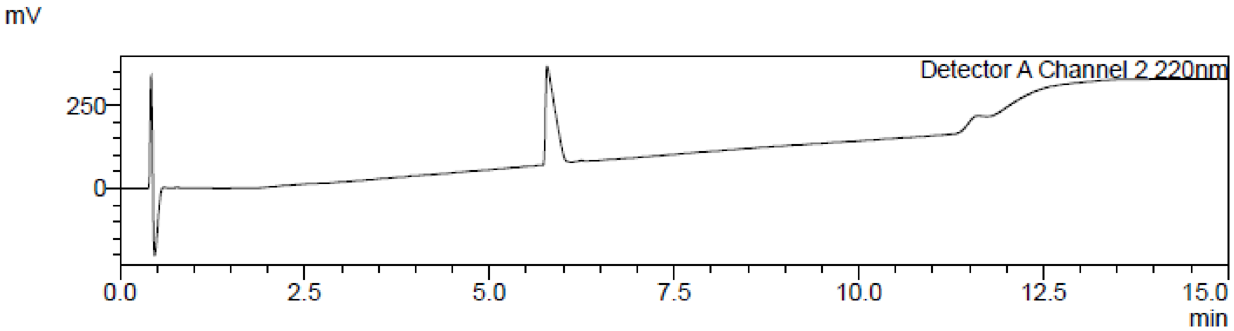

**d**

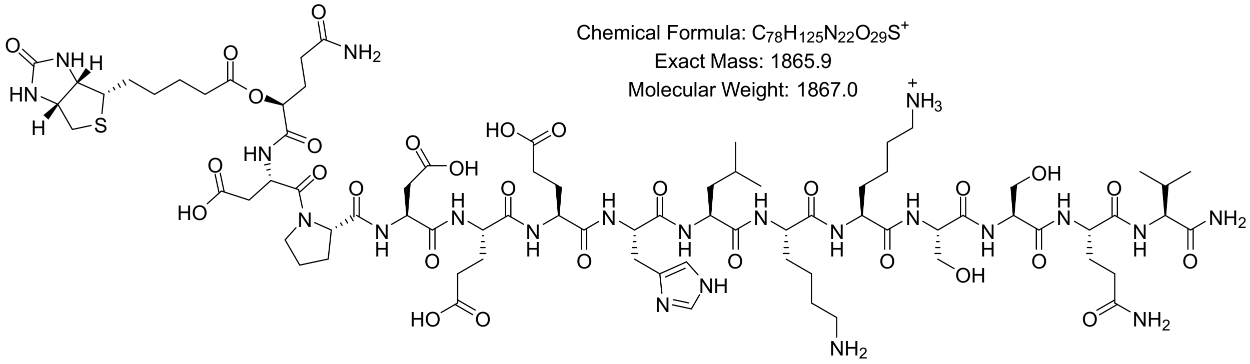

Chemical Formula: $C_{78}H_{125}N_{22}O_{29}S^{+}$
Exact Mass: 1865.9
Molecular Weight: 1867.0


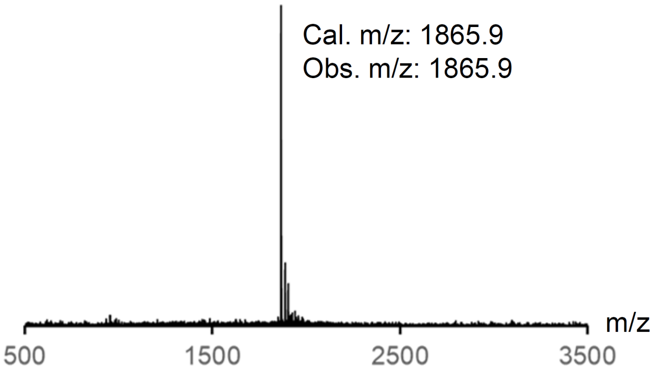

Cal. m/z: 1865.9
Obs. m/z: 1865.9
m/z
500
1500
2500
3500


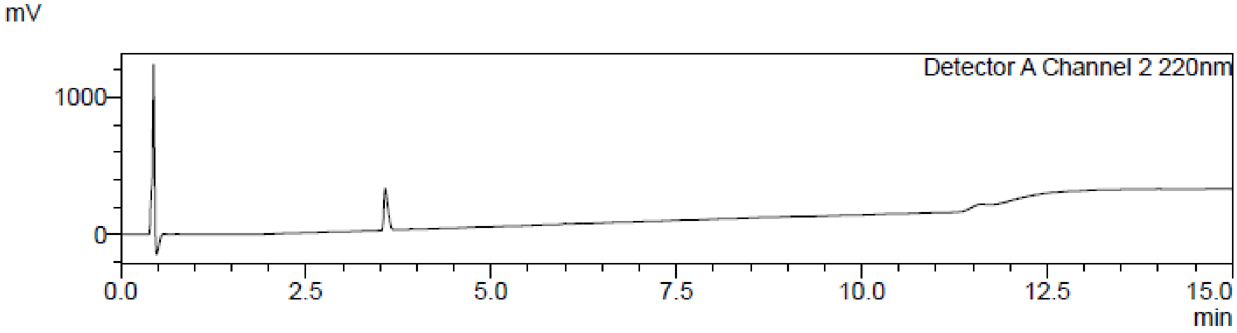

mV
Detector A Channel 2 220nm
1000
0
0.0
2.5
5.0
7.5
10.0
12.5
15.0
min

**e**

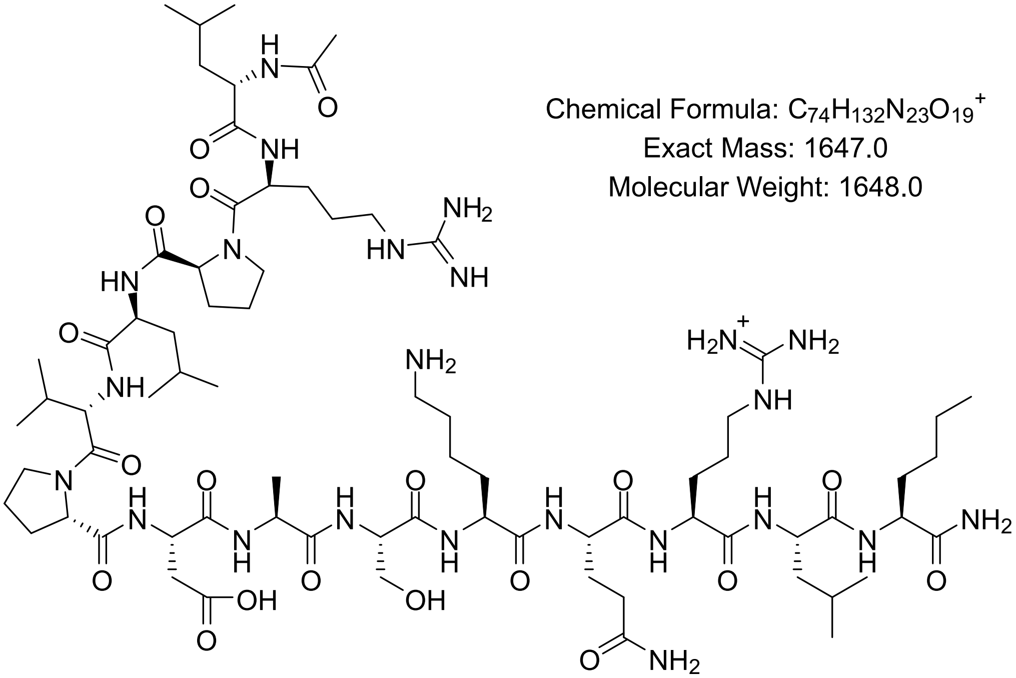


Chemical Formula: $C_{74}H_{132}N_{23}O_{19}^{+}$
Exact Mass: 1647.0
Molecular Weight: 1648.0

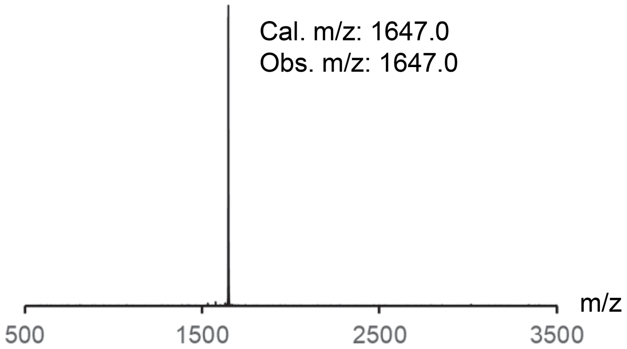


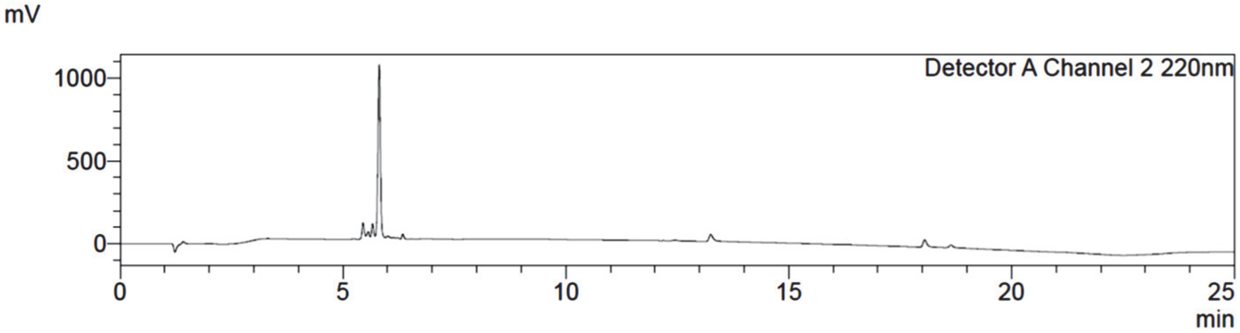

**f**

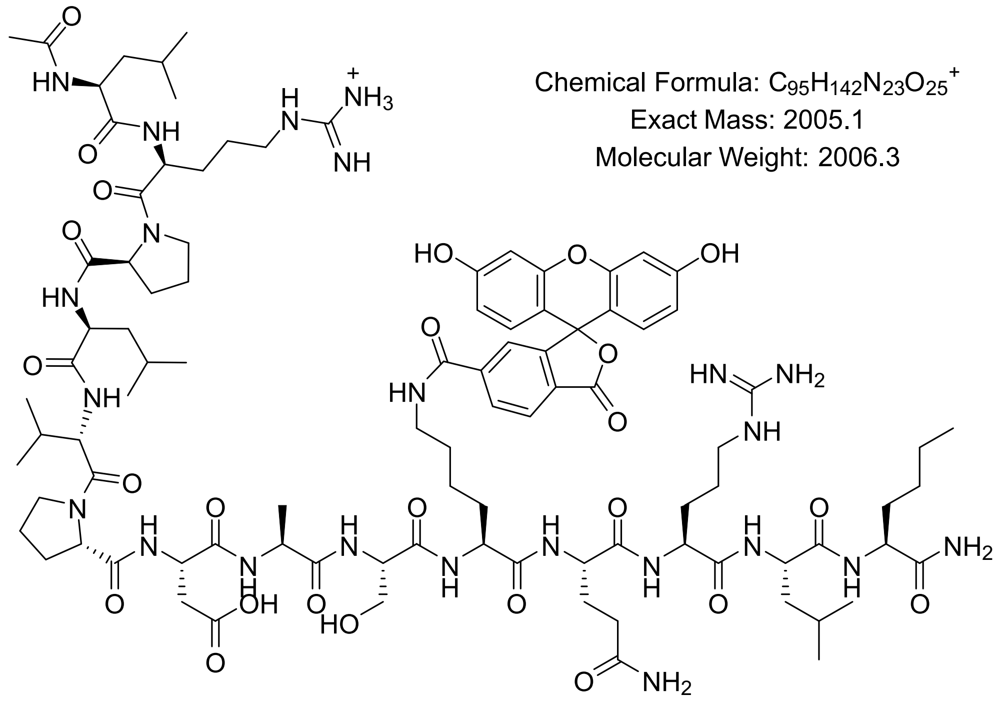


Chemical Formula: $C_{95}H_{142}N_{23}O_{25}^{+}$
Exact Mass: 2005.1
Molecular Weight: 2006.3

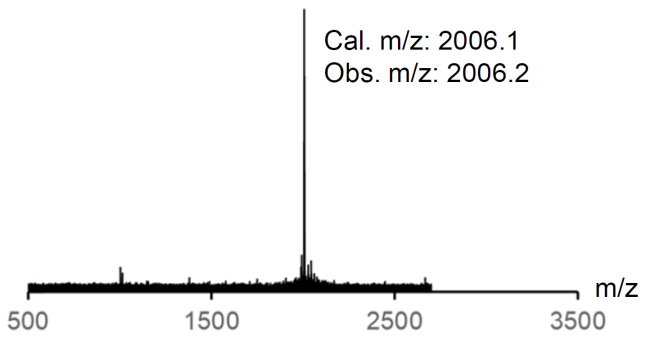


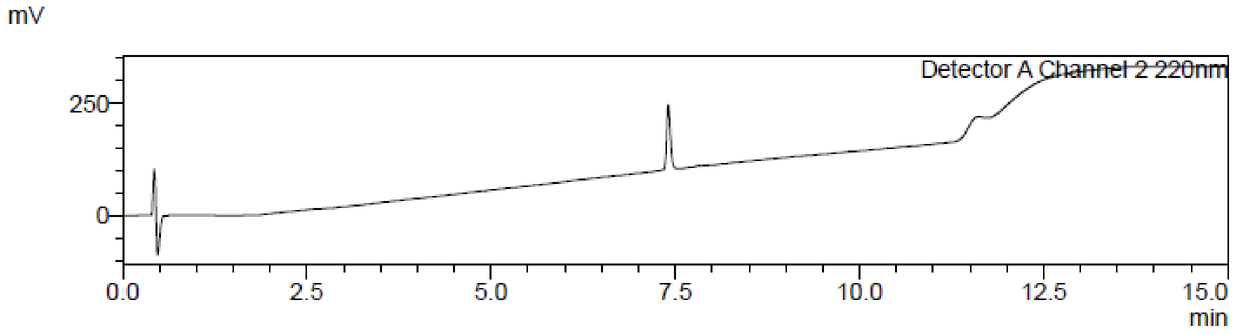


**Supplementary Figure 12. Characterization of in-house-synthesized PDLIM7 pbIDR-derived peptides.** **a-d**, Chemical structures (top), MS spectra (middle), and HPLC profiles (bottom) of biotinylated $PDLIM7_{107-120}$ (**a**), $PDLIM7_{136-149}$ (**b**), $PDLIM7_{164-177}$ (**c**), and $PDLIM7_{180-193}$ (**d**) used in thermal shift assays. **e**,**f**, Chemical structures (top), MS spectra (middle), and HPLC profiles (bottom) of *N*-acetylated $PDLIM7_{136-149}$ (**e**) and 6-FAM-conjugated $PDLIM7_{136-149}$ (**f**) used for crystallization and microscale thermophoresis (MST) assays, respectively.

### Supplementary Tables

**Supplementary Table 1.** Crystallography data collection and refinement statistics (molecular replacement)[a].

| | $OGA_{cryst}$-$PDLIM7_{136-149}$<br>(PDB 36HQ) | Peptide-unbound $OGA_{cryst}$<br>(PDB 40BS) |
| --- | --- | --- |
| **Data collection** | | |
| Wavelength (Å) | 1.12721 | 1.12721 |
| Space group | P 1 21 1 | P 1 21 1 |
| Cell dimensions | | |
| $a$, $b$, $c$ (Å) | 88.80 95.54 147.15 | 61.49 94.98 88.91 |
| α, β, γ (°) | 90 96.18 90 | 90 97.10 90 |
| Resolution (Å) | 146.30-2.36 (2.40-2.36)[b] | 88.22 - 2.42 (2.46-2.42)[b] |
| $R_{sym}$ or $R_{merge}$ | 0.255 (1.235) | 0.088 (0.684) |
| $I / \sigma I$ | 9.0 (2.2) | 10.9 (2.0) |
| Completeness (%) | 98.5 (99.5) | 97.0 (81.1) |
| Redundancy | 5.6 (5.7) | 4.1 (3.7) |
| $CC_{1/2}$ | 0.985 (0.679) | 0.997 (0.589) |
| **Refinement** | | |
| Resolution (Å) | 44.77 - 2.36 | 53.37 - 2.42 |
| No. reflections | 99156 (3568) | 37608 (1095) |
| $R_{work}$ / $R_{free}$ | 0.2200/0.2579 | 0.2081/0.2555 |
| No. atoms | 14922 | 7268 |
| Protein | 14170 | 7102 |
| Ligand | 132 | |
| Water | 620 | 166 |
| *B*-factors | 22.69 | 51.17 |
| Protein | 22.5 | 51.19 |
| Ligand | 39.9 | |
| Water | 23.00 | 50.62 |
| R.m.s. deviations | | |
| Bond lengths (Å) | 0.002 | 0.002 |
| Bond angles (°) | 0.49 | 0.46 |

[a] The structure was solved from one crystal.
[b] Statistics of the highest resolution shell are given in parentheses.

**Supplementary Table 2.** Real-space fit (RSRZ and RSCC) of PDLIM7 peptide residues in $PDLIM7_{136-149}$-bound $OGA_{cryst}$ structure (PDB 36HQ) chains E-F.

| Chain | Residue | RSRZ | RSCC | Terminal or break-flanking residue |
| --- | --- | --- | --- | --- |
| E | R137 | 2.94 | 0.76 | y |
| E | P138 | 1.14 | 0.89 | |
| E | L139 | 1.95 | 0.86 | |
| E | V140 | 1.64 | 0.83 | |
| E | P141 | 1.82 | 0.82 | |
| E | D142 | 3.38 | 0.67 | y |
| E | Q146 | 2.84 | 0.59 | y |
| E | R147 | 1.40 | 0.76 | |
| E | L148 | 1.47 | 0.85 | |
| E | Nle149 | NA | 0.82 | y |
| F | R137 | 1.79 | 0.68 | y |
| F | P138 | 0.90 | 0.92 | |
| F | L139 | 1.34 | 0.87 | |
| F | V140 | 2.42 | 0.80 | |
| F | P141 | 1.40 | 0.85 | |
| F | D142 | 4.06 | 0.70 | y |
| F | Q146 | 3.09 | 0.66 | y |
| F | R147 | 0.44 | 0.80 | |
| F | L148 | 1.07 | 0.88 | |
| F | Nle149 | NA | 0.81 | y |

**Supplementary Table 3.** Real-space fit (RSRZ and RSCC) of OGA flexible loop region in $PDLIM7_{136\text{-}149}$-bound OGA structure (PDB 36HQ) chains A–D.

| Chain A | | | Chain B | | | Chain C | | | Chain D | | |
|---|---|---|---|---|---|---|---|---|---|---|---|
| residue | RSRZ | RSCC | residue | RSRZ | RSCC | residue | RSRZ | RSCC | residue | RSRZ | RSCC |
| K655 | 0.37 | 0.88 | K655 | -0.18 | 0.93 | K655 | -0.25 | 0.94 | K655 | 0.14 | 0.90 |
| S656 | 1.18 | 0.86 | S656 | 0.81 | 0.90 | S656 | 0.43 | 0.91 | S656 | 0.59 | 0.90 |
| F657 | 0.35 | 0.94 | F657 | 0.91 | 0.93 | F657 | 0.15 | 0.94 | F657 | -0.02 | 0.95 |
| V658 | 0.94 | 0.91 | V658 | 0.08 | 0.94 | V658 | 0.31 | 0.93 | V658 | 1.17 | 0.90 |
| Q659 | 0.84 | 0.86 | Q659 | -0.18 | 0.93 | Q659 | 0.13 | 0.92 | Q659 | 0.52 | 0.91 |
| W660 | 0.43 | 0.93 | W660 | 2.44 | 0.89 | W660 | 1.12 | 0.92 | W660 | 0.82 | 0.90 |
| L661 | 0.35 | 0.93 | L661 | 0.64 | 0.91 | L661 | 0.11 | 0.92 | L661 | 0.27 | 0.91 |
| G662 | 1.02 | 0.90 | G662 | 2.90 | 0.71 | G662 | 1.47 | 0.84 | G662 | 0.36 | 0.92 |
| C663 | 4.61 | 0.80 | C663 | 2.92 | 0.92 | C663 | 1.78 | 0.96 | C663 | 2.57 | 0.88 |
| R664 | 0.65 | 0.87 | R664 | 3.87 | 0.42 | R664 | 2.54 | 0.63 | R664 | 3.66 | 0.72 |
| S665 | 1.64 | 0.85 | S665 | 4.19 | 0.76 | S665 | 2.47 | 0.78 | S665 | 1.37 | 0.86 |
| H666 | 1.77 | 0.85 | H666 | 3.48 | 0.60 | A680 | 4.40 | 0.61 | H666 | 0.98 | 0.88 |
| S667 | 1.29 | 0.82 | A680 | 3.20 | 0.62 | F681 | 1.33 | 0.91 | S667 | 1.67 | 0.83 |
| S668 | 3.60 | 0.78 | F681 | 1.35 | 0.88 | R682 | 1.49 | 0.87 | S668 | 2.63 | 0.72 |
| A669 | 2.59 | 0.81 | R682 | 1.16 | 0.86 | G683 | 0.52 | 0.93 | A669 | 2.89 | 0.75 |
| Q670 | 2.87 | 0.82 | G683 | -0.18 | 0.96 | G684 | -0.02 | 0.94 | Q670 | 3.77 | 0.75 |
| F671 | 1.16 | 0.90 | G684 | -0.28 | 0.96 | L685 | -0.06 | 0.94 | F671 | 1.05 | 0.90 |
| L672 | 1.28 | 0.91 | L685 | 0.24 | 0.93 | A686 | 0.12 | 0.93 | L672 | 2.25 | 0.80 |
| I673 | 1.70 | 0.85 | A686 | -0.02 | 0.95 | G687 | -0.02 | 0.98 | I673 | 1.49 | 0.85 |
| G674 | 0.22 | 0.91 | G687 | -0.20 | 0.97 | E688 | -0.50 | 0.95 | G674 | 0.89 | 0.90 |
| D675 | 1.61 | 0.89 | E688 | 0.31 | 0.92 | F689 | 0.01 | 0.95 | D675 | 1.59 | 0.91 |
| Q676 | -0.55 | 0.95 | F689 | 0.15 | 0.94 | Q690 | -0.04 | 0.92 | Q676 | -0.13 | 0.95 |
| E677 | -0.45 | 0.96 | Q690 | 0.60 | 0.90 | R691 | -0.45 | 0.94 | E677 | -0.69 | 0.95 |
| P678 | -0.46 | 0.97 | R691 | -0.19 | 0.91 | L692 | 0.43 | 0.93 | P678 | -0.09 | 0.95 |
| W679 | -0.05 | 0.95 | L692 | -0.14 | 0.95 | L693 | 0.94 | 0.92 | W679 | -0.32 | 0.96 |
| A680 | 0.04 | 0.97 | L693 | 0.80 | 0.93 | P694 | 0.64 | 0.90 | A680 | -0.29 | 0.96 |
| F681 | 0.23 | 0.93 | P694 | 2.35 | 0.83 | I695 | 1.40 | 0.86 | F681 | 0.43 | 0.92 |
| R682 | -0.01 | 0.93 | I695 | 1.38 | 0.88 | D696 | 0.27 | 0.94 | R682 | 0.72 | 0.90 |
| G683 | 0.36 | 0.93 | D696 | 0.75 | 0.87 | G697 | -0.47 | 0.97 | G683 | -0.23 | 0.94 |
| G684 | -0.47 | 0.96 | G697 | 0.49 | 0.94 | A698 | 0.39 | 0.93 | G684 | -0.65 | 0.96 |
| L685 | 0.19 | 0.94 | A698 | -0.29 | 0.95 | N699 | 0.09 | 0.94 | L685 | -0.19 | 0.94 |
| A686 | 0.34 | 0.94 | N699 | 0.67 | 0.92 | D700 | -0.10 | 0.93 | A686 | -0.16 | 0.96 |
| G687 | -0.15 | 0.96 | D700 | -0.73 | 0.96 | | | | G687 | -0.15 | 0.96 |
| E688 | -0.26 | 0.93 | | | | | | | E688 | -0.33 | 0.94 |
| F689 | 0.04 | 0.95 | | | | | | | F689 | -0.41 | 0.96 |
| Q690 | 0.96 | 0.91 | | | | | | | Q690 | 0.35 | 0.92 |
| R691 | -0.54 | 0.94 | | | | | | | R691 | -0.17 | 0.92 |
| L692 | 0.45 | 0.94 | | | | | | | L692 | 0.13 | 0.94 |
| L693 | 1.61 | 0.85 | | | | | | | L693 | 1.20 | 0.87 |
| P694 | 3.00 | 0.77 | | | | | | | P694 | 3.95 | 0.65 |

**Supplementary Table 4.** Real-space fit (RSRZ and RSCC) of OGA flexible loop region in the peptide-unbound $OGA_{cryst}$ structure (PDB 40BS) chains A–B.

| Chain A | | |
| --- | --- | --- |
| Residue | RSRZ | RSCC |
| K655 | -0.64 | 0.95 |
| S656 | -0.22 | 0.91 |
| F657 | 0.67 | 0.94 |
| V658 | 0.42 | 0.93 |
| Q659 | 0.20 | 0.89 |
| W660 | 1.39 | 0.93 |
| L661 | 0.28 | 0.95 |
| G662 | 0.65 | 0.86 |
| C663 | 1.72 | 0.92 |
| R664 | 2.07 | 0.68 |
| S665 | 1.21 | 0.86 |
| H666 | 2.90 | 0.64 |
| S667 | 2.85 | 0.68 |
| R682 | 3.01 | 0.48 |
| G683 | 1.53 | 0.92 |
| G684 | 0.70 | 0.89 |
| L685 | 1.20 | 0.91 |
| A686 | 0.48 | 0.94 |
| G687 | 0.37 | 0.85 |
| E688 | 0.06 | 0.88 |
| F689 | 0.95 | 0.91 |
| Q690 | 1.20 | 0.82 |
| R691 | 0.18 | 0.89 |
| L692 | 0.40 | 0.93 |
| L693 | 1.74 | 0.89 |
| P694 | 2.50 | 0.84 |
| I695 | 1.63 | 0.92 |
| D696 | 2.47 | 0.81 |
| G697 | 0.27 | 0.87 |
| A698 | 1.35 | 0.85 |
| N699 | 1.63 | 0.85 |
| D700 | 0.46 | 0.90 |

| Chain B | | |
| --- | --- | --- |
| Residue | RSRZ | RSCC |
| K655 | 0.106 | 0.925 |
| S656 | 0.045 | 0.882 |
| F657 | -0.063 | 0.946 |
| V658 | -0.222 | 0.956 |
| Q659 | -0.049 | 0.936 |
| W660 | 0.147 | 0.949 |
| L661 | 0.251 | 0.93 |
| G662 | 1.332 | 0.907 |
| C663 | 3.18 | 0.837 |
| R664 | -0.071 | 0.915 |
| S665 | 0.151 | 0.924 |
| H666 | 0.964 | 0.814 |
| S667 | -0.008 | 0.962 |
| S668 | 0.997 | 0.834 |
| A669 | 0.938 | 0.887 |
| Q670 | 1.268 | 0.779 |
| F671 | 0.51 | 0.899 |
| L672 | 0.749 | 0.902 |
| I673 | 3.253 | 0.83 |
| G674 | 0.268 | 0.918 |
| D675 | 0.639 | 0.817 |
| Q676 | 0.341 | 0.882 |
| E677 | 0.418 | 0.911 |
| P678 | -0.015 | 0.941 |
| W679 | 0.232 | 0.935 |
| A680 | 0.424 | 0.937 |
| F681 | 0.771 | 0.904 |
| R682 | 0.136 | 0.888 |
| G683 | 0.522 | 0.944 |
| G684 | -0.516 | 0.961 |
| L685 | 0.351 | 0.931 |
| A686 | 0.193 | 0.966 |
| G687 | -0.314 | 0.962 |
| E688 | 1.038 | 0.898 |
| F689 | 0.198 | 0.918 |
| Q690 | 0.561 | 0.876 |
| R691 | 0.228 | 0.9 |
| L692 | 0.774 | 0.925 |
| L693 | 1.172 | 0.945 |
| P694 | 2.227 | 0.818 |

**Supplementary Table 5.** List of antibodies and reagents used in this study.

| Antibody | Manufacturer and Catalog Number |
| --- | --- |
| Rabbit anti-Myc | GenScript #A00172 |
| Rabbit anti-Myc | Life Technologies #PA1-981 |
| Mouse anti-O-GlcNAc (clone CTD110.6) | Active Motif #61453 |
| Mouse anti-Flag M2 | MilliporeSigma #F1804 |
| Anti-6*His HRP | Proteintech #HRP-66005 |
| Rabbit anti-Flag | GenScript #A0017040 |
| Rabbit anti-TCEA1 | Proteintech #17825-1-AP |
| Rabbit anti-HA | Proteintech #51064-2-A |
| Rabbit anti-V5 | MilliporeSigma #V8012 |
| Rabbit anti-OGT | Proteintech #11576-2-AP |
| Mouse anti-Actin | Proteintech #66009-1-Ig |
| Mouse anti-Lamin B1 (B-10) | Santa Cruz #sc-374015 |
| Mouse anti-GAPDH | Proteintech #60004-1-Ig |
| Goat anti-mouse IgG HRP | Life Technologies #A16066 |
| Goat anti-rabbit IgG HRP | Life Technologies #31460 |
| Goat anti-rabbit IgM HRP | Jackson ImmunoResearch #115-035-020 |
| Goat anti-rabbit IgG Alexa 594 | Jackson ImmunoResearch #111-585-003 |
| Goat anti-mouse IgG Alexa 647 | Jackson ImmunoResearch #102646-860 |
| Rabbit anti-nucleolin | Proteintech #10556-1-AP |
| Mouse anti-VEGF | R&D Systems #MAB293-SP |
| Rabbit anti-RNAPII | Life Techechnologies #MA542552 |
| Mouse anti-HSP90 | R&D Systems #MAB3286-SP |
| **Chemicals** | **Manufacturer and Catalog Number** |
| Thiamet-G | MedChemExpress #HY-12588 |
| MG132 | APExBIO #A2585 |
| Triethylammonium bicarbonate (TEAB) | MilliporeSigma #T7408 |
| Tris(3-hydroxypropyl)phosphine (THP) | Stem Chemicals #15-6375 |
| Dithiothreitol (DTT) | Dot Scientific #50213269 |
| Iodoacetamide | MilliporeSigma #I6125-5g |
| Sodium cyanoborohydride | MilliporeSigma #156159 |
| Sodium cyanoborodeuteride | MilliporeSigma #190020 |
| 16% formaldehyde (for crosslinking) | Electronic Microscopy Science #15710 |
| 37% formaldehyde | MilliporeSigma #252549 |
| 20% formaldehyde $CD_2O$ | MilliporeSigma #492620 |
| 20% formaldehyde $^{13}CD_2O$ | MilliporeSigma #596388 |
| Hexadimethrine bromide | MilliporeSigma #H9268 |

| | |
|---|---|
| TRIpure isolation reagent | MilliporeSigma #11667157001 |
| Cisplatin (CDDP) | Fisher #D3371D1100 |
| Poly-D-lysine | MilliporeSigma #P7886 |
| SYBR Green I | MCE #HY-K1004 |
| Dimethyloxalylglycine (DMOG) | VWR #76799-010 |
| Isopropyl β-D-1-thiogalactopyranoside (IPTG) | Neta Scientific #M02725-25g |
| Spermidine trihydrochloride | VWR #102563-738 |
| Ribolock inhibitor | Fisher #FEREO0381PM |
| **Reagents and Kits** | **Manufacturer and Catalog Number** |
| Ni-NTA agarose | Qiagen #30230 |
| Bradford coomassie plus assay kit | Life Technologies #23236 |
| BCA protein assay kit | Life Technologies #23225 |
| SYPRO Orange dye | Thermo Fisher #S6650 |
| RedAlert 10X | MilliporeSigma #71708 |
| ProteaseMAX | Promega #v2072 |
| Dulbecco’s Modified Eagle Medium (DMEM) | Corning #MT10017CV |
| RPMI 1640 | Corning #MT10040CV |
| Fetal bovine serum (FBS) | Cytiva #SH30071.03T |
| Protease inhibitor cocktail | MilliporeSigma #P8340 |
| Trypsin/Lys-C mix | Promega #V5072 |
| PTMScan® O-GlcNAc [GlcNAc-S/T] Motif Kit | Cell Signaling #95220S |
| Benzonase nuclease | MilliporeSigma #E8263-5KU |
| TransIT-X2 | Mirus #MIR6000 |
| DynaGreen™ protein A/G magnetic beads | Life Technologies #80104G |
| Protein A/G beads | MCE #HY-K0202 |
| Anti-Flag affinity gel | MilliporeSigma #A2220-1ML |
| Anti-HA agarose | Life Technologies #26181 |
| Anti-myc agarose | Life Technologies #PI20168 |
| CCK-8 | APExBIO #K1018 |
| CometAssay® Kit | R&D Systems #4250-050-K |
| Gateway LR clonase II enzyme mix | Life Technologies #11791020 |
| Maxima H minus first strand cDNA synthesis kit with DNase | Life Technologies #M1681 |
| Powertrack SYBR Green master mix | Life Technologies #A46012 |
| RNase A | Life Technologies #EN0531 |
| RNase H | New England Biolabs #M0297S |
| Hoechst 33342 | Adipogen #CDX-B0030 |

**Supplementary Table 6.** List of primers used in this study.

| Primer name | Primer sequence (5' to 3') |
| --- | --- |
| **Primers for mutagenesis** | |
| OGA_W660A_F[a] | CTATGGTGAAGTCTTTTGTACAGGCGTTAGGGTGTCGT |
| OGA_W660A_R[b] | AAGAATGACTACGACACCCTAACGCCTGTACAAAAG |
| OGA_F671A_F | CGTAGTCATTCTTCAGCACAAGCCTTAATTGGAG |
| OGA_F671A_R | GGTTCTTGGTCTCCAATTAAGGCTTGTGCTGAAG |
| OGA_I673A_F | ATTCTTCAGCACAATTCTTAGCTGGAGACCAAG |
| OGA_I673A_R | CCCAGGGTTCTTGGTCTCCAGCTAAGAATTGT |
| OGA_Q676A_F | CACAATTCTTAATTGGAGACGCAGAACCCTGG |
| OGA_Q676A_R | CTCTAAAGGCCCAGGGTTCTGCGTCTCCAATT |
| UCHL5_F_732_gaa | GAGTTACAAAGACAACTTGCAGAGGAAGAACCCATGGATACAGATCAAGGT |
| UCHL5_R_732_gaa | ACCTTGATCTGTATCCATGGGTTCTTCCTCTGCAAGTTGTCTTTGTAACTC |
| **Primers for recombinant protein purification** | |
| sTAB1-F | TTGGTGTGCCTCATCAACTGGAAGTTCTGTTCCAGGG |
| sTAB1-R | CCCTGGAACAGAACTTCCAGTTGATGAGGCACACCAA |
| CaMK4_F | AATTGGTACCAGATGCTCAAAGTCACGGTG |
| CaMK4_R | AATTCTCGAGGCTGTTTAGTACTCTGGCAGG |
| OGT_F | GGAATTCCATATGGCTAGCATGACTGGTGGACAGCA |
| OGT_R | CCGCTCGAGTTATTCAACCGGTTTAATCATGTGGTC |
| **Primers for protein expression in mammalian cells** | |
| mycOGA_KpnI_F | GGGGTACCATGGAGCAGAAACTCATCTCAGAAGAGGATCTGGGCAGCGGAGTGCAGAA |
| mycOGA_XhoI_R | GGCACTCGAGTCACAGGCTCCGACCAAGTATAACCACATCCTTTGGAAATCCTTCC |
| **Primers for qPCR analysis** | |
| GAPDH_F | TTGGTATCGTGGAAGGACTC |
| GAPDH_R | ACAGTCTTCTGGGTGGCAGT |
| Hsp105-F | GAGTTACGATTTGGTTCCATTG |
| Hsp105-R | CTGTTACTGGTTTCTTGAGG |
| Hsp70-F | ACA AGTGTCAAGAGGTCATC |
| Hsp70-R | TCA AACTCGTCCTTCTCG G |
| HSP90a-F | ACCCAGACCCAAGACCAACCG |
| HSP90a-R | ATTTGA AATGAGCTCTCTCAG |

[a] F, forward primer.
[b] R, reverse primer.
